# Zero-shot methionine removal enables protein expression in compact, tunable polycistronic circuits

**DOI:** 10.64898/2026.12.01.767726

**Authors:** Ishaan Dev, Nguyen-Anh Phung, Noor Ibrahim, Mengtong Duan, Arul Goel, Jamie H. Kwon, Gayvalin T. Sujaritchai, Pradeep Ramesh, Mikhail G. Shapiro

**Author notes:** Correspondence: M.G.S.

## Abstract

Leaky ribosomal scanning (LRS) offers a tunable and compact framework for expressing multi-gene constructs in mammalian cells. Yet the modularity of genetic parts in LRS-based circuits is severely limited for proteins containing internal methionines. Removing such methionines typically requires time-consuming and costly screening of mutant libraries. Here, we introduce a computational pipeline for zero-shot methionine removal and demonstrate its ability to generate methionine-free proteins for tunable polycistronic expression. We implement and compare the effectiveness of several protein language models and structure-based methods to predict successful substitutions and then use our pipeline to generate active methionine-free mutants of Renilla Luciferase and five proteins required for the assembly of gas vesicles. We then use these methionine-less genetic parts to compose LRS-based polycistronic circuits for the expression of gas vesicles, achieving an order of magnitude improvement in acoustic contrast compared to previously reported systems. Our zero-shot mutagenesis pipeline facilitates the implementation of more complex synthetic biology in mammalian cells and provides a broader framework for replacing genetically or chemically undesirable amino acids in proteins while preserving their function.

---

In pursuit of more precise control over natural or de novo functions in mammalian cells for research, diagnostic, and therapeutic uses, synthetic biologists are building ever more complex genetic circuits.^1–4^ Yet their efforts are often limited by the challenge of encoding stoichiometric multi-protein expression in a compact format suitable for efficient delivery. To overcome this challenge, recent developments take advantage of leaky ribosomal scanning (LRS), a phenomenon used by mammalian cells as well as viruses to systemically and differentially regulate protein expression levels.^5–9^ These approaches use genetic parts known as translation initiation sites (TISs) to modulate the translation frequency of multiple proteins by ribosomes recruited at the 5’-cap of an mRNA. Depending on the strength of a TIS placed at the start of an open reading frame (ORF), a predictable fraction of 43S ribosomal subunits scans past the initial ORF and commences translation at an alternate TIS for a downstream ORF.^10–12^ By placing ORFs in series with TISs in front of each ORF, the recently developed SEMPER method leverages LRS to yield tunable expression of multiple proteins from single-mRNA transcripts.^13^ SEMPER allowed the tunable co-expression of multiple fluorescent proteins, antibodies, and gas vesicle (GV) proteins, and it was compatible with both plasmid and mRNA-based delivery to cells. Unlike 2A peptides and internal ribosome entry sequences (IRES),^14–16^ SEMPER does not leave proteins with peptide scars or add significantly to construct length. Other recent studies have used LRS to create split genetically encoded calcium indicators and implement multi-protein expression in green algae for biomanufacturing and bioenergy.^17,18^

As demonstrated in these works and through natural evolution, LRS-based strategies can yield compact and tunable multi-protein expression. However, the application of LRS-based methods is greatly constrained by internal methionines (iMets) found within proteins, as the AUG codons encoding iMets can themselves act as TISs. This in turn leads a fraction of ribosomes to translate truncated or errant proteins instead of the intended downstream ORF (**Figure 1A**). Proteins often contain iMets, with over 95% of proteins in the human genome containing at least one iMet (**Figure S1).**^19^ Enabling the broad use of SEMPER and other methods relying on LRS therefore requires a convenient and resource-efficient way to mutate iMets to other amino acids while preserving a protein’s function. To reduce screening burden, zero-shot predictions from a range of protein language models and structure prediction models have been successfully incorporated into antibody engineering campaigns as well as for general leucine substitution in ribosomal subunits.^20,21^ Here, we develop MuteMe, a pipeline that uses zero-shot predictions to efficiently design protein variants without iMets (**Figure 1B**), enabling the use of these proteins in tunable SEMPER constructs (**Figure 1C**).

**Figure 1:**
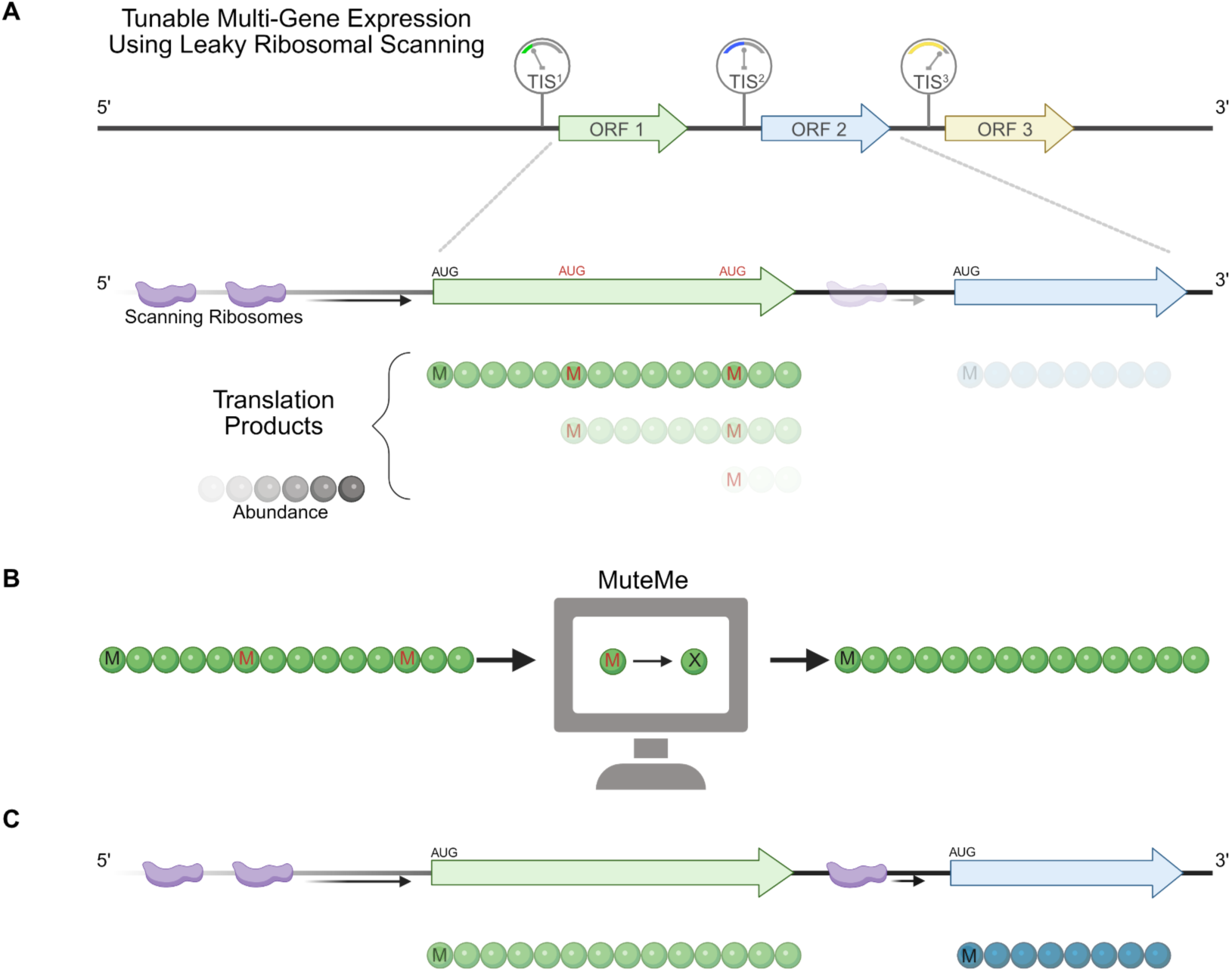
Mutating iMets with zero-shot predictions enables robust polycistronic expression using leaky ribosomal scanning. **A)** Tunable expression of multiple genes using leaky ribosomal scanning. Eukaryotic translation is governed by the mechanism of ribosomal scanning. Ribosomes scan for and initiate translation at translation initiation sites (TISs), composed of the AUG codon and adjacent nucleotides referred to as the nucleotide context. A fraction of ribosomes “leak” or scan past a TIS without initiating translation at a frequency dictated by the nucleotide context. Such ribosomes can thus scan for a TIS further down the transcript. Methionine residues internal to a protein’s structure are strictly encoded by the AUG codon, yielding alternate TISs at the mRNA level. Alternate TISs born out of these iMets, shown in red, can lead to the production of truncated protein products in addition to the major product. These protein isoforms are depicted by the green peptide chains. In the case of polycistronic expression systems, these alternate TISs limit the frequency with which scanning ribosomes can produce a downstream product of interest, as depicted by the blue peptide chain. Differences in opacity represent the abundance of each protein product and the relative ribosomal flux to each ORF. **B**) MuteMe uses zero-shot predictions from multiple computational tools to guide variant library design in pursuit of identifying a functional protein variant without iMets. **C**) Removal of iMets allows for increased production of the downstream product, yielding robust multi-protein expression from single transcripts.

We test the effectiveness of zero-shot predictors to yield methionine-less genetic parts for LRS-based systems, ultimately substituting 8 iMets from Renilla Luciferase (Rluc) and 14 iMets across several gas vesicle proteins (Gvps). Through assays of both single iMet mutations and fully mutated candidates, we illustrate some of the strengths and weaknesses of sequence- and structure-based models in the MuteMe corpus. Aided by Bayesian optimization strategies, we validate the compatibility of these mutants within LRS-based multi-protein circuits, yielding compact, stoichiometry-optimized gene circuits that improve GV-based ultrasound contrast in mammalian cells by 9.97-fold. Overall, the MuteMe pipeline provides a resource-efficient methodology to rapidly design methionine-less proteins for use in polycistronic mammalian circuits and provides a template for other mutagenesis campaigns aiming to replace genetically or chemically undesirable amino acids.

## RESULTS

### Zero-shot predictions yield active methionine-less mutants of Renilla Luciferase

Identifying a methionine-less mutant for a protein can be a resource-intensive problem, with 19^n^ possible variants for a protein with *n* iMets. Leucine, valine, isoleucine, and phenylalanine are commonly used to replace methionine due to their similar hydrophobicity, size, and interactions with ring systems.^22^ If the search space is limited to these four amino acids, screening for a methionine-less variant *in vitro* is more realizable for proteins with *n* ≤ 4 but remains burdensome for larger n. Traditional experimental strategies may further reduce screening burden by conducting site-directed mutagenesis on methionine positions individually followed by recombination of the top single mutants. However, this strategy requires multiple experimental cycles. To reduce the resources needed to identify an active methionine-less variant suitable for LRS-based systems, we used zero-shot predictions from pre-trained computational models to score single-mutant substitutions. We then recombined single-mutant substitutions *in silico* to generate fully methionine-less mutants. We first tested this pipeline on Rluc, which catalyzes the reaction of coelenterazine to coelenteramide, producing light. We selected Rluc as it is a challenging first test case; it contains eight internal methionines throughout its structure.

The pipeline contains an ensemble of machine learning and protein language models with a diverse set of inductive biases born out of their unique architectures, training tasks, and training datasets (**Figure 2A**). The masked-language models (MLMs) and autoregressive models (ARs) were trained on token prediction tasks that use attention mechanisms focused on either global or preceding subsequence context, respectively.^23–26^ The AR models used here are further distinguished by the k-mer lengths of preceding sequence used as context for causal prediction. AR and MLM models were trained on diverse sets of protein families found in MGnify, UniRef, JGI, UniProtKB, and/or BFD databases,^27–31^ yielding zero-shot predictions that reflect sequence constraints observed across a vast amount of protein sequence space. However, these generalizations may not fully capture the evolutionary constraints within individual protein families. Therefore, we included esm-msa-1b in the pipeline as it uses an attention mechanism to infer contacting residues and important sequence patterns within a family of proteins catalogued in an input multiple sequence alignment (MSA).^32^ We used ColabFold and DeepMSA2 to generate MSAs for Rluc of varying depth and diversity (**Figure S2**).^33,34^ Furthermore, we included Tranception with inference-time retrieval in the pipeline, which combines autoregressive sequence modeling with evolutionary information derived from curated MSAs.^25^

**Figure 2:**
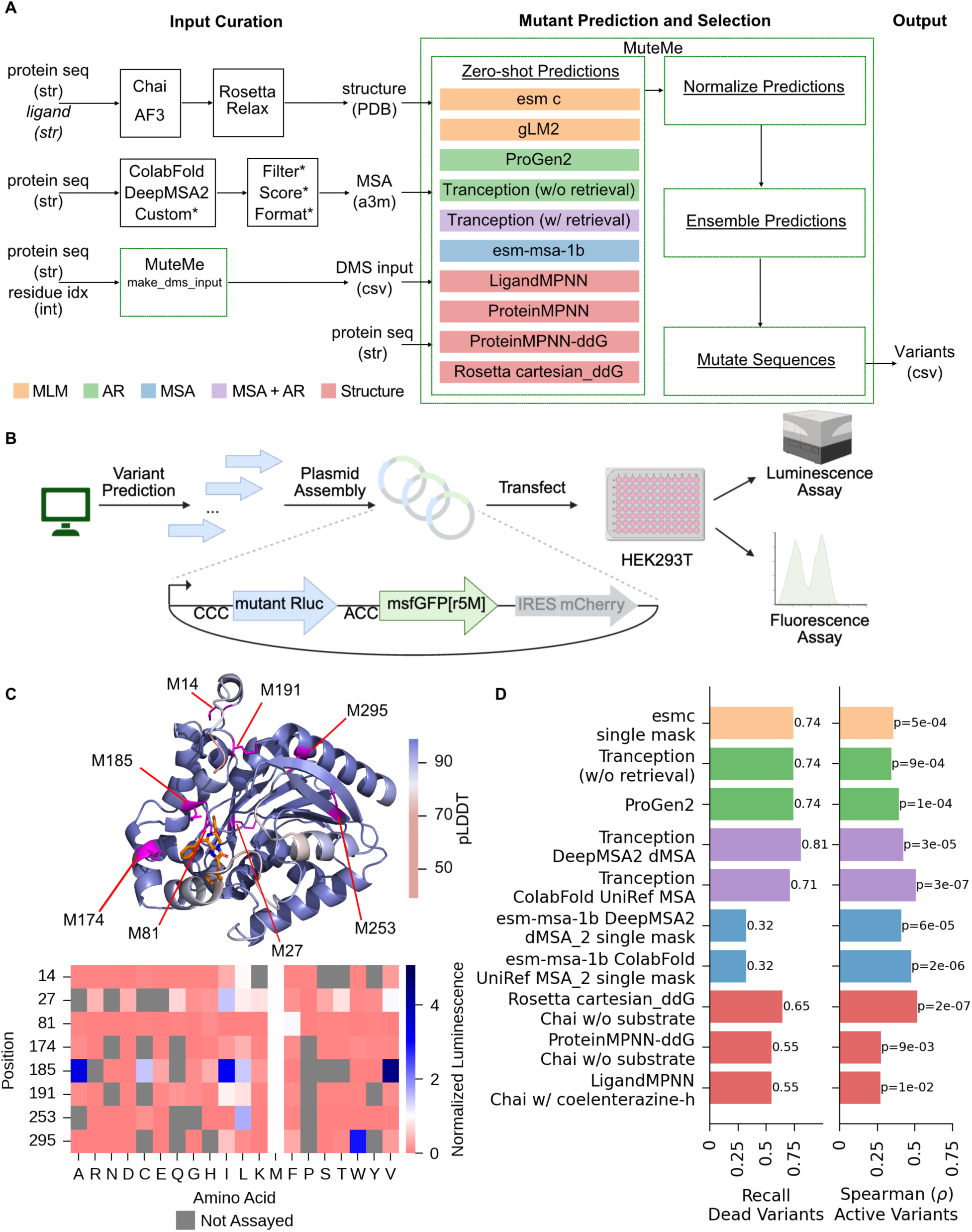
Performance of zero-shot predictors on the task of methionine mutation within Renilla Luciferase. **A)** The pipeline contains protein language models, structure-conditioned neural networks, and physics-based free-energy calculations. Structural, protein sequence, and/or MSA inputs are first curated. The * denotes that additional filtering and formatting may be required for MSA inputs on a case-by-case basis. The pipeline wrapper queries the models with the given inputs to extract scores for single mutants. Predictions are z-score normalized. Single-mutant predictions are then ensembled within and across models to create multi-mutant candidates. **B)** Variant sequences predicted by the pipeline were cloned into a backbone containing a downstream fluorescent marker. Plasmids were transfected onto HEK293T cells. Dual luminescence and fluorescence measurements were collected. **C)** *Top*: Protein structure of wild-type Rluc. The structure depicted was obtained using Chai-1 with coelenterazine-h submitted as a SMILES string. The shading represents relative pLDDT confidence. Internal methionines are highlighted in magenta. The substrate is depicted in orange. *Bottom:* Luminescence assay results for single mutants. Glow-type luminescence measurements are normalized to that of the wild type, also depicted in the plot for Amino Acid “M”. Mean values of triplicate measurements are depicted (N=3, statistical significance is reported in **Figure S4**). Fluorescence measurements for single mutants are reported in **Figure S5**. **D)** Model predictions were compared to assay results to evaluate performance. *Left:* Thirty-one mutants had luminescence activity within three standard deviations of the negative control and were considered inactive. Recall metrics were calculated between the bottom 31 predictions from each model and the 31 dead mutants in the assay. *Right:* The models were evaluated for their ability to predict relative mutant activity of alive mutants. For mutants with measurable activity, Spearman rank correlations were calculated between the assayed mutant activities and the marginal scores from each model.

Aside from protein language models, we also included message passing neural networks (MPNNs), such as ProteinMPNN and LigandMPNN, to consider structural insights in our mutant prediction pipeline.^35,36^ Zero-shot scores from these models reflect how likely an amino acid is to be found at methionine positions in a protein’s backbone structure. LigandMPNN further conditions these scores on substrate atoms in the active site. We also included ProteinMPNN-ddG,^37^ which applies a correction to marginal scores derived from ProteinMPNN to better predict stability of variant structures. Finally, we compared these statistical learning models with Rosetta cartesian_ddG, which implements physics-based, free-energy difference calculations (ΔΔG) to predict stability changes between mutant and wild-type structures.^38,39^ Chai-1 was used to predict apo and holo structures as described in **Methods**.^40^ The Chai-1-predicted structure demonstrated strong agreement with the experimentally determined structure of an Rluc variant, supporting its use for structure-based predictions (**Figure S3**). In all cases, we calculated marginal scores between a single mutant and its corresponding wild-type sequence.

Using cost-effective Golden Gate assembly strategies and Long-read every variant Sequencing (LevSeq),^41,42^ we constructed and sequenced Rluc variants with mutations at iMet positions. Variants were assembled into a backbone, where the variant was the first ORF driven by a medium-strength CCC TIS. The variant was immediately followed by a monomeric superfolder green fluorescent protein without iMets (msfGFP[r5M]) in the second ORF position driven by a strong ACC TIS.^13^ The backbone also contained an IRES-mCherry near the 3’ end of the transcript. The variant assemblies were then transfected onto HEK293T cells in triplicate and assayed for luminescence activity as well as fluorescence (**Figures 2B, S4-S5).**

To evaluate the robustness of our screening methodology and illustrate the strengths and weaknesses of the models in the pipeline, we first assayed their ability to predict the functionality of single mutants. For this purpose, we mutated every methionine position to a variety of other amino acids, including substitutions favored by multiple models, low-scoring substitutions as negative examples, and a set sampled evenly from the remaining substitutions ranked by model consensus (**Figure 2C**). We tested all substitutions at position 81 because multiple models predicted low scores for mutants at this position. Our assay results revealed at least one partially active methionine mutant for each position, and in some cases rediscovered previously reported improvements in function relative to wild type.^43^ Using this luminescence data, we evaluated each model’s ability to predict inactive single mutants (recall) and rank the luminescence output of active single mutants (Spearman rank correlation). Esm-msa-1b performed relatively poorly on predicting which mutants would be inactive (**Figure 2D**, *Left*), achieving below 50% recall. Conversely, the structure-, MLM-, and AR-based methods were more accurate at predicting which variants were deleterious. When provided a dMSA input, Tranception outperformed all other models on this task. On the task of ranking active mutants (**Figure 2D**, *Right*), the MSA-based methods performed far more competitively with the other ML models. LigandMPNN performed poorly on predicting activities. Rosetta cartesian_ddG had the highest Spearman rank, suggesting mutant activity is correlated with predicted stability of Rluc. Although ProteinMPNN-ddG is designed to recapitulate ΔΔG calculations of physics-based methods, it did not perform as well as Rosetta cartesian_ddG on this task. Additional models and their performance evaluations are reported in **Figure S6.**

In parallel with single mutants, we constructed fully methionine-less Rluc variants, referred to here as “full mutants,” by combining top-ranked single-mutant predictions. Importantly, these full mutants were generated before the individual single mutants were experimentally assayed. For each model, we constructed Rluc variants by recombining the highest scoring single mutant at each position predicted by that model. Furthermore, we hypothesized that ensembling predictions across models could yield additional variants benefiting from the confluence of model inductive biases. To construct a diverse set of models for ensembling, we selected a maximum of two predictions from models in non-structure categories and balanced them with three sets of predictions from the Structure category. We then aggregated predictions across models in the ensemble using simple statistics, such as mean, upper confidence bound, lower confidence bound, and summative ranking methods—akin to ranked-choice voting—to generate full mutants. Models included in this ensembled set are shown in the main text while other models and parameterizations explored are depicted in **Figure S7**. Model selection for the ensembled set is further described in **Methods**. We compared these full mutants to four methionine-less variants in which all eight internal methionines were replaced uniformly with leucine, isoleucine, valine, or phenylalanine (**Figure 3A**). We refer to these mutants as “Rational Designs.” Mutants that were not successfully constructed or sequence-verified were not assayed and are indicated as no data (n.d.) in the figure.

**Figure 3:**
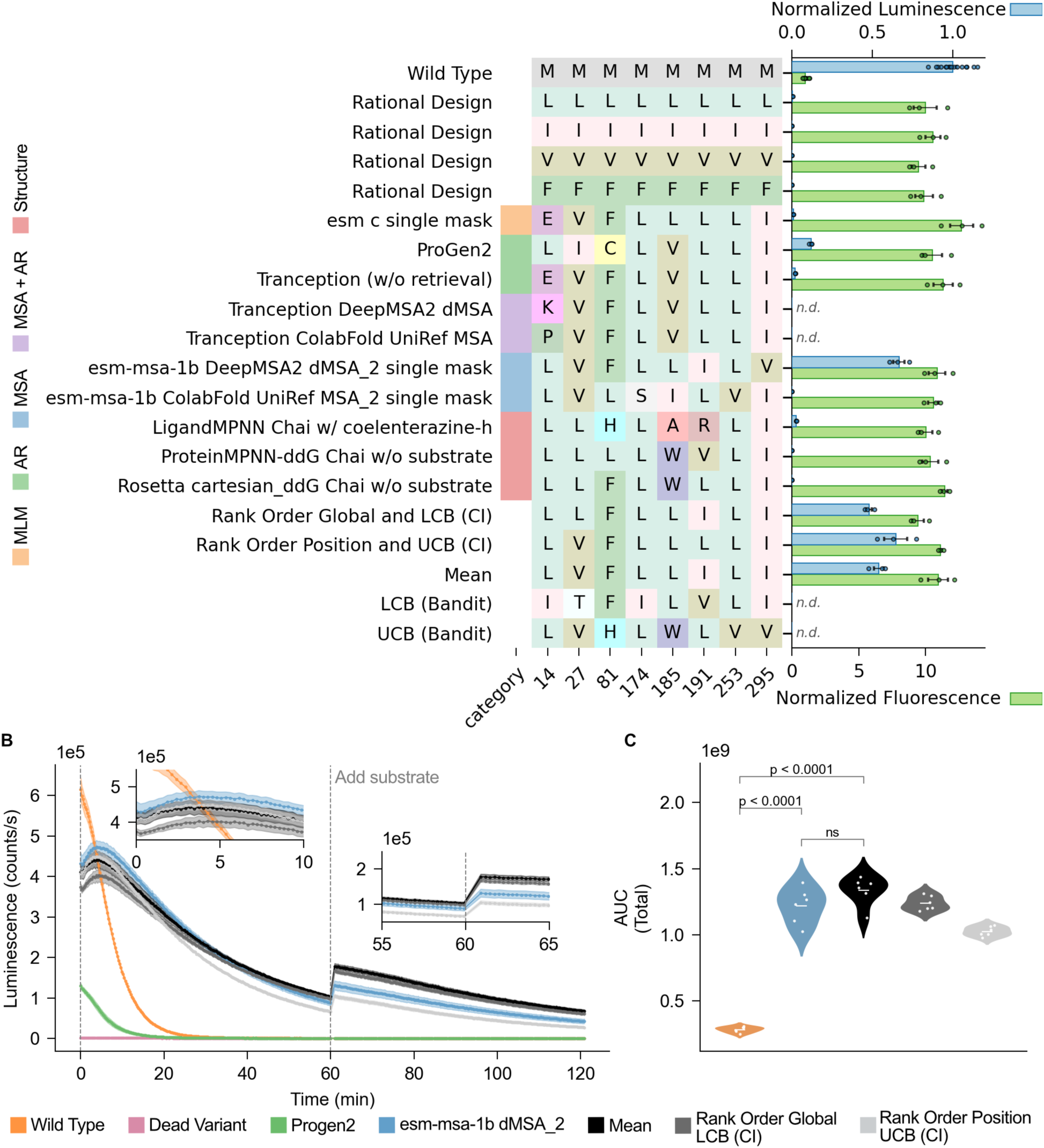
Ensembling predictions within and across models yields active full mutants for Rluc. **A**) Comparison of mean luminescence and fluorescence activities for full mutants normalized to wild-type activities. For each model, a full mutant was generated by taking the top scoring mutant at each position. From a reduced set of models, marginal scores were aggregated by multiple methods to yield additional full mutant candidates. Mutants that were not assayed are labeled with no data (n.d.). Error bars depict standard error of the mean (SEM). Gating methodology is described in **Methods** (N=3 for mutants, N=15 for wild type). **B**) The top 5 mutants were subjected to a time-course kinetics assay to assess glow behavior. Several predictions demonstrated extended glow kinetics compared to the wild type. Shading depicts SEM (N=6). *Inset Left:* Luminescence in the first 10 minutes. *Inset Right*: Luminescence at second substrate addition. **C**) The area under the curve (AUC) was calculated from each trace using trapezoidal summation to identify candidates with higher overall luminescence output over the full time course. Replicates are AUC values calculated for each replicate trace. White lines depict the mean of the replicates. Significance was evaluated using Welch’s two sample t-test (N=6), with p-values adjusted for multiple comparisons using the Benjamini-Hocheburg procedure.

Rational Designs generated through full substitution with I, L, V, or F had less than 1% of the luminescence activity of the wild type. Multiple zero-shot predictors independently yielded full mutants with measurable activity compared to a non-luminescent control (E144Y).^44^ When supplied with an MSA of diverse homologs subsampled from DeepMSA2’s dMSA, esm-msa-1b yielded the highest performing full mutant. In comparison to the wild-type protein, the full mutants without iMets enabled an order of magnitude increase in downstream ORF translation, as measured by GFP fluorescence, demonstrating effective LRS read-through.

Three mutants generated by cross-model ensembling demonstrated measurable activity. Although the ensemble used here included more predictions from protein language models than from structure-based methods, our UCB (Bandit) strategy helped preserve contributions from the latter. By rewarding variation in predictions across the ensemble, this strategy selected mutations at positions 81 and 185 that were favored by structure-based methods. While the resulting mutant was not assayed, its selection illustrates that the choice of statistical aggregation functions used can yield diverse predictions that do not solely reward model agreement, which can be easily biased by the models selected for the ensemble. We also used model evaluations outside our ensembled set to create additional potential mutants, showcasing that masking strategy and MSA diversity and depth can be used to generate distinct candidates (**Figure S7**).

Our top performing mutants also improved in other aspects. From kinetic time courses, we found that our top full mutant variants demonstrated extended glow kinetics as compared to the wild type (**Figures 3B, 3C**). In addition, the wild-type enzyme showed only limited luminescence recovery following a second substrate addition, whereas several full mutants generated using our ensembling strategies exhibited stronger post-addition signal recovery. While extended glow phenotypes are useful for imaging, future campaigns seeking to more closely preserve wild-type behavior may benefit from incorporating assays and predictive models that explicitly capture the desired functional properties.^45^

### Zero-shot predictions yield active methionine-less variants for gas vesicle proteins

After demonstrating success on Rluc, we set out to extend the MuteMe pipeline to another class of proteins where tunable polycistronic expression is particularly important. Gas vesicles (GVs) are air-filled protein nanostructures commonly used as genetically encodable contrast agents and actuators for ultrasound.^46–48^ Upon expression in mammalian cells, GVs adapted from *Anabaena flos-aquae* (“Ana”) have enabled the study of dynamic cellular processes, such as tumor growth and tumor-killing by cellular therapies *in situ*.^49–51^ GVs are predominantly composed of a single repeating structural subunit called GvpA,^52^ which is assembled into the final gas vesicle shell through the collaborative work of six or more assembly factors (AFs) known collectively as the gas vesicle proteins (Gvps) (**Figure 4A**). Little is known about the structure and function of individual Gvps, with the exception of GvpF and GvpN, which have a solved crystal structure and strong evidence of AAA+ ATPase activity, respectively.^53^

**Figure 4:**
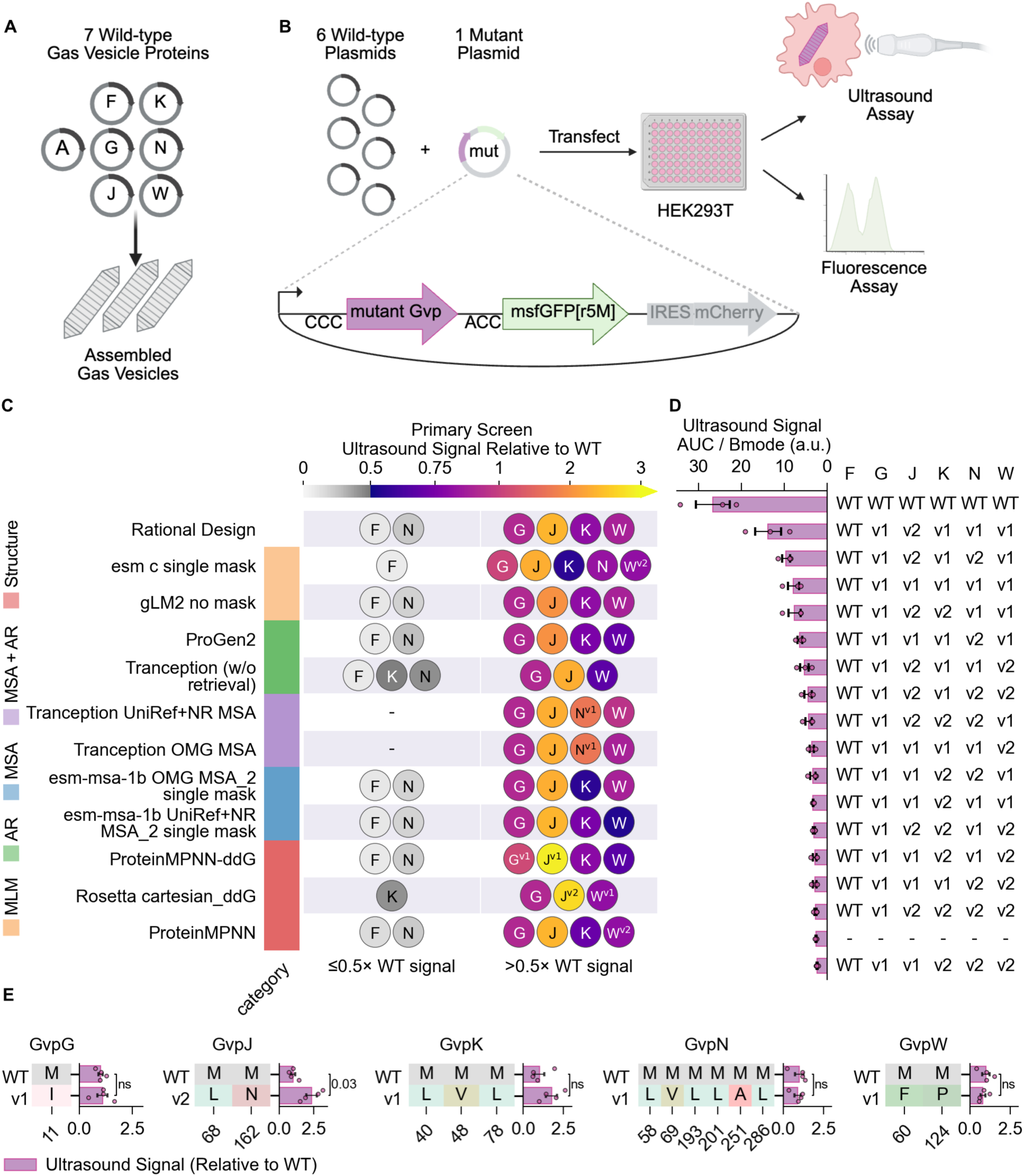
Zero-shot pipeline predicts methionine-less mutants on a diverse set of gas vesicle proteins. **A**) Seven wild-type genes are required to produce gas vesicles from *Anabaena flos-aquae.* Each Gvp is harbored on a monocistronic expression vector under a CMV promoter. **B**) Six of the wild-type genes are mixed along with a variant of the seventh, completing the set. For the tested mutant, the variant ORF is under a medium-strength TIS (CCC) followed by a downstream msfGFP[r5M] under a strong TIS (ACC). An IRES-mCherry is included on the vector. Plasmid mixtures are transfected and assayed for acoustic contrast. **C**) Performance evaluation of each model’s capacity to predict active mutants. The performance of the variants predicted by each model are summarized into two fold-change buckets. The first bucket contains variants that had activity less than or equal to 50% of what was achieved by the wild type. The second bucket contains variants that had appreciable acoustic contrast, defined as greater than 50% of that achieved by the wild-type sequence. The model instances depicted in the main text are only those whose predictions were used for cross-model ensembling. Predicted mutants that were not assayed are not depicted in either bin. Mutants that were carried forward are referenced by their superscript (v1 or v2). All model predictions and similarities among them are reported in **Figures S10-S22**. **D**) Identifying a working set of mutants that produce ultrasound contrast. The top 1-2 performing mutants for each Gvp as identified by the primary screen were transfected in unique sets. Wild-type GvpF was used for all sets. The ultrasound outcomes were compared to an all wild-type mixture. AUC / Bmode values without wild-type normalization are reported as described in **Methods** (N=3, error bars depict SEM). **E)** Validation of mutants that work together. The set of mutant Gvps that yielded the highest ultrasound contrast when transfected together were subjected to additional validation for ultrasound and fluorescence contrasts as described in **Methods**. Measurements are reported with respect to what was achieved by the wild-type sequence. Significance was calculated using a two-sided Welch’s t-test (N=4, error bars depict SEM).

Previous methods to express Ana GVs in mammalian cells have predominantly split the Gvps across multiple vectors.^49–51^ For efficient GV production, these systems require the vector housing GvpA to be delivered to cells in higher copy numbers compared to those carrying the AFs. However, these systems suffer from the inherent stochasticity of multi-vector co-delivery. Therefore, recent works have achieved GV expression from a single polycistronic circuit by using LRS to express GvpA in excess of the AFs. Unfortunately, these single-vector circuits perform worse than the multi-vector systems in a head-to-head comparison.^13^ Towards achieving a single-vector circuit with improved acoustic contrast, we will first apply MuteMe to the AFs to yield methionine-less parts. These Gvps contain between 1 and 8 iMets each. We will then use these genetic parts to compose circuits that further tune the expression stoichiometries of AFs, improving GV assembly and acoustic contrast.

For MSA-based models, we curated our own MSA inputs through mining Gvp homologs from UniRef, MGnify, RefSeq non-redundant (NR),^54^ and/or Open Metagenomics (OMG) datasets (**Figure S8**, **Extended Methods S1, S2**).^55^ To curate structural inputs, we used AlphaFold3.^56^ We also considered multimer structures for the Gvps (**Figure S9**). For instance, the hexamer structure for GvpN demonstrated modest ipTM scores and was used to conduct predictions along with the monomer GvpN structure. As mixed-token language models have been shown to embed useful structural and coevolutionary information between proteins, we also included predictions from gLM2 in our pipeline using an input string combining native Gvp protein sequences and intergenic nucleotide sequences.^57^ Models depicted in the main text were chosen for cross-model ensembling.

We expressed each mutant Gvp alongside the remaining wild-type Gvps provided on monocistronic expression vectors. The mutant Gvp was expressed off the same 2-ORF backbone plasmid as used for Rluc, containing an msfGFP[r5M] in the second ORF followed by an IRES-mCherry. We measured nonlinear ultrasound contrast using cross-propagating wave amplitude modulation (xAM) imaging to gauge activity of each Gvp mutant (**Figure 4B**).^58^ As a summary of preserved functionality in our primary screen (**Figure 4C**), we categorized mutants into two bins: equal to or less than 50% acoustic signal as compared to wild type or greater than 50% acoustic signal as compared to wild type. For this comparison, wild-type proteins were tested in the same 2-ORF backbone as the mutants. Mutants that were not successfully constructed or sequence-verified were not assayed and are not depicted in either of the two bins.

Our prediction strategies yielded methionine-less variants with greater than 50% wild-type activity for 5 out of 6 Gvps, successfully eliminating a total of 14 iMets across these 5 proteins. esm c yielded five out of six Gvps in the upper bin. Tranception conditioned on the MSAs curated through this work yielded active GvpN mutants with near wild-type signal. The “rational” approach of replacing all methionines with leucines yielded variants for four Gvps with activities in the upper bin. All of these Gvps contained three or fewer methionines. Predictions conditioned on the hexamer structure of GvpN were distinct from those conditioned on the monomer structure (**Figure S19**). Yet, mutants predicted by structure-based methods generally did not perform well for GvpN regardless of the input structure used. Multiple models predicted identical mutants. All full mutant predictions and their performance in our primary screen are described in **Figures S10-S22.**

The pipeline was unable to predict a fully methionine-less GvpF, which naturally contains eight methionines. Following up on this result, in lieu of an exhaustive site-saturation mutagenesis screen, we tested two single mutants for GvpF at each methionine position (**Figure S11B**). These single mutants were commonly scored favorably across models in the ensembled set. Mutations to M67 and M196 were identified as deleterious to GvpF activity. Recombining top single mutants while maintaining M67 and M196 yielded an active GvpF mutant with near wild-type activity (**Figure S23**). Thus, this alternate methodology using zero-shot predictions can be considered to identify troublesome positions and deliver active variants with a reduced number of iMets.

As each Gvp mutant in the primary screen was transfected with the remaining set of wild-type Gvps, we wanted to confirm that the mutants could perform productively together. As identified by superscript variant labels, the top 1-2 mutants for each Gvp from the primary screen were assayed in a combinatorial fashion to identify a set of Gvp mutants that could yield ultrasound signal. Some of these top mutants were predicted using our cross-model ensembling strategies or by models outside of the set used for ensembling (**Figure S10**). The wild-type GvpF was used moving forward. Some mutant mixtures produced no ultrasound contrast, suggesting that beneficial inter-protein interactions may be altered for some sets of mutants (**Figure 4D**). The Gvp mutants that produced strong ultrasound signal when used together were subjected to an additional validation experiment, following a similar strategy to the primary screen. Each mutant Gvp delivered ultrasound contrast on par with its respective wild type, with GvpJ^v2^ yielding improved contrast when expressed along with the wild-type set (**Figure 4E**). Consistent with the mechanism of LRS, these validated methionine-less Gvps also yielded an order-of-magnitude improvement in expression of the downstream fluorescent reporter (**Figure S24**).

Taken together, our results demonstrate that zero-shot prediction can guide the design of variant libraries for removing internal methionines from proteins with diverse sequences, structures, and limited prior engineering data. Some models performed better on some proteins than others, illustrating that using multiple models can increase the chances of achieving near wild-type activity across a broad set of protein targets.

### Bayesian optimization guides design of productive polycistronic circuits using mutant Gvps

To demonstrate the utility of the methionine-less ORFs generated by this work, we used them to design SEMPER circuits to improve ultrasound contrast compared to previously reported single-vectors for GV expression.^13^ Before we could encode the proteins into a single transcriptional unit, however, we first needed to constrain our design space by identifying productive stoichiometries of our Gvp components. Recent works have optimized outcomes of multi-component systems using experiment-driven active learning cycles coupled with Bayesian optimization. For instance, Pandi et al. created an active learning workflow to optimize metabolic networks *in vitro* using high-throughput automation.^59^ Similar approaches are used to engineer proteins and protein production, optimize media for cell culture, and map composability rules of genetic parts in engineered circuits.^60–63^

To enable rapid exploration and identification of useful protein stoichiometries for Ana GV expression in mammalian cells, we devised a high-throughput screening strategy using Bayesian optimization (**Figure 5A**). We cloned each mutant as well as the wild-type GvpF and GvpA into individual expression plasmids under a CMV promoter. We then used automated droplet dispensing to mix these monocistronic plasmids in defined ratios and transfect them onto HEK293T cells. Samples were assayed for ultrasound signal. Conditions tested are reported using plasmid expression units (peu) where 1 peu = 0.417 fmol of transfected plasmid DNA per one well of a 96-well plate. Throughout our experiments we maintained a set of controls for normalization as well as to aid interpretability. Specifically, we identified two conditions whereby doubling the quantity of AFs yielded a two-fold improvement in acoustic contrast. We refer to these controls as the Low AF and High AF controls.

**Figure 5:**
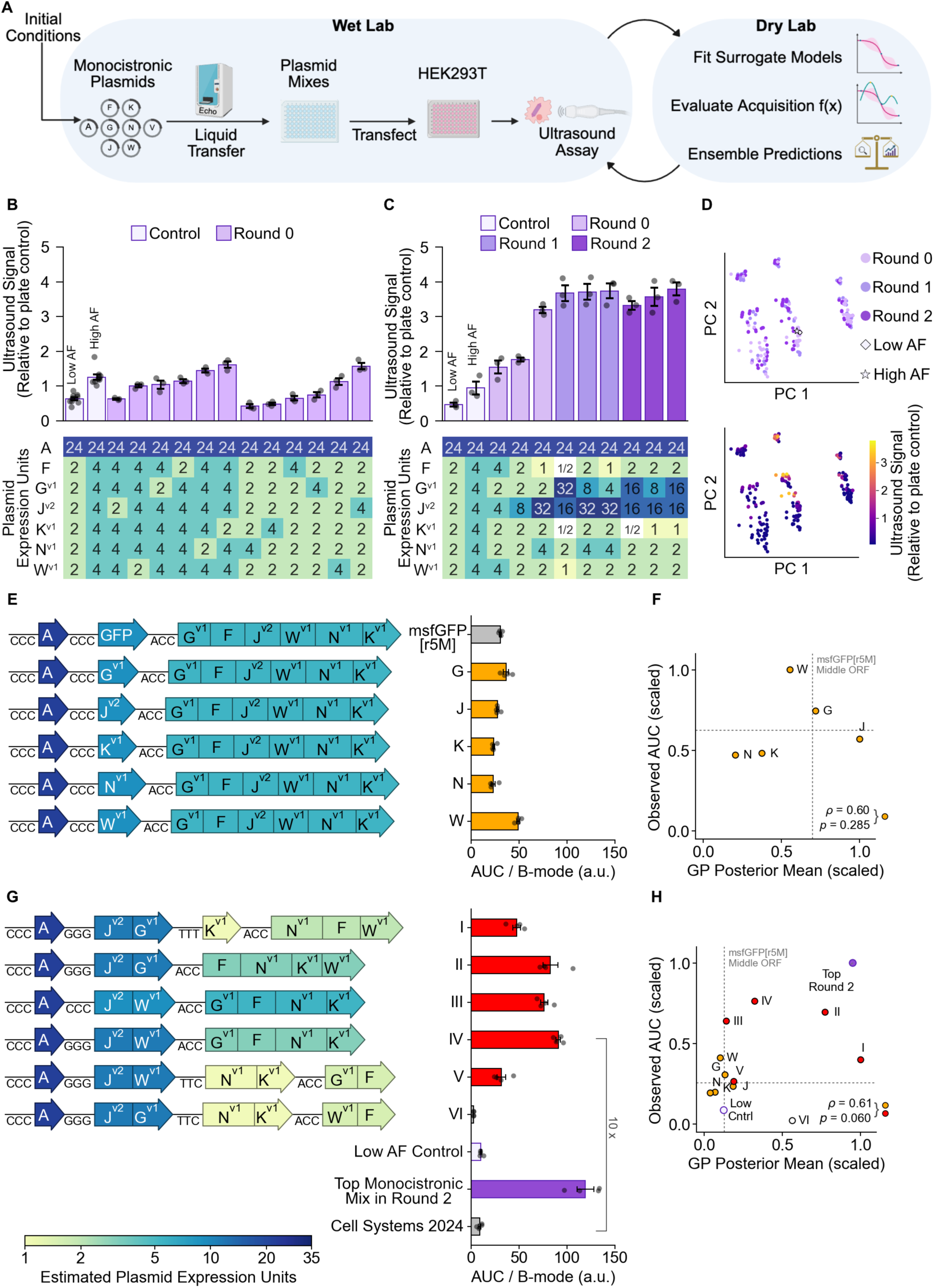
Constructing LRS circuits for improving ultrasound contrast from gas vesicles. **A)** Workflow for Bayesian optimization campaign to identify useful Gvp stoichiometries. Monocistronic plasmids harboring individual Gvps were mixed in unique ratios and transfected onto HEK293T cells. Samples were assayed for acoustic contrast. An initial round of conditions (Round 0) was assayed to train surrogate models. Acquisition functions were then used to suggest additional mixtures for testing. Two rounds of screening were conducted in addition to Round 0. **B)** Subset of Round 0 that include downregulations and upregulations of individual Gvps. Ultrasound measurements were normalized to a common plate control condition. Quantities of individual Gvp plasmids used for transfection are reported in plasmid expression units (peu) where 1 peu = 0.417 fmol of plasmid. Low AF and High AF control conditions, where AFs are doubled between conditions, were also included on all screening plates (N=3 for non-control conditions, N=9 for control conditions, error bars depict SEM). **C)** The best three conditions from each round in the campaign (N=3, error bars depict SEM). **D)** Overview of all conditions screened in optimization campaign. Principal component analysis (PCA) was conducted using the peu values for each condition. The first and second principal components are depicted. *Top*: Conditions are colored by their respective screening rounds. High AF and Low AF controls are also depicted. *Bottom:* PCA plot shaded by ultrasound signal relative to the plate control. The mean ultrasound value of triplicate measurements is depicted. **E**) Upregulation of individual mutant Gvps. 3-ORF SEMPER circuits were constructed to upregulate a mutant Gvp. msfGFP[r5M] was also tested in this architecture to establish a baseline expression value for comparison. The hue of parts in the depicted circuits represent the estimated peu of each ORF. Proteins encoded in a single ORF may be chained together using 2A peptides, as depicted by the vertical line breaks. The mean ultrasound measurements are depicted in the bar plot (N=4, error bars depict SEM). **F)** Comparison of mean experimental observations (Observed AUC) to signal predicted by the Gaussian process (GP Posterior Mean) for Figure 5E. Each axis is scaled relative to the max value on its respective axis. The fully trained GP was used to predict posterior mean values for each circuit using an input vector of peu estimates for each gene. Spearman rank correlation and p-value are depicted. The grey dashed lines depict the values for the circuit that has msfGFP[r5M] in the middle ORF. **G)** Additional constructs designed based on design rules learned from the optimization campaign. The Low AF control and the top performing condition from the final round of optimization (Top Monocistronic Mix in Round 2) are provided for comparison. Circuits from this work are compared to the leading single vector for GV expression (Cell Systems 2024). An equal mass of 100 ng was transfected for all polycistronic circuits tested (N=4, error bars depict SEM). **H)** Comparison of mean experimental observations (Observed AUC) to signal predicted by the Gaussian process (GP Posterior Mean) for Figure 5G. Only red and orange points are considered in the Spearman rank correlation. Construct VI was excluded from the calculation as it does not satisfy our requirement of a scarless GvpW. Orange points and grey dashed lines are reproduced from Figure 5F.

To begin our Bayesian optimization campaign towards identifying productive stoichiometries of Gvp components, we first collected a seed dataset (Round 0) of 119 conditions to train our surrogate models. We used half of this screen to interrogate the signal gap between Low AF and High AF controls, including stoichiometric combinations in which AFs were upregulated or downregulated individually (**Figure 5B**), deleted individually, upregulated in sets of two, and upregulated in sets of three (**Figure S25A**). These mixtures all contained GvpA at 24 peu (~10 fmol). Using a combination of farthest point sampling as well as k-means and hierarchal clustering, we also assayed a set of near-random combinations in GvpA regimes of 48 peu, 24 peu, and 8 peu (**Figure S25B-D**). All values depicted are normalized to a common control measured in triplicate in every experimental plate. In the regime about our control conditions, we determined that decreasing the peu for GvpN^v1^or GvpK^v1^ by half led to increases in signal above the High AF control. We also found doubling the peu for GvpJ^v2^ or GvpW^v1^also increased signal as compared to the Low AF control.

Using the Round 0 dataset as a starting point, we iteratively trained and evaluated a Gaussian Process (GP), Boosted Tree, Random Forest, and Ridge regressor over two experimental rounds (**Figures 5C, 5D**), with the top three performing conditions from each round reported in **Figure 5C**. We screened 117 conditions in Round 1 and 114 conditions in Round 2 (**Figure S26-S31**), with our best condition in Round 2 yielding a 7.4 ± 1.2-fold improvement over the Low AF control (mean ± SEM; N=3). We chose Round 2 as the stopping point for our optimization campaign as improvements began to saturate. Ultimately, the conditions with the highest signal commonly preferred the AFs to maintain the following relative expression levels: GvpJ^v2^ ≥ GvpG^v1^ > GvpN^v1^ ≥ GvpW^v1^ ≥ GvpF > GvpK^v1^. The highest performing conditions were identified within the 24 peu GvpA regime. The acquisition functions used to prepare exploitive and explorative sets of conditions are described in **Figure S32**.

Next, we sought to use the fully trained GP to help us prioritize polycistronic circuit architectures for testing. Using estimates for TIS strengths in the literature,^11–13^ we estimated the expected peu for each Gvp gene translated from a polycistronic transcriptional unit (see **Methods**). To evaluate the concordance between the peu estimations made for the polycistronic circuits and those used for the monocistronic plasmids, we constructed a small panel of 3-ORF constructs and compared their observed acoustic contrast to the GP’s posterior mean value evaluated on the peu estimations. In this panel, GvpA, was encoded in the first ORF driven by a medium strength CCC TIS (**Figure 5E**). Notably, GvpA natively contains no iMets. The second ORF position was also driven by a CCC TIS. Various proteins were tested in this middle ORF. Finally, a strong ACC TIS was used to drive the last ORF containing the five methionine-less Gvp variants identified in **Figure 4E** along with the wild-type GvpF. In this trailing ORF, all sequences were linked together using 2A peptides. The GP captured some general trends, demonstrating that upregulation of GvpN^v1^ and GvpK^v1^were more deleterious to signal as compared to the other Gvps (**Figure 5F**). Upon upregulation of GvpW^v1^, we observed an unexpectedly high improvement relative to the GP’s expectation. Upon closer investigation of the curated OMG MSAs, we identified a highly conserved sequence on the C-terminus of GvpW, suggesting the 2A peptide scar on GvpW^v1^ may be deleterious to GV assembly in a manner not captured by the GP (**Figure S33**).

We then set out to design a small cohort of constructs by employing filtering criteria on our design space. Specifically, we enforced that GvpW^v1^ could not have a C-terminal peptide scar, GvpF had to be in the final ORF as it contained all original iMets, and GvpA had to be driven by a CCC codon in the first ORF to maintain consistent expression across tests (**Figure 5G**). Furthermore, we stipulated the final ORF had to be driven by a strong ACC codon to minimize loss of scanning ribosomal flux. We moved forward with testing circuits I and II as the GP scored them highly and they followed the relative expression rules learned from the BO campaign based on our peu estimation. Construct II yielded 69% of the signal that was observed for the top performing condition from Round 2 of the BO campaign. We also tested constructs III, IV, and V, which included circuits that upregulated GvpW^v1^ and GvpJ^v2^ and/or downregulated GvpN^v1^ and GvpK^v1^. These were designed to combine the best upregulations and downregulations as observed in the Round 0 upregulation screen (**Figure 5B**) and the 3-ORF upregulation panel (**Figure 5E**). Construct IV achieved 76% of the signal that was observed for the optimized monocistronic plasmid mixture. This represents a signal increase of 9.97-fold compared to the best reported LRS-based polycistronic circuit for the expression of gas vesicles,^13^ when transfected on an equal mass basis.

Our Bayesian optimization campaign yielded general design rules for maximizing ultrasound signal. By comparing predictions from our fully trained GP to our first set of polycistronic circuits, we inferred GvpW ^v1^ had sensitivity to C-terminal scarring. The loss of signal between construct VI and V further supported this theory. We used the results of our screen as well as scores yielded by the GP to guide our construction of additional circuits that further improved signal. The GP was likely unable to achieve a significant Spearman correlation for ranking our designs due to incomplete congruence between transcriptional and translational tuning methods as estimated here as well as incomplete accounting of the effects of peptide scarring (**Figure 5H**).

## DISCUSSION

Our results establish an end-to-end workflow of computational and experimental strategies for generating protein parts without iMets for use in LRS-based circuits. The MuteMe pipeline successfully predicted zero-shot single- and multi-site methionine mutations by leveraging the output of multiple ML models. We first demonstrated the performance of these models on Renilla Luciferase using structural inputs with and without substrate context as well as by using a set of MSAs curated by DeepMSA2 and more user-friendly methods like ColabFold. Our pipeline provided an opportunity to compare the performance of several model types. Energy minimization methods outperformed ML models on grading luciferase activity of single mutants of Rluc. When we applied the MuteMe pipeline to a set of interacting gas vesicle proteins, we obtained methionine-less mutants with near wild-type activity for 5 out of 6 of the Gvps, mutating out 14 iMets. Some of the top mutants were predicted by models that used MSAs curated by this work that respect gene cluster synteny of *Anabaena flos-aquae* Gvps. Finally, our Bayesian optimization campaign using monocistronic plasmids informed relative expression levels that boosted acoustic contrast and yielded a trained GP. Through comparing GP predictions against experimental observables for our panel of singlet upregulation circuits, we were able to infer composability rules for our genetic parts. Taken together, the strategies employed here enabled us to select a small cohort of polycistronic circuits from a design space of over 1 billion, yielding polycistronic circuits for the expression of gas vesicles that produced an order-of-magnitude improvement in acoustic contrast over previously reported systems.

We believe this analysis can help guide researchers on which models to choose for mutation prediction based on the availability of inputs. For instance, esm c and ProGen2 yielded full mutants with at least starting activity for many of our test cases, suggesting these models could prove useful for proteins that do not have easily obtained high-fidelity MSAs or structures. We found that DeepMSA2 and manual homolog mining provided effective strategies for constructing higher-quality alignments that enhanced outcomes from MSA-based methods. Future efforts can also readily extend the methodology and computational tools described here for incorporating zero-shot predictions to seed directed evolution campaigns and mutate non-methionine positions.

The libraries generated by the MuteMe pipeline relied on independent single-mutant predictions. Consequently, the pipeline may perform poorly when mutations exhibit strong epistatic or structural interactions. MSA-based methods supplied with well-curated alignments may capture such interactions and yield functional multi-site mutants by simultaneously masking positions with suspected interactions. Alternatively, iteratively masking, scoring, and introducing mutations *in silico* may offer a promising strategy for designing multi-mutant proteins. Our inability to generate a functional methionine-less GvpF variant may reflect these limitations. For example, mutations at GvpF M67 and M196 may disrupt interactions with residues in other Gvps. Future work could use categorical Jacobians computed with gLM2 to identify possible interactions between GvpF methionine positions and other residues across the GV protein cluster.^55^ Direct coupling analysis applied to the OMG MSAs curated here could also identify co-evolving residues within or between proteins.^64^ These approaches could guide the design of compensatory mutations in interacting proteins, potentially enabling methionine substitutions at GvpF positions that were intolerant to mutation in this study.

LRS-based protein expression systems promise to enable compact, scarless, and ratio-tunable polycistronic protein expression. But the major drawback has been the lack of modularity of protein-coding parts due to the presence of internal methionines. Taken together, the methodology showcased here makes it possible to rapidly domesticate protein parts for use in LRS systems. Using zero-shot predictors in the MuteMe pipeline, researchers can cut down on experimental tests and jump directly to assaying small libraries of fully methionine-less mutants. With methionines out of the picture, mammalian synthetic biologists have yet another go-to methodology to design increasingly complex polycistronic circuits.

## METHODS

### Structural predictions

The amino acid sequence for Renilla Luciferase (Uniprot: P27652) was passed to the Chai-1 web server along with a SMILES representation of coelenterazine-h C1=CC=C(C=C1)CC2=C(N3C=C(N=C(C3=N2)CC4=CC=CC=C4)C5=CC=C(C=C5)O)O obtained through NCBI’s PubChem resource. MMseqs2 MSA usage was enabled for the prediction. No additional templates or restraints were specified. The resulting CIF structure file was further processed as described later in this section.

Amino acid sequences for each of the Gvps tested were passed to the Alpha Fold 3 (AF3) web server. The Uniprot IDs for the sequences are: P10397, P55147, P55148, P55149, P55150, A0A6H2BV29, K7VZF4, K7WYB3. Multimer structures were predicted by adjusting the “copies” parameter on the server. pLDDT scores for monomer predictions and iPTM scores for multimer structures were extracted from json outputs from AF3. In addition, per atom pLDDT scores for the monomer structures were extracted and averaged by residue to yield per residue pLDDT values. The resulting CIF structure file was further processed as described below.

CIF structure files obtained through Chai-1 and AF3 predictive tools were converted to PDB files using Gemmi. For AF3, the CIF file for the model prediction with the highest pLDDT score was selected for each protein. The resulting apo PDB structures were subjected to a Rosetta relax protocol as originally described by Frenz et al.^38^ The resulting relaxed structures in PDB format were used as inputs to structure-based methods such as LigandMPNN, Rosetta cartesian_ddG, ProteinMPNN, and ProteinMPNN-ddG.

### MSA curation

ColabFold MSAs: MSAs were generated using ColabFold v1.6.1 with default settings.^33^ MSAs referred to here as ColabFold UniRef were constructed from sequences in UniRef30, whereas ColabFold MGnify MSAs were constructed from sequences in the expanded ColabFoldDB. ColabFold Combined MSAs represent the union of the two MSA outputs provided by ColabFold v1.6.1. Default MSA filtering settings were used.

DeepMSA2 MSAs: MSAs were generated using DeepMSA2 for Renilla Luciferase run in protein monomer mode. dMSA and qMSA outputs were used for Rluc.^34^

OMG MSAs: The OMG database (https://huggingface.co/datasets/tattabio/OMG) was downloaded and reformatted to allow for construction of databases searchable by MMSeqs2, BLASTp, and HMMER command line tools. mafft, hhfilter, MMSeqs2, prody, and neffy were used to curate homologs and generate final MSAs, as detailed in **Extended Methods 1**. Briefly, final OMG MSAs use deduplicated homologs for Gvps that belong to genomic scaffolds with at least 6 of the 7 necessary Gvps.

UniRef NR MSAs: UniRef50, UniRef100, and RefSeq NR databases were used for homolog mining. MMSeqs2, BLASTp, and HMMER command line tools were used to search these databases. mafft, hhfilter, mmseqs2, prody, and neffy were used to curate homologs and generate final MSAs, as detailed in **Extended Methods 2**.

Long-form MSAs resulting from homolog mining campaigns were used as input for Tranception. Hhfilter was then used to downsample these MSAs to a diverse set of 1024 members by first applying hhfilter with a range of -cov values and -diff 1024 followed by selection of the top 1024 remaining sequences. Resulting MSAs were then filtered by Neff score, stipulating only the top 10% of MSAs by Neff could be used. The MSA created with the higher -cov was used to break ties. These small MSAs were used as input for esm-msa-1b.

### Model predictions

The amino acid sequence for a protein of interest was passed to a model with or without mask tokens at internal methionine positions. Each position to be mutated was scored with the input sequence containing i) a mask token at a single position (single mask), ii) mask tokens at all internal methionine positions (full mask) or iii) no mask tokens were used (wild type). For esm-msa-1b, both single mask and full mask seed sequences were tested in the MSA input. Full mask seed sequences were not tested for esm c. Wild type sequences, without masking, were used to create inputs for gLM2. For these masking strategies, logits were extracted from each model following the embedding of the input sequence. The logits for the canonical amino acid alphabet or a model’s full vocabulary were then softmax-transformed. These probabilities were then used to calculate marginal scores for each single mutant as follows:

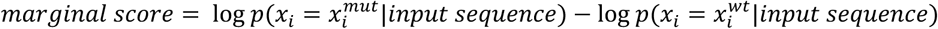

Here, the marginal score is formulated as the probability of observing the mutant amino acid token at position *i* conditioned on an input sequence using one of the three masking strategies described less the probability of observing the wild-type amino acid token at position *i* conditioned on the same input sequence.

ProGen2 scores were obtained by calculating mean log likelihood (ll_mean) scores as implemented by Nijkamp et al. using the available likelihood.py executable.^24^ The marginal scores calculated for ProGen2 deviate from our above methods. Here, the ll_mean evaluated for all canonical amino acids at each position were softmax-transformed. The log probabilities were then used to calculate marginal scores as described above. Similarly, for Tranception, the executable score_tranception_proteingym.py as implemented by Notin et al. was used.^25^ These average scores were used as wild type marginal scores. Rosetta cartesian_ddG was implemented as described by Frenz et al. using relaxed structures. Predictions derived from Rosetta cartesian_ddG were sensitive to the structure realized following the relaxation protocol. It should be noted that repeated executions of the pipeline—as implemented here—can lead to differences in predictions from Rosetta cartesian_ddG, which was implemented without a random seed. These differences can propagate into and change cross-model predictions.

For LigandMPNN and ProteinMPNN, the executable score.py as implemented by Dauparas et al. was used to calculate log probabilities followed by a subtraction step as described in the equation above to yield marginal scores.^36^ Multimer predictions for GvpN were conducted using the --symmetry_residues and/or --homo_oligomer flags. ProteinMPNN-ddG scores were obtained using the predict.py executable as described by Dutton et al.^37^ Predictions derived from structure-based methods were sensitive to the structure realized following the relaxation protocol.

Predictions obtained from each model were z-score normalized across all mutants, regardless of position. These global z-score normalized values were used for model downselection. For more information on specific model parametrizations used and implementations, please refer to the supplementary information.

### Ensembling strategies for full mutants

Two strategies were used to create full mutant candidates. 1) for each model evaluation, the highest scoring single mutant at each position was selected and combined to create a full mutant candidate. 2) the z-score normalized predictions for evaluations in a downselected set of model predictions were subjected to a few cross-model ensembling methods where:

i. The ranks of single mutants from 1-20 at each position were aggregated across all model evaluations in the downselected set. The single mutants at each position with highest aggregate score were combined to create a full mutant. This full mutant is referred to as Rank Order Position
ii. The ranks of single mutants from 1-M, where M is the number of single mutant predictions conducted for a protein, were aggregated across all model evaluations in the downselected set. The single mutants with the highest aggregate score at each position were used to create a full mutant. This full mutant is referred to as Rank Order Global.
iii. The single mutants at each position with the highest mean value based on the normalized scores from the downselected models were combined to create a full mutant, referred to as Mean.
iv. At each position, the single mutant with the highest uncertainty-adjusted score, calculated from the normalized predictions of the downselected models, was selected and combined into a full mutant. Two scoring strategies were evaluated: UCB (CI), which incorporated the upper margin of a 95% confidence interval, and UCB (Bandit), which incorporated three standard deviations as the uncertainty term.
v. A similar approach is used to calculated full mutants using Lower Confidence Bound, with uncertainties estimated as described in iv.

### Ensemble selection

Models were selected to create a balanced set of model evaluations for cross-model ensembling and mutant prediction. To arrive at a balanced set, we included:

i. 1-2 sets of MLM evaluations
ii. 2 sets of AR evaluations
iii. 2 AR + MSA evaluations using different MSAs
iv. 2 MSA-based evaluations using different MSAs of 1024 sequences each
v. 2 structure-based evaluations
vi. Rosetta cartesian_ddG evaluations

gLM2 was not considered for Rluc as the protein is considered active without the aid of other nearby genes in the native genome. To identify outlier model evaluations to exclude, pairwise Jaccard overlaps were calculated for all pairs of evaluations using the lowest scoring 50% of variants. Mean overlap scores for each evaluation were then calculated. Evaluations with outlying scores were considered for removal from further ensembling. Model diversity on the task was assessed by calculating pairwise Spearman rank and Jaccard overlap on the highest-scoring 25% of variants. Models with similar inductive biases or architectures that also exhibited high redundancy on these scores were deduplicated.

Code related to the MuteMe pipeline as well as demo notebooks are provided at https://github.com/shapiro-lab/MuteMe.

### Construction of luciferase variants

The wild-type Renilla Luciferase nucleotide sequence was obtained by inputting the Rluc amino acid sequence (Uniprot: P27652) into the *Homo sapiens* codon optimization tool from TWIST Biosciences. Luciferase variants were constructed through two sequential steps.

First, the wild type Rluc was split into eight parts, each part containing one internal methionine. The parts were PCR amplified into a chloramphenicol domestication backbone. The backbone used for domestication of individual Rluc parts was amplified from the Domestication Vector described by Fonseca et al.^65^ T7 primer binding sites, as described by Long et al.,^41^ were subsequently added to these vectors on either side of the BsaI restriction sites using PCR and Gibson Assembly methods.^66^ BsaI overhangs were chosen for high efficiency ligation as described by Potapov et al.^42^ Each part was subjected to site-directed mutagenesis followed by circularization using KLD to mutate the internal methionines to one of the 19 canonical amino acids. In total, 160 Rluc part plasmids were constructed and maintained in NEB Stable Competent *E. coli.* These parts were subjected to sequencing and variant calling following the protocol described by Long et al. with the variant calling executable parameterized with a threshold parameter of 0.3 and min_depth of 100 to confirm sequence fidelity. Multiple sequence alignments were further manually inspected in Geneious Prime to confirm fidelity.

Second, the mutant Rluc parts were ligated together using Golden Gate assembly with BsaI restriction sites. The parts were assembled into a “2-ORF” backbone with a CMV promoter upstream and a msfGFP[r5M] and IRES-mCherry downstream. These were subjected to an additional round of sequencing to confirm the fidelity of final variant sequences using similar sequencing strategies described above.

### DNA purification

For luciferase variants, plasmid DNA was purified using the Promega Pure-Yield Plasmid Maxiprep System (Promega # A2392). DNA concentrations of plasmid stocks were adjusted to either 50 ng/µL or 90 ng/µL using a Nanodrop spectrophotometer (Thermo Scientific).

For Gvp variants screened in a 2-ORF backbone, plasmid DNA was synthesized by TWIST Biosciences and resuspended in sterile water at approximately 90 ng/µL. For monocistronic plasmid tuning experiments, gas vesicle genes were cloned into individual CMV-sport vector backbones. Plasmids were purified using the Pure-Yield Maxiprep System (Promega #A2392). Plasmids were maintained in sterile water. The plasmids were sequence-confirmed using Oxford Nanopore. Plasmids had little to no dimer products. AF plasmids were maintained at 55 ng/µL and GvpA plasmids were maintained at 100 ng/µL. Puc19 plasmid was used to pad DNA amounts up to a limit of 100 ng/transfection mixture.

### Cell culture and transfection

HEK293T cells (American Type Culture Collection (ATCC), CRL-3216 were cultured in 96-well tissue culture plates with optical bottoms (Cellvis #NC1648269) or standard 96-well tissue culture plates at 37 °C and 5% CO2 in a humidified incubator in 0.075 mL of DMEM (Corning, 10-013-CV) with 10% FBS (Gibco) and 1X penicillin–streptomycin until about 80% confluency before transfection with plasmid DNA.

Transient transfection mixtures for 96-well reactions were created by mixing 100 ng of plasmid with polyethyleneimine (PEI-MAX, linear 40 kD #24765-2, Polysciences) at 4.12 μg of polyethyleneimine per microgram of DNA in 150 mM NaCl. Transfection mixtures were incubated for 12 minutes at room temperature and added dropwise to cell culture. Media was changed after 12–16 hours and daily thereafter.

### Flow cytometry assay and quantification

The cell fractions not used for luminescence or ultrasound contrast assays were subjected to flow cytometry using a Cytoflex S cytometer (Beckman Coulter). Single-color controls were also screened to allow for compensation of fluorescent spillover emissions between mCherry and msfGFP[r5M] channels. Samples were size- and doublet-discriminated. A puc19 non-fluorescent control was used to set gates for fluorescence positivity.

The following gating techniques were used for quantification. mCherry-positive cells were first selected. The mean of msfGFP[r5M] fluorescence from single cells was then calculated for each sample. These values were then further normalized by those for the corresponding wild-type Rluc or Gvp control. Single-color controls and example flow cytometry plots for data in **Figure 4E** are provided in **Figure S34**.

### Luciferase assay and quantification

At 72 hours following transfection, the media was removed. Cells were incubated with 50 µL TrypLE Express (Gibco #2604039) for 12 minutes. Cells were then resuspended with an additional 100 µL of FluoroBrite DMEM (ThermoFisher #A1896701).

Conditions were tested in triplicate. Five wild-type controls were tested in each plate—one at each corner and one in the middle—to control for plate-to-plate variation. 50 µL of the dissociated cells were assayed following the Renilla-Glo Luciferase Assay System (Promega #E2710) protocol. Briefly, reconstituted coelenterazine-h reagent was added to each well of cells in a 1:1 volume ratio. Cells were mixed by gentle tapping and incubated for 10 minutes at room temperature. A Tecan Spark plate reader was then used to acquire luminescence emissions between 460 nm and 500 nm. The mean luminescence values reported in the figure were first normalized to the mean of the wild-type plate controls to account for plate-to-plate variability. Assay was conducted at RT.

The luciferase assay was conducted similarly for validation experiments in **Figures 3B-C**. Assay plates were centrifuged at 500 RCF for 1 minute in a swinging bucket centrifuge to ensure no droplets remained on the edges of the well. 50 µL reconstituted substrate (2x concentrated) was then added to 50 µL cells. The assay plate was then mixed with a 1.5 amplitude double-orbital shake for 12 seconds inside a Tecan Spark. The first measurement was taken approximately 20 s after substrate addition. Readings were captured continuously. After 60 minutes, an additional 50 µL of reconstituted substrate (3x concentrated) was added to the wells. The assay plate was then mixed with a 1.5 amplitude double-orbital shake for 12 seconds. Readings were captured continuously thereafter for one hour. Assay was conducted at RT.

### Model performance quantification for Rluc

Single mutants not assayed were excluded in the calculations for the following statistics. A dead variant with the mutation E144Y was used to establish the noise floor for the luminescence assay.^44^ Variants considered dead by the assay had luminescence measurements below a threshold = mean + 3 standard deviations, which was calculated using all E144Y samples measured across the assay. Recall values were calculated as below:

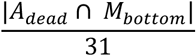

where A_dead_ is the set of 31 dead mutants as determined by the assay and M_bottom_ is a set of the 31 lowest scoring single mutants for a given model. Spearman rank correlation was calculated by comparing the activities of the alive variants as determined by the assay with the corresponding predicted scores from each model.

### Ultrasound assay and quantification

Mutant variants were cloned into the same two-ORF backbone used for the Rluc mutants and synthesized by Twist Bioscience. Plasmid mixtures were prepared using an Echo 525 liquid handler and transfected as described above. Each mixture contained 0.83 fmol of every monocistronic wild-type AF plasmid except the wild-type counterpart of the mutant being tested. The amount of mutant plasmid varied: 6.67 fmol for GvpF or GvpJ, 3.33 fmol for GvpG or GvpN, and 1.67 fmol for GvpK or GvpW. The monocistronic plasmid encoding GvpA was included at 10 fmol. To test if top-performing mutants worked together, the mutant genes housed on 2-ORF screening vectors were mixed as follows: 3.33 fmol of GvpG and GvpJ mutants, 1.67 fmol of GvpK, GvpN, and GvpW mutants, and 0.83 fmol of the wild-type GvpF monocistronic plasmid. GvpA was included at 10 fmol. Puc19 was used to pad all transfection mixtures to 100 ng per reaction.

0.75% (w/v) low melt agarose in PBS and 2% (w/v) agarose were prepared and degassed overnight in 42 °C and 70 °C incubators respectively. The 2% solution was used to create 96-well, acoustically transparent phantoms, as described by Hurt et al.^67^ Cells were harvested 72 hours post-transfection for ultrasound imaging. Media was aspirated off the cells. 50 µL of TryPLE Express (Gibco #2604039) was added. Cells were incubated at 37°C for 12 mins to ensure sufficient detachment. 150 µL of Phosphate Buffered Saline (PBS) (Cytvia, #SH30256.01) supplemented with 5% FBS (Gibco) was then mixed into the cells. 20 µL of the cell solution was set aside for fluorescence assays. 180 µL of the resuspended cell solution was transferred to a PCR plate and spun down at 300 RCF for 6 mins. The supernatant was then separated from the cells. Cells were resuspended in 35 µL of 0.75% low melt solution and mixed to ensure homogeneity. 30 µL of cells was then loaded into each well of the phantom plate.

Loaded phantoms were submerged in PBS. Ultrasound acquisition techniques were conducted with a Verasonics Vantage system with a linear array probe (General Electric, GE 6-24D). Cross-propagating wave amplitude modulation (xAM), as described by Maresca et al.,^58^ was implemented to acquire three frames for each voltage supplied across a voltage ramp. An aperture of 35 elements was used for all transmits while all elements were used for the receive aperture. Voltages from 2 V to 30 V in increments of 2 V were captured. Each frame was composed of 10 accumulations. A 30 V parabolic Bmode waveform was used to collapse all gas vesicles following the ramp. A Bmode frame was then captured at 2 V as a proxy measurement of cell density. The probe was maintained at 3.5 mm from the surface of the phantom.

Every 96-well phantom exposed to ultrasound contained biological triplicates or quadruplicates of conditions to be assayed. xAM was quantified by taking the average xAM signal of approximately 200 pixels within our sample well for every frame in the xAM ramp. Regions of Interest (ROIs) containing these pixels were consistently drawn about a 5 mm depth. AUC was calculated for each xAM voltage ramp using trapezoidal summation. The final Bmode frame was used to assess cell loading density in the phantom. For analyses pertaining to **Figure 4 and Figure 5** and corresponding supplementary figures, AUC values were then normalized by their corresponding final Bmode signal (AUC / Bmode). Bmode-normalized AUC measurements for each condition were then averaged across triplicates. Average measurements were then further normalized to the corresponding average measurement of the wild-type protein screened in the same 2-ORF backbone (Ultrasound Signal Relative to WT).

For monocistronic tuning experiments using Bayesian optimization methods, a control condition was included in triplicate or quadruplicate to ensure plate-to-plate and round-over-round comparability. The plate control transfection mixture contained 0.42 fmol of all wild-type GvpF, GvpG, GvpJ, GvpK, GvpN, GvpW, and GvpV with 20 fmol of GvpA, all housed on monocistronic CMV-sport vectors. Conditions with a final Bmode signal below 75 were dropped from consideration. Bmode-normalized AUC measurements for each condition were averaged across triplicates. Squared standard error of the mean (SEM^2^) and squared standard deviation (SD^2^) were captured. Average measurements were then further normalized to the corresponding average measurement of the plate control (Ultrasound Signal Relative to plate control). Uncertainty was propagated through assuming independence. Measurements and uncertainties for conditions repeated across plates or trials were combined using inverse-variance weighting, ensuring a single measurement per condition was provided to models for training.

All polycistronic circuits for GV expression were transfected at 100 ng per well.

### Bayesian optimization methods

Gaussian Processes (GP) were trained using BoTorch.^68^ Propagated uncertainty values were passed to the model. Diversely parameterized GPs were trained and evaluated at every round to determine best conditions for modeling. An input tensor X, describing the fmol quantities of each Gvp component, and an output tensor Y, composed of normalized signal and uncertainty, were used for training. A combinatorial set of untransformed and log2 transformed input and output tensors were used for training GPs utilizing an RBF, Matern(nu=0.5), Matern(nu=1.5), or Matern(nu=2.5) kernel. These parameterizations were also tested using both propagated SEM^2^ and SD^2^ uncertainties. Models were evaluated based on 5-fold cross-validation (80% train, 20% validation) and their ability to extrapolate to high signal conditions when only trained on low signal data points. Spearman rank was used for these comparisons. The model and parameterization that performed best on these tasks was trained on the full dataset and used for downstream predictive tasks.

Linear and log2 input and output transformations were evaluated when training XGBoost, XGBoost Random Forest, and Ridge regression models; however, these models did not incorporate uncertainty.^69^ A range of hyperparameter configurations was explored, including parameters controlling model complexity and regularization, to optimize cross-validation performance and improve extrapolation to out-of-sample data. For each architecture, the model achieving the best performance across both tasks was retrained on the full dataset and used for downstream predictive tasks.

### Acquisition functions

Acquisition functions and their implementation are described in **Figure S32**.^70^ Code relevant to these optimization efforts can be found at https://github.com/shapiro-lab/muteme-bayesian-optimization-monocistronic-plasmids.

### Scoring polycistronic circuits

To score polycistronic circuits using the trained GP, plasmid expression units for each protein component had to be estimated. Each construct was represented as a 5′→3′ ordered list of *n* ORFs. The expression (*E*) of the i^th^ ORF is described below.

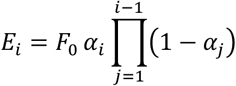

*F*_0_ is 16 fmol, the approximate quantity of polycistronic plasmid transfected. Based on values reported in the literature, each TIS codon was assigned a fixed initiation efficiency *α* ∈ [0, 1]: ACC = 0.95, GGG = 0.80, CCC = 0.60, TTC = 0.4125, and TTT = 0.225.^11,13^ As the same protein component was allowed to exist in multiple ORFs, the estimated value for a gene in peu was defined as the summed expression contributions from all ORFs containing that gene. Sequences joined by 2A peptides within a single ORF were considered to have equivalent expression levels.^16^ We assumed that monocistronic plasmids without WPRE elements were sufficient for approximating polycistronic circuits that contained them without further correction.

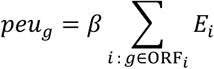

The constant 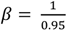 was used to account for the usage of an ACC TIS on monocistronic plasmid vectors. This value was further scaled by *κ* = 0.6 to convert from peu to the scale used for model training.

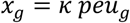

*x_g_* for each Gvp component was estimated in this manner, yielding an input vector representation for the model. The posterior mean value predicted by the trained Gaussian process given the input vector was used as the score for the circuit.

## ACKNOWLEDGEMENTS

The authors thank Dr. Yueming Long, Dr. Sabine Brinkmann-Chen, and Miki Yun for equipment and protocol training. Thank you to Dr. Rohit Nayak and Sunho Lee for ultrasound calibration. Thank you to Dr. Natasha L. George and the Caltech Hixon Writing Center for support with proofreading this manuscript. This work was supported by the Flow Cytometry and Cell Sorting Facility at the California Institute of Technology. Related research in the Shapiro laboratory is supported by the Chan Zuckerberg Initiative. M. G. S. is an investigator of the Howard Hughes Medical Institute. Some graphics were created with BioRender.com.

## AUTHOR CONTRIBUTIONS

I.D., P.R., and M.G.S. conceived the study and developed the initial strategy and hypothesis. I.D. and M.G.S prepared the manuscript. I.D. designed the screening strategies, executed the study, and analyzed all data. I.D. was the primary developer of the MuteMe package. P.R. and I.D. selected the ultimate model corpus included in the package. T.S. prepared functions for mutating ORFs. J.K. and A.P. contributed to code review and testing of the package. I.D., N.P., N.I., and A.G. constructed and validated plasmids used throughout the work and conducted cell culture. I.D. and N.I. performed luminescence experiments for luciferase variants. M.D. contributed to ultrasound acquisition scripts. I.D. and N.P. conducted fluorescence and ultrasound assays. I.D. and A.G. prepared scripts for Echo liquid handling. I.D. prepared and executed all code for Bayesian optimization activities.

## FUNDING

This work was supported by the National Institutes of Health (R01EB018975 awarded to M.G.S.).

## CONFLICTS OF INTEREST

M.G.S. is a co-founder of Merge Labs. P.R. is an employee of Merge Labs.

## LLM USAGE

LLM usage was restricted to revising content that was first produced by one or more of the listed authors.

