## Supplementary Information for "Zero-shot methionine removal enables protein expression in compact, tunable polycistronic circuits"

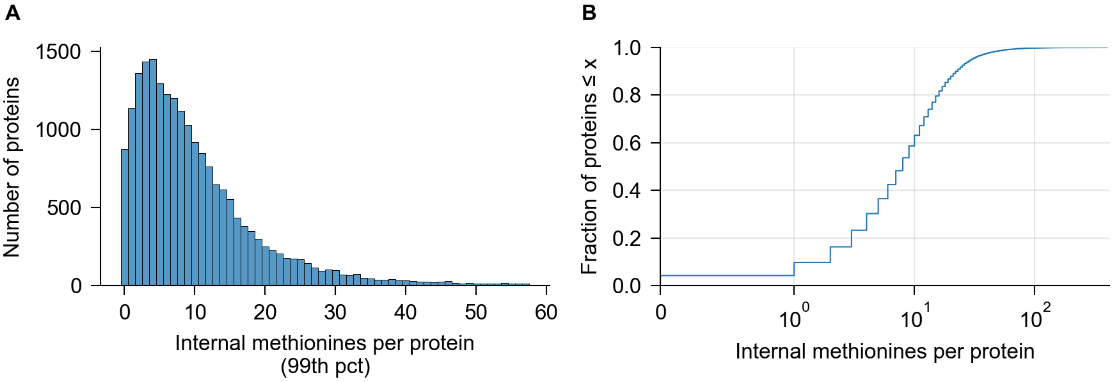


**Figure S1: iMet abundance in the human proteome.**
iMets were tallied for all proteins in the human reference proteome (UP000005640). **A**) Distribution of iMets throughout the human proteome. 198 proteins contained more than 57 iMets and are excluded in the figure as they fall above the $99^{th}$ percentile cutoff selected for visualization. **B**) Cumulative distribution function for the fraction of proteins containing at most x iMets. 95.8% of proteins in the proteome contain at least one iMet.

**MSA Statistics for Renilla Luciferase MSAs**

| | MSA ID | MSA Category | MSA Width | MSA Depth | Neff | Neff/Depth | HMMER Bitscore | HMMER E-value | Average Shannon Entropy | Average Occupancy | hhfilter cov flag |
|---|---|---|---|---|---|---|---|---|---|---|---|
| 0 | DeepMSA2 qMSA | full msa | 311 | 15116 | 10881.90 | 0.72 | 128.10 | 2.10e-41 | 2.53 | 0.72 | 0.00 |
| 1 | DeepMSA2 dMSA | full msa | 311 | 50714 | 37899.60 | 0.75 | 188.60 | 1.10e-59 | 2.35 | 0.79 | 0.00 |
| 2 | ColabFold MGnify | full msa | 311 | 3731 | 1931.61 | 0.52 | 370.80 | 2.20e-115 | 1.44 | 0.58 | 0.00 |
| 3 | ColabFold UniRef | full msa | 311 | 1910 | 1455.75 | 0.76 | 366.70 | 4.10e-114 | 1.46 | 0.78 | 0.00 |
| 4 | DeepMSA2 qMSA_2 | filter for 1024 diverse sequences | 311 | 1024 | 1011.00 | 0.99 | 166.20 | 5.30e-53 | 2.51 | 0.84 | 80.00 |
| 5 | DeepMSA2 dMSA_2 | filter for 1024 diverse sequences | 311 | 1024 | 1015.00 | 0.99 | 189.90 | 4.30e-60 | 2.39 | 0.85 | 80.00 |
| 6 | ColabFold MGnify MSA_2 | filter for 1024 diverse sequences | 311 | 1024 | 751.50 | 0.73 | 359.60 | 6.20e-112 | 1.39 | 0.90 | 80.00 |
| 7 | ColabFold UniRef MSA_2 | filter for 1024 diverse sequences | 311 | 1024 | 1011.00 | 0.99 | 358.60 | 1.30e-111 | 1.36 | 0.89 | 80.00 |
| 8 | DeepMSA2 qMSA_1 | first 1024 sequences in full msa | 311 | 1024 | 763.77 | 0.75 | 224.30 | 1.10e-70 | 2.02 | 0.76 | 0.00 |
| 9 | DeepMSA2 dMSA_1 | first 1024 sequences in full msa | 311 | 1024 | 902.75 | 0.88 | 275.10 | 4.00e-86 | 1.88 | 0.86 | 0.00 |
| 10 | ColabFold MGnify MSA_1 | first 1024 sequences in full msa | 311 | 1024 | 695.03 | 0.68 | 361.90 | 1.20e-112 | 1.33 | 0.90 | 0.00 |
| 11 | ColabFold UniRef MSA_1 | first 1024 sequences in full msa | 311 | 1024 | 893.57 | 0.87 | 362.80 | 6.40e-113 | 1.27 | 0.89 | 0.00 |

**Figure S2: Summary statistics for MSAs used to conduct zero-shot predictions for Rluc.**
MSA_1 denotes a sampling strategy that took the first 1024 sequences in a “full” MSA. MSA_2 denotes a sampling strategy that selected for high sequence diversity. HMMER Bitscores are captured by searching the seed sequence against a profile hidden Markov model (HMM) constructed for each MSA. Shannon entropy and occupancy values were averaged over all columns in the MSA.

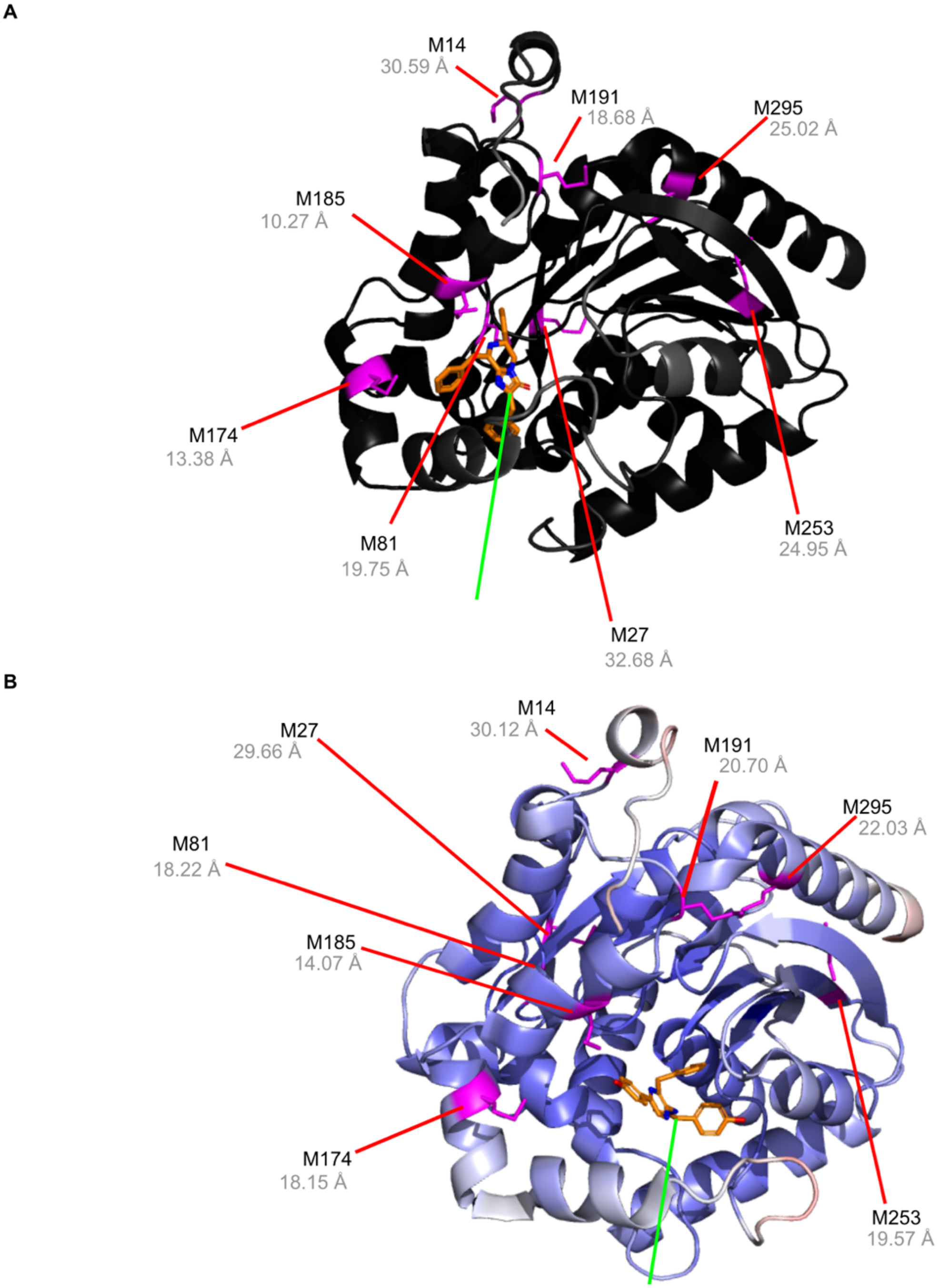



**Figure S3: Annotated Renilla Luciferase structures.**
**A**) This structure is for the wild-type Rluc sequence. It is predicted by Chai-1 with coelenterazine-h submitted as a SMILES string. The shading represents relative pLDDT confidence, with darker shading representing higher confidence. Chai-1 was also used to predict the structure with the post-catalytic product, coelenteramide (not shown). **B**) Experimental structure of an RLuc8 variant, RLuc8-W121F/E144Q (PDB: 6YN2), colored by experimental B-factor. Blue regions indicate lower B-factors and higher local order, white indicates intermediate values, and red indicates higher B-factors corresponding to greater local disorder or flexibility. The coelenteramide post-catalytic product is shown. In both panels, the green line points to the Cα of the carbonyl group of the substrate. Internal methionines are colored in purple. The distances in grey describe the distance between the Cα of the methionine residue and that of the ligand in the binding pocket. The overall root mean square deviation (RMSD) between the structures was calculated to be 1.229 Å using the Pymol align function with cycles=0. To conduct the alignment, 309 out of 311 total amino acids were considered.

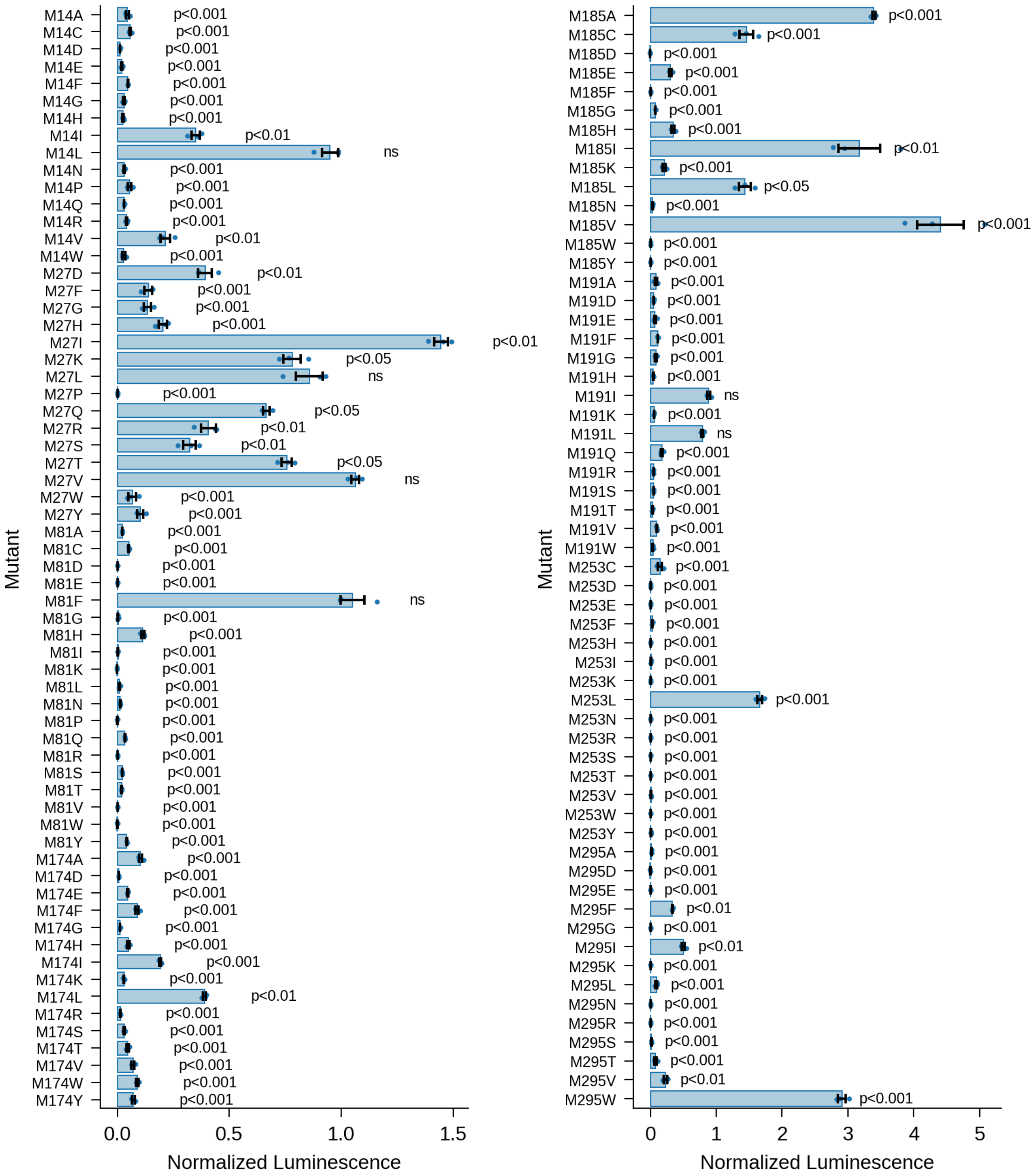


**Figure S4: Rluc luminescence data for single mutants.**
Each replicate is normalized by the mean of five wild-type replicates measured on the same 96-well plate. Error bars represent SEM. The p-values reported were calculated using two-sided, one-sample t-test comparing the normalized mutant replicate values to 1.0, corresponding to the normalized activity of the wild-type protein. No multiple-testing correction was applied.

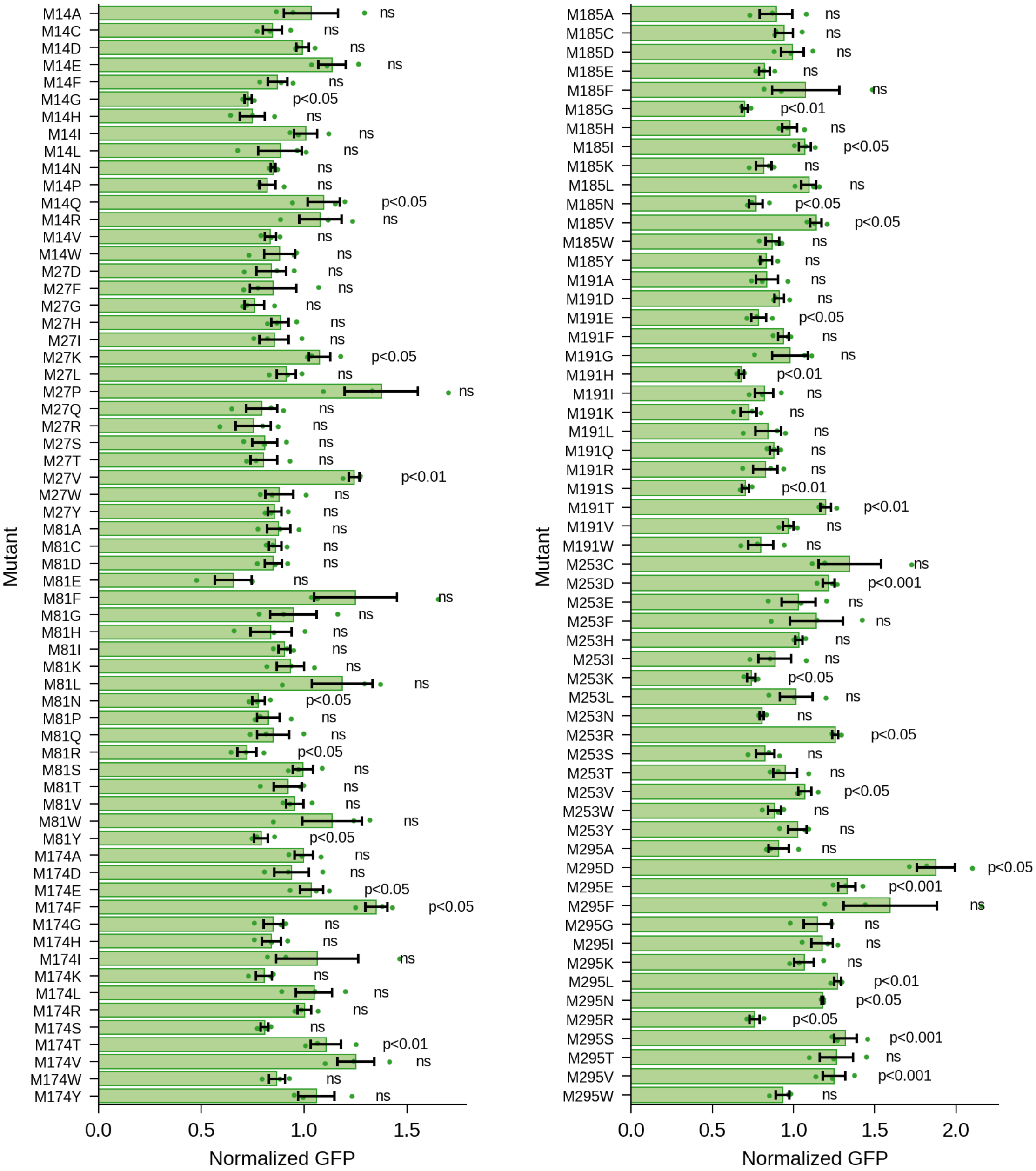


**Figure S5: Fluorescence measurements for single mutants.**
Each replicate reported is obtained using the gating strategy described in **Methods**. The replicate value is normalized by the average of five wild-type replicates measured on the same 96-well plate. Error bars represent SEM. The p-values reported were calculated using a two-sided, one-sample t-test comparing the normalized mutant replicate values to 1.0, corresponding to the normalized fluorescence as observed from the plasmid encoding the wild-type protein. No multiple-testing correction was applied.

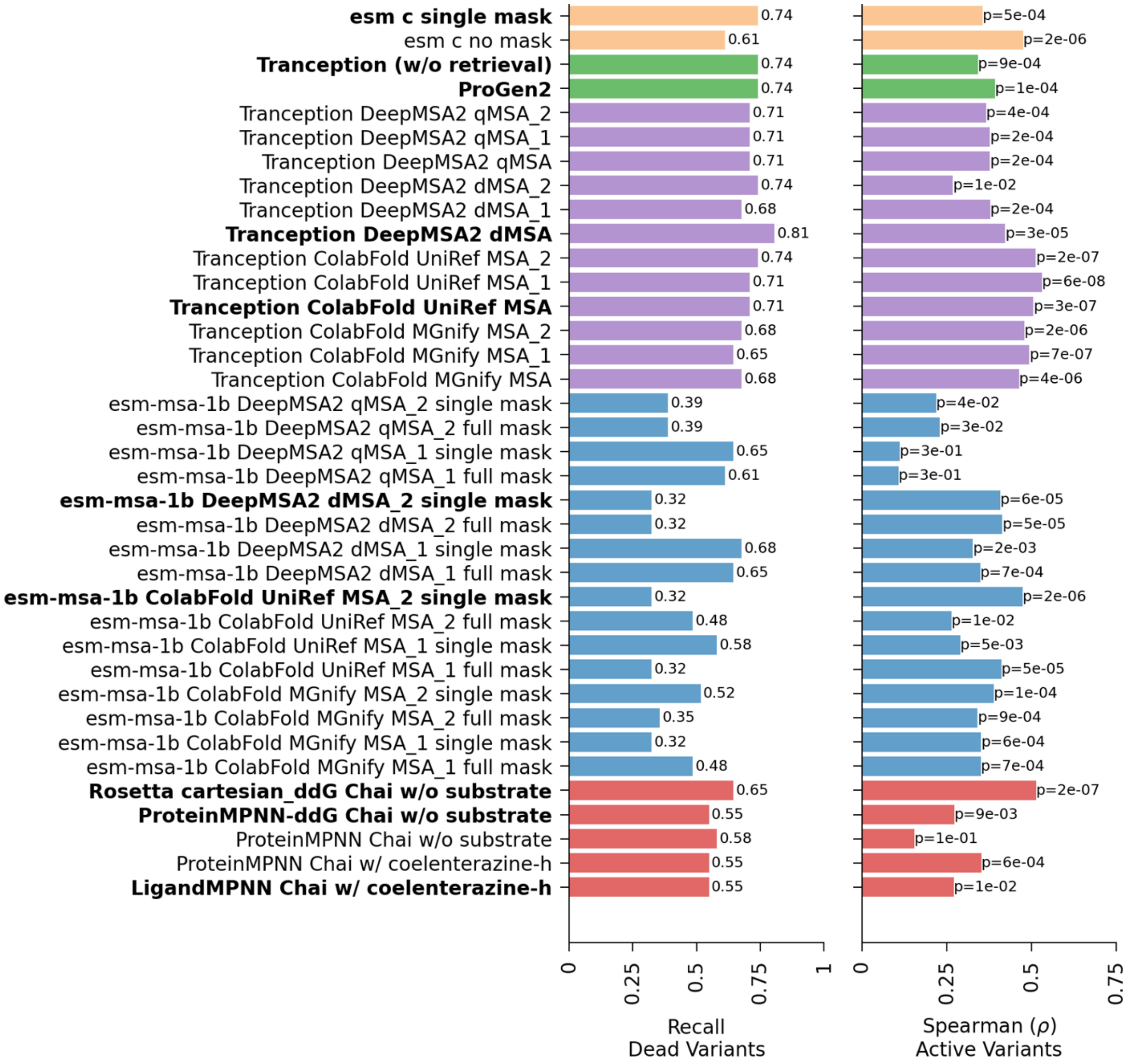



**Figure S6: Scoring model predictive power (extended set).**

**A)** Recall was evaluated on 31 dead single mutants as determined by the assay. Spearman Rank was calculated for the 91 active single mutants as determined by the assay. P-values reflect significance of the Spearman correlation coefficient. Bolded model evaluations were used for cross-model ensembling and are depicted in the main text.

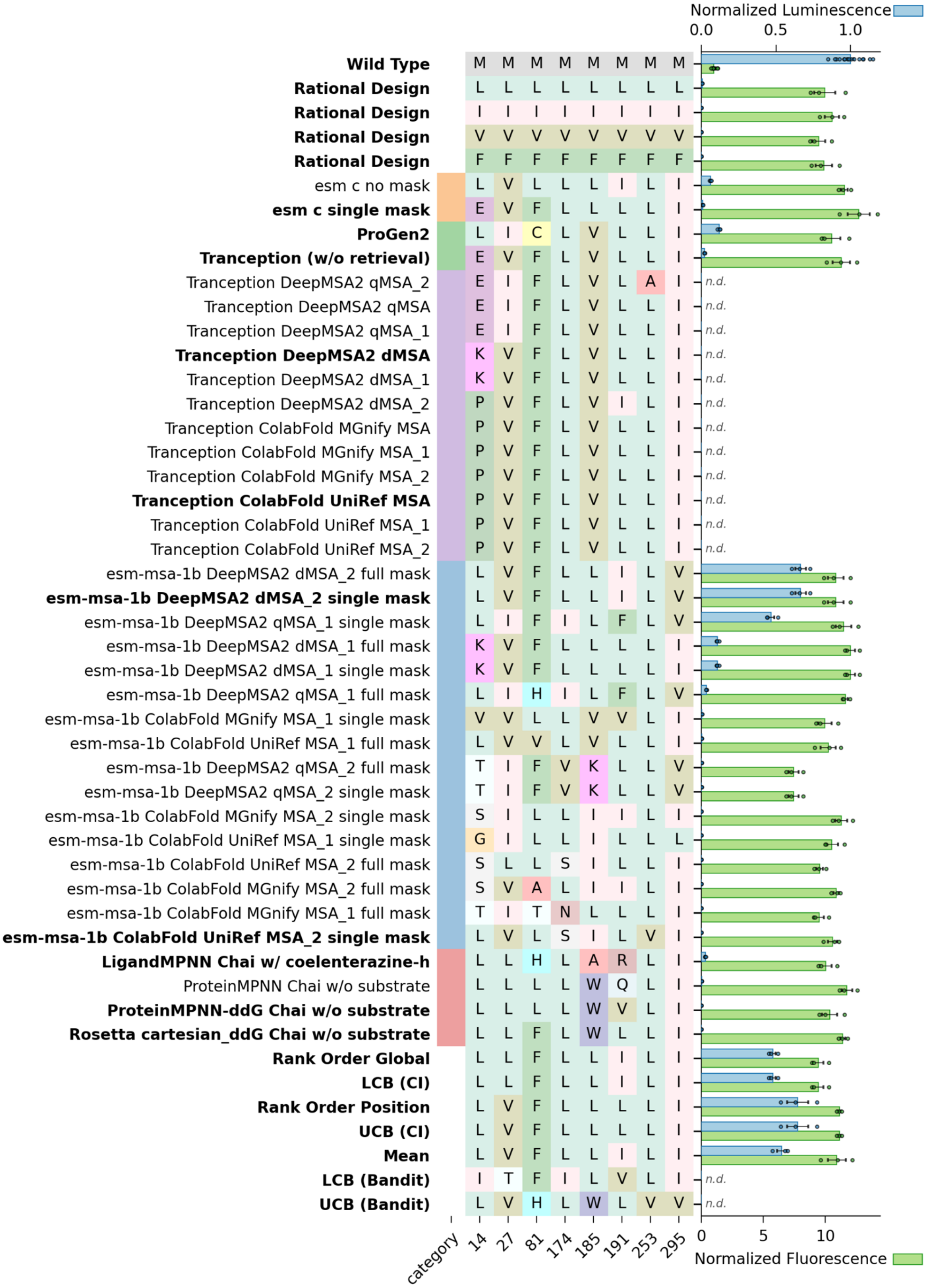

Normalized Luminescence
0.0 0.5 1.0
Wild Type M M M M M M M M
Rational Design L L L L L L L L
Rational Design I I I I I I I I
Rational Design V V V V V V V V
Rational Design F F F F F F F F
esm c no mask L V L L L I L I
esm c single mask E V F L L L L I
ProGen2 L I C L V L L I
Tranception (w/o retrieval) E V F L V L L I
Tranception DeepMSA2 qMSA_2 E I F L V L A I n.d.
Tranception DeepMSA2 qMSA E I F L V L L I n.d.
Tranception DeepMSA2 qMSA_1 E I F L V L L I n.d.
Tranception DeepMSA2 dMSA K V F L V L L I n.d.
Tranception DeepMSA2 dMSA_1 K V F L V L L I n.d.
Tranception DeepMSA2 dMSA_2 P V F L V I L I n.d.
Tranception ColabFold MGnify MSA P V F L V L L I n.d.
Tranception ColabFold MGnify MSA_1 P V F L V L L I n.d.
Tranception ColabFold MGnify MSA_2 P V F L V L L I n.d.
Tranception ColabFold UniRef MSA P V F L V L L I n.d.
Tranception ColabFold UniRef MSA_1 P V F L V L L I n.d.
Tranception ColabFold UniRef MSA_2 P V F L V L L I n.d.
esm-msa-1b DeepMSA2 dMSA_2 full mask L V F L L I L V
esm-msa-1b DeepMSA2 dMSA_2 single mask L V F L L I L V
esm-msa-1b DeepMSA2 qMSA_1 single mask L I F I L F L V
esm-msa-1b DeepMSA2 dMSA_1 full mask K V F L L L L I
esm-msa-1b DeepMSA2 dMSA_1 single mask K V F L L L L I
esm-msa-1b DeepMSA2 qMSA_1 full mask L I H I L F L V
esm-msa-1b ColabFold MGnify MSA_1 single mask V V L L V V L I
esm-msa-1b ColabFold UniRef MSA_1 full mask L V V L V L L I
esm-msa-1b DeepMSA2 qMSA_2 full mask T I F V K L L V
esm-msa-1b DeepMSA2 qMSA_2 single mask T I F V K L L V
esm-msa-1b ColabFold MGnify MSA_2 single mask S I L L I I L I
esm-msa-1b ColabFold UniRef MSA_1 single mask G I L L I L L L
esm-msa-1b ColabFold UniRef MSA_2 full mask S L L S I L L I
esm-msa-1b ColabFold MGnify MSA_2 full mask S V A L I I L I
esm-msa-1b ColabFold MGnify MSA_1 full mask T I T N L L L I
esm-msa-1b ColabFold UniRef MSA_2 single mask L V L S I L V I
LigandMPNN Chai w/ coelenterazine-h L L H L A R L I
ProteinMPNN Chai w/o substrate L L L L W Q L I
ProteinMPNN-ddG Chai w/o substrate L L L L W V L I
Rosetta cartesian_ddG Chai w/o substrate L L F L W L L I
Rank Order Global L L F L L I L I
LCB (CI) L L F L L I L I
Rank Order Position L V F L L L L I
UCB (CI) L V F L L L L I
Mean L V F L L I L I
LCB (Bandit) I T F I L V L I n.d.
UCB (Bandit) L V H L W L V V n.d.
category 14 27 81 174 185 191 253 295
0 5 10
Normalized Fluorescence

**Figure S7: All full mutants for Rluc.**
The lines in bold are in the main text and are used to generate our cross-model ensembled predictions. MSAs with an underscore are down selected to at most 1024 sequences using two methods: “_1,” the down selection procedure takes the first 1024 sequences from the original MSA or “_2” the down selection procedure takes a diverse set of sequences from the original MSA using hhfilter as described in **Methods**. Mutants that were not assayed are labeled with n.d. Some strategies predicted identical mutants.

**A**

| | Gvp | MSA Category | MSA ID | MSA Width | MSA Depth | Neff | Neff/Depth | HMMER Bitscore | HMMER Bitscore E-value | Average Shannon Entropy | Average Occupancy |
|---|---|---|---|---|---|---|---|---|---|---|---|
| 0 | gvpf | colabfold_combined | gvpf_colabfold_combined | 245 | 1375 | 921.03 | 0.67 | 311.30 | 2.60e-97 | 1.65 | 0.71 |
| 1 | gvpf | colabfold_mgnify | gvpf_colabfold_mgnify | 245 | 906 | 686.08 | 0.76 | 275.90 | 1.80e-86 | 1.65 | 0.62 |
| 2 | gvpf | colabfold_uniref | gvpf_colabfold_uniref | 245 | 488 | 311.95 | 0.64 | 338.50 | 1.30e-105 | 1.54 | 0.90 |
| 3 | gvpf | omg | gvpf_omg | 245 | 2171 | 1641.44 | 0.76 | 334.20 | 3.20e-104 | 1.93 | 0.94 |
| 4 | gvpf | uniref_nr | gvpf_uniref_nr | 245 | 4044 | 4037.00 | 1.00 | 343.60 | 4.70e-107 | 2.01 | 0.93 |
| 5 | gvpg | colabfold_combined | gvpg_colabfold_combined | 119 | 3869 | 955.89 | 0.25 | 83.70 | 4.30e-28 | 1.62 | 0.57 |
| 6 | gvpg | colabfold_mgnify | gvpg_colabfold_mgnify | 119 | 2518 | 795.25 | 0.32 | 79.10 | 1.20e-26 | 1.62 | 0.57 |
| 7 | gvpg | colabfold_uniref | gvpg_colabfold_uniref | 119 | 1462 | 358.38 | 0.25 | 88.60 | 1.30e-29 | 1.49 | 0.58 |
| 8 | gvpg | omg | gvpg_omg | 119 | 2368 | 1506.43 | 0.64 | 104.80 | 1.10e-34 | 1.89 | 0.72 |
| 9 | gvpg | uniref_nr | gvpg_uniref_nr | 119 | 1292 | 1207.14 | 0.93 | 108.90 | 5.60e-36 | 1.88 | 0.80 |
| 10 | gvpj | colabfold_combined | gvpj_colabfold_combined | 248 | 10178 | 135.41 | 0.01 | 187.80 | 5.00e-60 | 1.39 | 0.31 |
| 11 | gvpj | colabfold_mgnify | gvpj_colabfold_mgnify | 248 | 6468 | 137.56 | 0.02 | 177.90 | 5.80e-57 | 1.32 | 0.31 |
| 12 | gvpj | colabfold_uniref | gvpj_colabfold_uniref | 248 | 3766 | 29.61 | 0.01 | 200.50 | 6.60e-64 | 1.19 | 0.29 |
| 13 | gvpj | omg | gvpj_omg | 248 | 2387 | 863.92 | 0.36 | 159.90 | 2.00e-51 | 1.82 | 0.46 |
| 14 | gvpj | uniref_nr | gvpj_uniref_nr | 248 | 2528 | 2522.00 | 1.00 | 469.00 | 2.00e-145 | 2.40 | 0.79 |
| 15 | gvpk | colabfold_combined | gvpk_colabfold_combined | 155 | 7358 | 459.61 | 0.06 | 146.10 | 2.90e-47 | 1.29 | 0.43 |
| 16 | gvpk | colabfold_mgnify | gvpk_colabfold_mgnify | 155 | 4898 | 416.22 | 0.08 | 138.50 | 6.40e-45 | 1.29 | 0.43 |
| 17 | gvpk | colabfold_uniref | gvpk_colabfold_uniref | 155 | 2537 | 186.16 | 0.07 | 152.90 | 2.40e-49 | 1.23 | 0.45 |
| 18 | gvpk | omg | gvpk_omg | 155 | 1847 | 769.08 | 0.42 | 118.20 | 5.30e-39 | 1.61 | 0.64 |
| 19 | gvpk | uniref_nr | gvpk_uniref_nr | 155 | 4035 | 1581.71 | 0.39 | 149.70 | 1.00e-48 | 1.68 | 0.65 |
| 20 | gvpn | colabfold_combined | gvpn_colabfold_combined | 335 | 4234 | 690.52 | 0.16 | 404.80 | 7.10e-126 | 1.61 | 0.34 |
| 21 | gvpn | colabfold_mgnify | gvpn_colabfold_mgnify | 335 | 2616 | 417.64 | 0.16 | 390.80 | 1.50e-121 | 1.62 | 0.26 |
| 22 | gvpn | colabfold_uniref | gvpn_colabfold_uniref | 335 | 1633 | 413.24 | 0.25 | 406.70 | 1.60e-126 | 1.47 | 0.47 |
| 23 | gvpn | omg | gvpn_omg | 335 | 2639 | 2059.92 | 0.78 | 646.70 | 4.00e-199 | 1.84 | 0.91 |
| 24 | gvpn | uniref_nr | gvpn_uniref_nr | 335 | 4368 | 4321.75 | 0.99 | 594.60 | 3.20e-183 | 2.07 | 0.84 |
| 25 | gvpw | colabfold_combined | gvpw_colabfold_combined | 226 | 579 | 281.25 | 0.49 | 310.40 | 4.10e-97 | 1.59 | 0.69 |
| 26 | gvpw | colabfold_mgnify | gvpw_colabfold_mgnify | 226 | 284 | 153.29 | 0.54 | 299.10 | 1.10e-93 | 1.70 | 0.45 |
| 27 | gvpw | colabfold_uniref | gvpw_colabfold_uniref | 226 | 301 | 156.12 | 0.52 | 315.30 | 1.30e-98 | 1.41 | 0.93 |
| 28 | gvpw | omg | gvpw_omg | 226 | 2113 | 1943.48 | 0.92 | 339.50 | 6.00e-106 | 2.09 | 0.91 |
| 29 | gvpw | uniref_nr | gvpw_uniref_nr | 226 | 2385 | 2264.42 | 0.95 | 352.50 | 7.50e-110 | 2.07 | 0.90 |

**B**

| | Gvp | MSA Category | MSA ID | MSA Width | MSA Depth | Neff | Neff/Depth | HMMER Bitscore | HMMER Bitscore E-value | Average Shannon Entropy | Average Occupancy | hhfilter cov flag |
|---|---|---|---|---|---|---|---|---|---|---|---|---|
| 0 | gvpf | colabfold_combined | gvpf_colabfold_combined_cov_25_1024 | 245 | 1024 | 871.65 | 0.85 | 302.60 | 1.20e-94 | 1.66 | 0.73 | 25.00 |
| 1 | gvpf | colabfold_mgnify | gvpf_colabfold_mgnify | 245 | 906 | 686.08 | 0.76 | 275.90 | 1.80e-86 | 1.65 | 0.62 | 0.00 |
| 2 | gvpf | colabfold_uniref | gvpf_colabfold_uniref | 245 | 488 | 311.95 | 0.64 | 338.50 | 1.30e-105 | 1.54 | 0.90 | 0.00 |
| 3 | gvpf | omg | gvpf_omg_cov_50_1024 | 245 | 1024 | 1007.00 | 0.98 | 325.40 | 1.70e-101 | 2.00 | 0.93 | 50.00 |
| 4 | gvpf | uniref_nr | gvpf_uniref_nr_cov_75_1024 | 245 | 1024 | 1024.00 | 1.00 | 350.50 | 3.70e-109 | 2.13 | 0.91 | 75.00 |
| 5 | gvpg | colabfold_combined | gvpg_colabfold_combined_cov_25_1024 | 119 | 1024 | 865.94 | 0.85 | 84.60 | 2.20e-28 | 1.66 | 0.60 | 25.00 |
| 6 | gvpg | colabfold_mgnify | gvpg_colabfold_mgnify_cov_25_1024 | 119 | 1024 | 772.80 | 0.75 | 81.60 | 2.10e-27 | 1.64 | 0.60 | 25.00 |
| 7 | gvpg | colabfold_uniref | gvpg_colabfold_uniref_cov_25_1024 | 119 | 1024 | 347.71 | 0.34 | 87.60 | 2.70e-29 | 1.51 | 0.58 | 25.00 |
| 8 | gvpg | omg | gvpg_omg_cov_50_1024 | 119 | 1024 | 996.33 | 0.97 | 104.20 | 1.70e-34 | 1.94 | 0.73 | 50.00 |
| 9 | gvpg | uniref_nr | gvpg_uniref_nr_cov_50_1024 | 119 | 1024 | 1011.00 | 0.99 | 109.40 | 4.10e-36 | 1.90 | 0.80 | 50.00 |
| 10 | gvpj | colabfold_combined | gvpj_colabfold_combined_cov_25_1024 | 248 | 1024 | 206.04 | 0.20 | 177.10 | 1.00e-56 | 1.32 | 0.42 | 25.00 |
| 11 | gvpj | colabfold_mgnify | gvpj_colabfold_mgnify_cov_25_1024 | 248 | 1024 | 176.78 | 0.17 | 170.90 | 9.10e-55 | 1.24 | 0.43 | 25.00 |
| 12 | gvpj | colabfold_uniref | gvpj_colabfold_uniref_cov_25_1024 | 248 | 1024 | 37.40 | 0.04 | 192.10 | 2.80e-61 | 1.11 | 0.38 | 25.00 |
| 13 | gvpj | omg | gvpj_omg_cov_25_1024 | 248 | 1024 | 638.77 | 0.62 | 156.70 | 1.70e-50 | 1.82 | 0.47 | 25.00 |
| 14 | gvpj | uniref_nr | gvpj_uniref_nr_cov_75_1024 | 248 | 1024 | 1024.00 | 1.00 | 444.40 | 4.30e-138 | 2.46 | 0.88 | 75.00 |
| 15 | gvpk | colabfold_combined | gvpk_colabfold_combined_cov_25_1024 | 155 | 1024 | 423.28 | 0.41 | 96.70 | 2.90e-32 | 1.32 | 0.56 | 25.00 |
| 16 | gvpk | colabfold_mgnify | gvpk_colabfold_mgnify_cov_50_1024 | 155 | 1024 | 344.86 | 0.34 | 90.20 | 3.00e-30 | 1.27 | 0.60 | 50.00 |
| 17 | gvpk | colabfold_uniref | gvpk_colabfold_uniref_cov_25_1024 | 155 | 1024 | 199.37 | 0.19 | 103.10 | 2.90e-34 | 1.18 | 0.56 | 25.00 |
| 18 | gvpk | omg | gvpk_omg_cov_50_1024 | 155 | 1024 | 729.95 | 0.71 | 111.30 | 7.30e-37 | 1.70 | 0.64 | 50.00 |
| 19 | gvpk | uniref_nr | gvpk_uniref_nr_cov_50_1024 | 155 | 1024 | 912.01 | 0.89 | 202.00 | 1.40e-64 | 1.78 | 0.70 | 50.00 |
| 20 | gvpn | colabfold_combined | gvpn_colabfold_combined_cov_25_1024 | 335 | 1024 | 666.30 | 0.65 | 403.50 | 1.80e-125 | 1.51 | 0.68 | 25.00 |
| 21 | gvpn | colabfold_mgnify | gvpn_colabfold_mgnify_cov_25_1024 | 335 | 632 | 410.51 | 0.65 | 397.40 | 1.40e-123 | 1.52 | 0.57 | 25.00 |
| 22 | gvpn | colabfold_uniref | gvpn_colabfold_uniref_cov_25_1024 | 335 | 615 | 414.68 | 0.67 | 400.90 | 9.30e-125 | 1.41 | 0.76 | 25.00 |
| 23 | gvpn | omg | gvpn_omg_cov_50_1024 | 335 | 1024 | 1017.00 | 0.99 | 660.30 | 3.00e-203 | 2.06 | 0.91 | 50.00 |
| 24 | gvpn | uniref_nr | gvpn_uniref_nr_cov_75_1024 | 335 | 1024 | 1024.00 | 1.00 | 601.10 | 3.50e-185 | 2.27 | 0.84 | 75.00 |
| 25 | gvpw | colabfold_combined | gvpw_colabfold_combined | 226 | 579 | 281.25 | 0.49 | 310.40 | 4.10e-97 | 1.59 | 0.69 | 0.00 |
| 26 | gvpw | colabfold_mgnify | gvpw_colabfold_mgnify | 226 | 284 | 153.29 | 0.54 | 299.10 | 1.10e-93 | 1.70 | 0.45 | 0.00 |
| 27 | gvpw | colabfold_uniref | gvpw_colabfold_uniref | 226 | 301 | 156.12 | 0.52 | 315.30 | 1.30e-98 | 1.41 | 0.93 | 0.00 |
| 28 | gvpw | omg | gvpw_omg_cov_75_1024 | 226 | 1024 | 1023.00 | 1.00 | 338.10 | 1.70e-105 | 2.13 | 0.92 | 75.00 |
| 29 | gvpw | uniref_nr | gvpw_uniref_nr_cov_75_1024 | 226 | 1024 | 1024.00 | 1.00 | 342.10 | 1.10e-106 | 2.11 | 0.91 | 75.00 |

**Figure S8: MSA quality statistics.**
**A)** Quality statistics for full length MSAs. MSAs obtained from ColabFold are also depicted. **B**) Quality statistics for downselected MSAs. These MSAs were formatted to be used with esm-msa-1b.

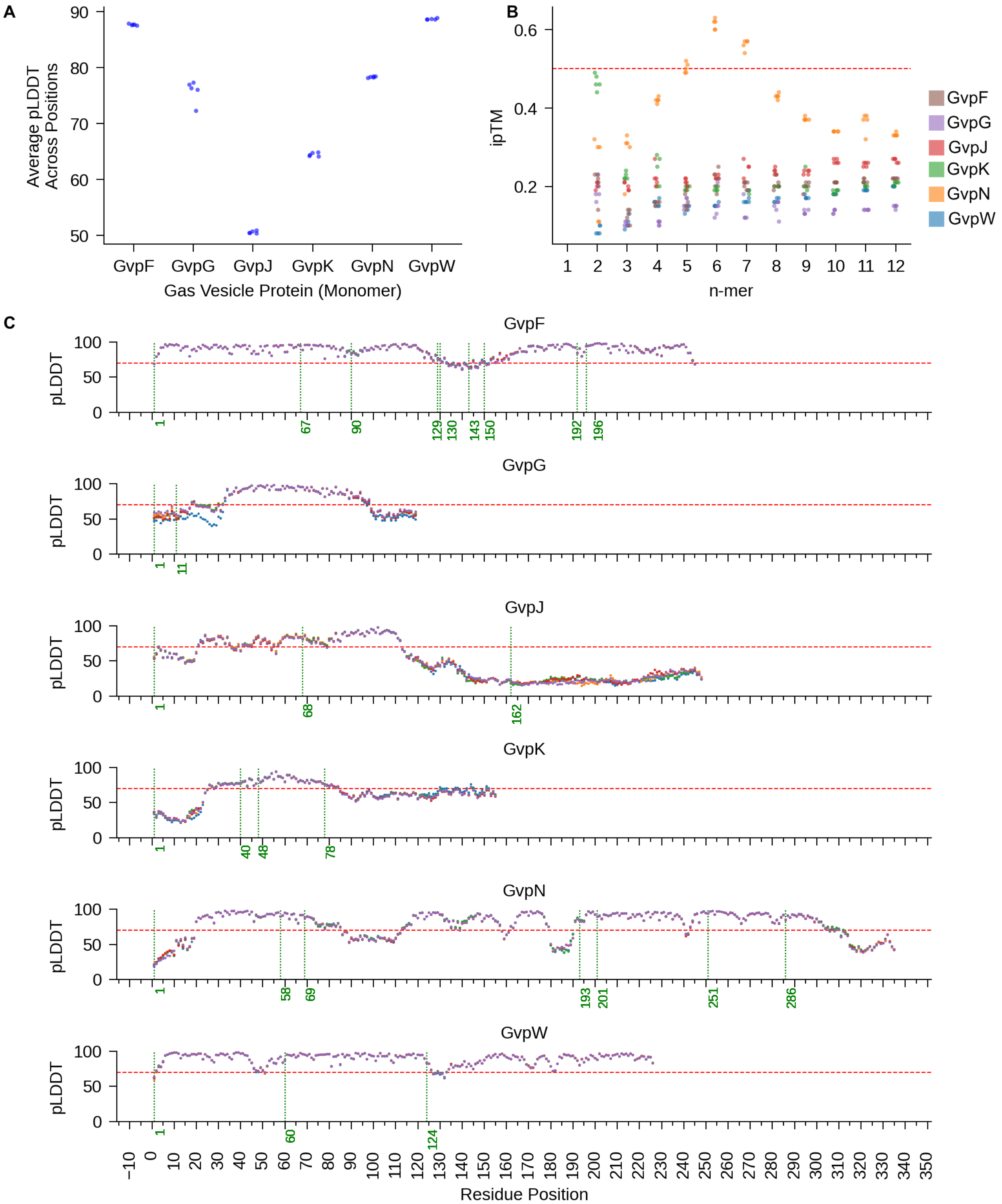



**Figure S9: AlphaFold3 structure predictions for Gvps.**

**A)** Average pLDDT for each monomer structure. Replicate points represent the multiple output structures the AF3 webserver yields in cif format. N=5. **B**) Average ipTM score for Gvps when predicted as multimers. The protein copy number was increased to yield different n-mer structures from the AF3 webserver. GvpN n-mers demonstrate increasing ipTM values up to the hexamer structure. Due to this AF3 result and previous AAA+ ATPase homologs taking on hexamer conformations, a hexamer structure was also tested in the mutation pipeline. The red line depicts a value of 0.5. Replicate measurements are obtained for each output cif structure yielded by the AF3 webserver. N=5. **C**) Per-residue pLDDT score for all Gvps. Methionine positions are labeled in green with the green dashed line. The red dashed line represents a value of 70. Calculations were conducted for all five output cif structures from the AF3 webserver. N=5.

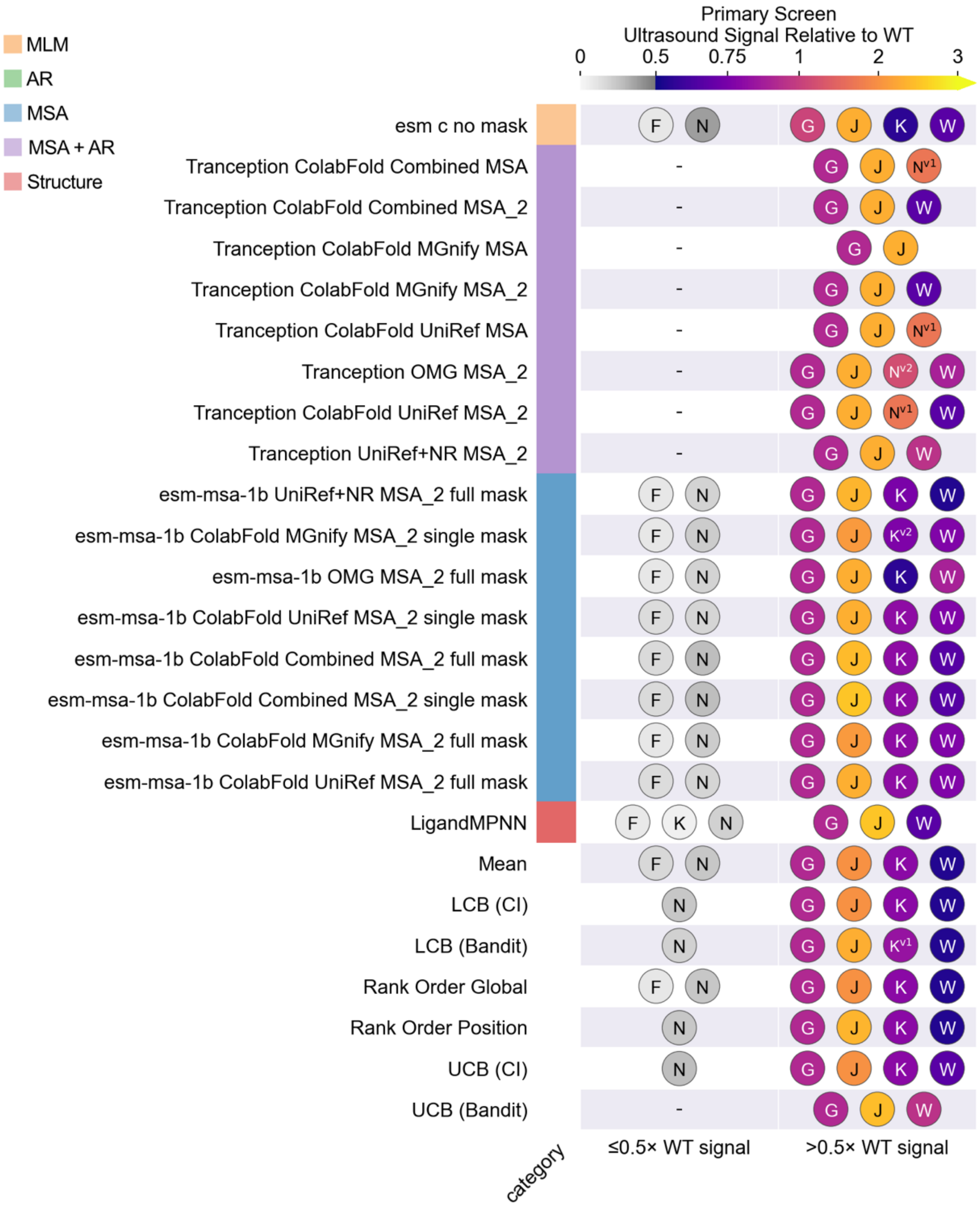



**Figure S10: Summary of performances for other models tested.**
The outcomes of mutants as predicted by other strategies are depicted. GvpF and GvpW Colabfold MSAs did not have more than 1024 sequences and predictions using these MSAs are reflected with other predictions that used MSA_2. Gvp mutants not depicted in either bin were not assayed.

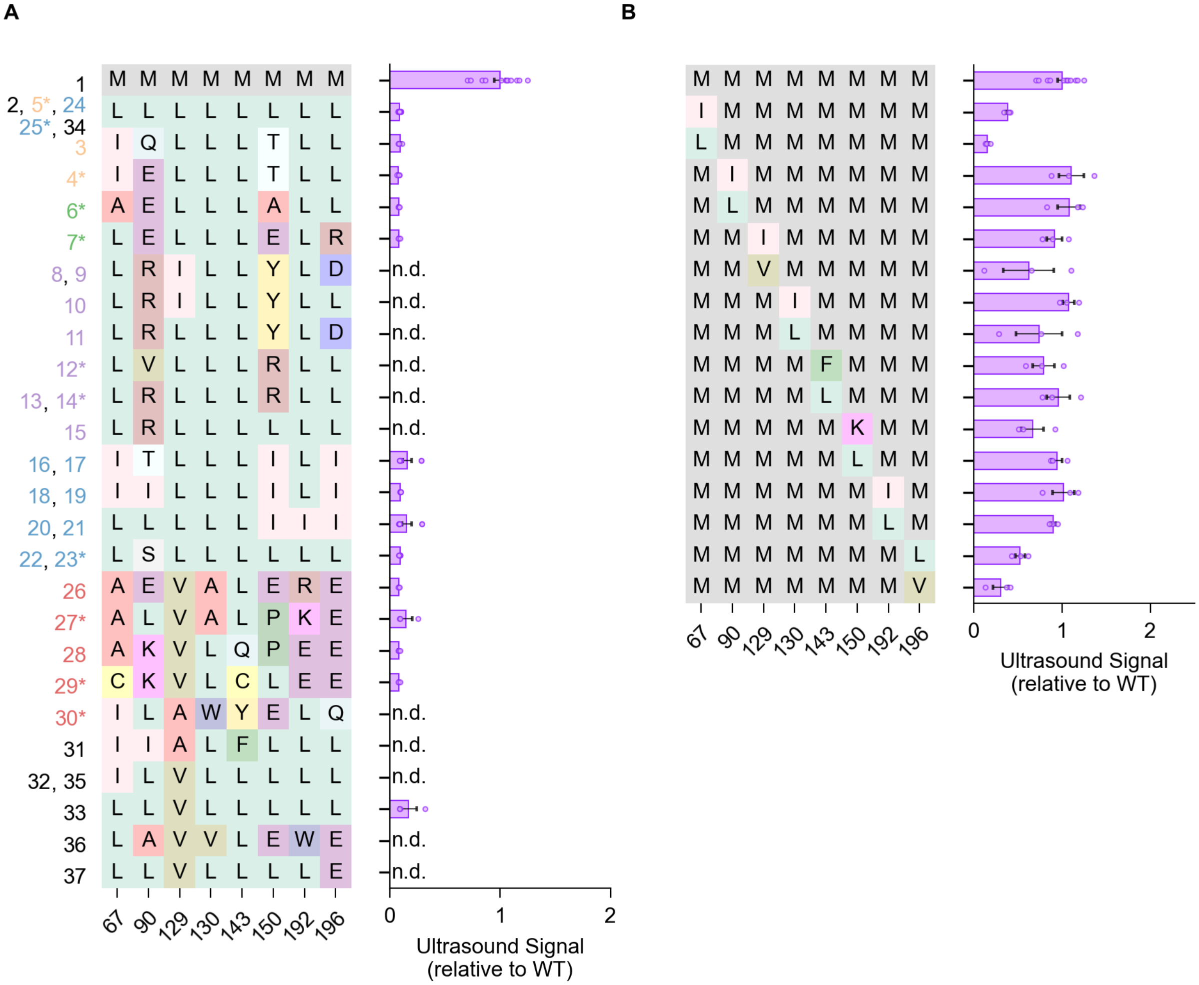


**Figure S11: GvpF mutants.**
**A**) Full-mutant predictions. Labels represent model configurations as described in the following figure. Mutations yielded no active variants. **B**) Single-mutant predictions**.** Single mutants were selected based on the mutations frequently observed among the top four single-mutant predictions from models in the ensemble set. Positions 67 and 196 appeared the most sensitive to mutation. N = 3; error bars represent SEM.

| ID | Category | Model | Inference Method | Input Type | Input Description | Used for Ensemble |
|---|---|---|---|---|---|---|
| **1** | Wild Type | Wild Type | | | | |
| **2** | Rational | Rational Design | | | | |
| **3** | MLM | ESMC 600M | WT Marginal Score | Protein Sequence | No masking | False |
| **4** | MLM | ESMC 600M | Single Mask Marginal Score | Protein Sequence | Mask single iMet position | True |
| **5** | MLM | GLM2 650M | WT Marginal Score | Protein + Nucleotide Sequence | Protein sequence with intergenic nucleotide context from Anabaena flos-aquae | True |
| **6** | AR | ProGen2 progen2-base | Mean Log-likelihood | Protein Sequence | | True |
| **7** | AR | Tranception Large | No Retrieval | Protein Sequence | | True |
| **8** | MSA + AR | Tranception Large | With Retrieval (0.6) | Protein Sequence, MSA | MSA: colabfold_combined Full MSA | False |
| **9** | MSA + AR | Tranception Large | With Retrieval (0.6) | Protein Sequence, MSA | MSA: colabfold_combined_cov_25_1024 Small MSA, 1024 sequences | False |
| **10** | MSA + AR | Tranception Large | With Retrieval (0.6) | Protein Sequence, MSA | MSA: colabfold_mgnify Full MSA | False |
| **11** | MSA + AR | Tranception Large | With Retrieval (0.6) | Protein Sequence, MSA | MSA: colabfold_uniref Full MSA | False |
| **12** | MSA + AR | Tranception Large | With Retrieval (0.6) | Protein Sequence, MSA | MSA: omg Full MSA | True |
| **13** | MSA + AR | Tranception Large | With Retrieval (0.6) | Protein Sequence, MSA | MSA: omg_cov_50_1024 Small MSA, 1024 sequences | False |
| **14** | MSA + AR | Tranception Large | With Retrieval (0.6) | Protein Sequence, MSA | MSA: uniref_nr Full MSA | True |
| **15** | MSA + AR | Tranception Large | With Retrieval (0.6) | Protein Sequence, MSA | MSA: uniref_nr_cov_75_1024 Small MSA, 1024 sequences | False |
| **16** | MSA | ESM-MSA1b t12_100M_UR50S | Full Mask Marginal Score | MSA | MSA with colabfold_combined_cov_25_1024 sequences | False |
| **17** | MSA | ESM-MSA1b t12_100M_UR50S | Single Mask Marginal Score | MSA | MSA with colabfold_combined_cov_25_1024 sequences | False |
| **18** | MSA | ESM-MSA1b t12_100M_UR50S | Full Mask Marginal Score | MSA | MSA with colabfold_mgnify sequences | False |
| **19** | MSA | ESM-MSA1b t12_100M_UR50S | Single Mask Marginal Score | MSA | MSA with colabfold_mgnify sequences | False |
| **20** | MSA | ESM-MSA1b t12_100M_UR50S | Full Mask Marginal Score | MSA | MSA with colabfold_uniref sequences | False |
| **21** | MSA | ESM-MSA1b t12_100M_UR50S | Single Mask Marginal Score | MSA | MSA with colabfold_uniref sequences | False |
| **22** | MSA | ESM-MSA1b t12_100M_UR50S | Full Mask Marginal Score | MSA | MSA with omg_cov_50_1024 sequences | False |
| **23** | MSA | ESM-MSA1b t12_100M_UR50S | Single Mask Marginal Score | MSA | MSA with omg_cov_50_1024 sequences | True |
| **24** | MSA | ESM-MSA1b t12_100M_UR50S | Full Mask Marginal Score | MSA | MSA with uniref_nr_cov_75_1024 sequences | False |
| **25** | MSA | ESM-MSA1b t12_100M_UR50S | Single Mask Marginal Score | MSA | MSA with uniref_nr_cov_75_1024 sequences | True |
| **26** | Structure | LigandMPNN v_32_020_25 | Single AA Score w/ Sequence Info | Protein Structure | Relaxed AF3 PDB: monomer fold | False |
| **27** | Structure | ProteinMPNN v_48_020 | Single AA Score w/ Sequence Info | Protein Structure | Relaxed AF3 PDB: monomer fold | True |
| **28** | Structure | ProteinMPNN v_48_020 | Logit Difference Score from ProteinMPNN-ddG | Protein Structure | Relaxed AF3 PDB: monomer fold | False |
| **29** | Structure | ProteinMPNN-ddG | ddG Correction on v_48_020 ProteinMPNN | Protein Structure | Relaxed AF3 PDB: monomer fold | True |
| **30** | Structure | Rosetta_cartesian_ddG | See Frenz et al. 2020 | Protein Structure | Relaxed AF3 PDB: monomer fold | True |
| **31** | Ensembled | LCB (Bandit) | Selects mutant at each position with max(mean of normalized model scores - 3*SD) | | | |
| **32** | Ensembled | LCB (CI) | Selects mutant at each position with max(mean of normalized model scores - 95% CI) | | | |
| **33** | Ensembled | Mean | Selects mutant at each position with max(mean of normalized model scores) | | | |
| **34** | Ensembled | Rank Order Global | Sums rank order score of mutants on a global basis (1-20*number of positions) from each model in ensemble. Takes top mutant at each position. | | | |
| **35** | Ensembled | Rank Order Position | Sums rank order score of mutants on a position basis (1-20) from each model in ensemble. Takes top mutant at each position. | | | |
| **36** | Ensembled | UCB (Bandit) | Selects mutant at each position with max(mean of normalized model scores + 3*SD) | | | |
| **37** | Ensembled | UCB (CI) | Selects mutant at each position with max(mean of normalized model scores + 95% CI) | | | |

**Figure S12: GvpF model evaluations and parameters.**
The model evaluations in this figure are paired with the full mutant outcomes observed in the prior figure.

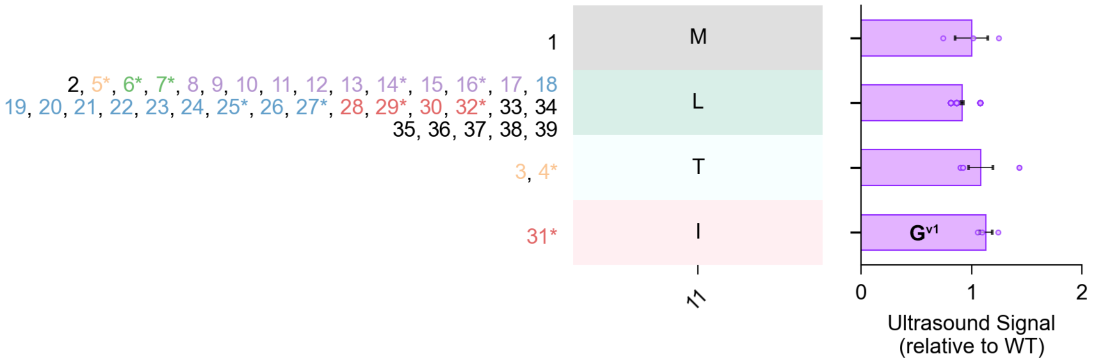


**Figure S13: GvpG mutants.**
Labels represent model configurations as described in the following figure. Most models predicted leucine as a suitable choice for methionine replacement. N = 3; error bars represent SEM.

| ID | Category | Model | Inference Method | Input Type | Input Description | Used for Ensemble |
|---|---|---|---|---|---|---|
| **1** | Wild Type | Wild Type | | | | |
| **2** | Rational | Rational Design | | | | |
| **3** | MLM | ESMC 600M | WT Marginal Score | Protein Sequence | No masking | False |
| **4** | MLM | ESMC 600M | Single Mask Marginal Score | Protein Sequence | Mask single iMet position | True |
| **5** | MLM | GLM2 650M | WT Marginal Score | Protein + Nucleotide Sequence | Protein sequence with intergenic nucleotide context from Anabaena flos-aquae | True |
| **6** | AR | ProGen2 progen2-base | Mean Log-likelihood | Protein Sequence | | True |
| **7** | AR | Tranception Large | No Retrieval | Protein Sequence | | True |
| **8** | MSA + AR | Tranception Large | With Retrieval (0.6) | Protein Sequence, MSA | MSA: colabfold_combined Full MSA | False |
| **9** | MSA + AR | Tranception Large | With Retrieval (0.6) | Protein Sequence, MSA | MSA: colabfold_combined_cov_25_1024 Small MSA, 1024 sequences | False |
| **10** | MSA + AR | Tranception Large | With Retrieval (0.6) | Protein Sequence, MSA | MSA: colabfold_mgnify Full MSA | False |
| **11** | MSA + AR | Tranception Large | With Retrieval (0.6) | Protein Sequence, MSA | MSA: colabfold_mgnify_cov_25_1024 Small MSA, 1024 sequences | False |
| **12** | MSA + AR | Tranception Large | With Retrieval (0.6) | Protein Sequence, MSA | MSA: colabfold_uniref Full MSA | False |
| **13** | MSA + AR | Tranception Large | With Retrieval (0.6) | Protein Sequence, MSA | MSA: colabfold_uniref_cov_25_1024 Small MSA, 1024 sequences | False |
| **14** | MSA + AR | Tranception Large | With Retrieval (0.6) | Protein Sequence, MSA | MSA: omg Full MSA | True |
| **15** | MSA + AR | Tranception Large | With Retrieval (0.6) | Protein Sequence, MSA | MSA: omg_cov_50_1024 Small MSA, 1024 sequences | False |
| **16** | MSA + AR | Tranception Large | With Retrieval (0.6) | Protein Sequence, MSA | MSA: uniref_nr Full MSA | True |
| **17** | MSA + AR | Tranception Large | With Retrieval (0.6) | Protein Sequence, MSA | MSA: uniref_nr_cov_50_1024 Small MSA, 1024 sequences | False |
| **18** | MSA | ESM-MSA1b t12_100M_UR50S | Full Mask Marginal Score | MSA | MSA with colabfold_combined_cov_25_1024 sequences | False |
| **19** | MSA | ESM-MSA1b t12_100M_UR50S | Single Mask Marginal Score | MSA | MSA with colabfold_combined_cov_25_1024 sequences | False |
| **20** | MSA | ESM-MSA1b t12_100M_UR50S | Full Mask Marginal Score | MSA | MSA with colabfold_mgnify_cov_25_1024 sequences | False |
| **21** | MSA | ESM-MSA1b t12_100M_UR50S | Single Mask Marginal Score | MSA | MSA with colabfold_mgnify_cov_25_1024 sequences | False |
| **22** | MSA | ESM-MSA1b t12_100M_UR50S | Full Mask Marginal Score | MSA | MSA with colabfold_uniref_cov_25_1024 sequences | False |
| **23** | MSA | ESM-MSA1b t12_100M_UR50S | Single Mask Marginal Score | MSA | MSA with colabfold_uniref_cov_25_1024 sequences | False |
| **24** | MSA | ESM-MSA1b t12_100M_UR50S | Full Mask Marginal Score | MSA | MSA with omg_cov_50_1024 sequences | False |
| **25** | MSA | ESM-MSA1b t12_100M_UR50S | Single Mask Marginal Score | MSA | MSA with omg_cov_50_1024 sequences | True |
| **26** | MSA | ESM-MSA1b t12_100M_UR50S | Full Mask Marginal Score | MSA | MSA with uniref_nr_cov_50_1024 sequences | False |
| **27** | MSA | ESM-MSA1b t12_100M_UR50S | Single Mask Marginal Score | MSA | MSA with uniref_nr_cov_50_1024 sequences | True |
| **28** | Structure | LigandMPNN v_32_020_25 | Single AA Score w/ Sequence Info | Protein Structure | Relaxed AF3 PDB: monomer fold | False |
| **29** | Structure | ProteinMPNN v_48_020 | Single AA Score w/ Sequence Info | Protein Structure | Relaxed AF3 PDB: monomer fold | True |
| **30** | Structure | ProteinMPNN v_48_020 | Logit Difference Score from ProteinMPNN-ddG | Protein Structure | Relaxed AF3 PDB: monomer fold | False |
| **31** | Structure | ProteinMPNN-ddG | ddG Correction on v_48_020 ProteinMPNN | Protein Structure | Relaxed AF3 PDB: monomer fold | True |
| **32** | Structure | Rosetta_cartesian_ddG | See Frenz et al. 2020 | Protein Structure | Relaxed AF3 PDB: monomer fold | True |
| **33** | Ensembled | LCB (Bandit) | Selects mutant at each position with max(mean of normalized model scores - 3*SD) | | | |
| **34** | Ensembled | LCB (CI) | Selects mutant at each position with max(mean of normalized model scores - 95% CI) | | | |
| **35** | Ensembled | Mean | Selects mutant at each position with max(mean of normalized model scores) | | | |
| **36** | Ensembled | Rank Order Global | Sums rank order score of mutants on a global basis (1-20*number of positions) from each model in ensemble. Takes top mutant at each position. | | | |
| **37** | Ensembled | Rank Order Position | Sums rank order score of mutants on a position basis (1-20) from each model in ensemble. Takes top mutant at each position. | | | |
| **38** | Ensembled | UCB (Bandit) | Selects mutant at each position with max(mean of normalized model scores + 3*SD) | | | |
| **39** | Ensembled | UCB (CI) | Selects mutant at each position with max(mean of normalized model scores + 95% CI) | | | |

**Figure S14: GvpG model evaluations and parameters.**
The model evaluations in this figure are paired with the full mutant outcomes observed in the prior figure.

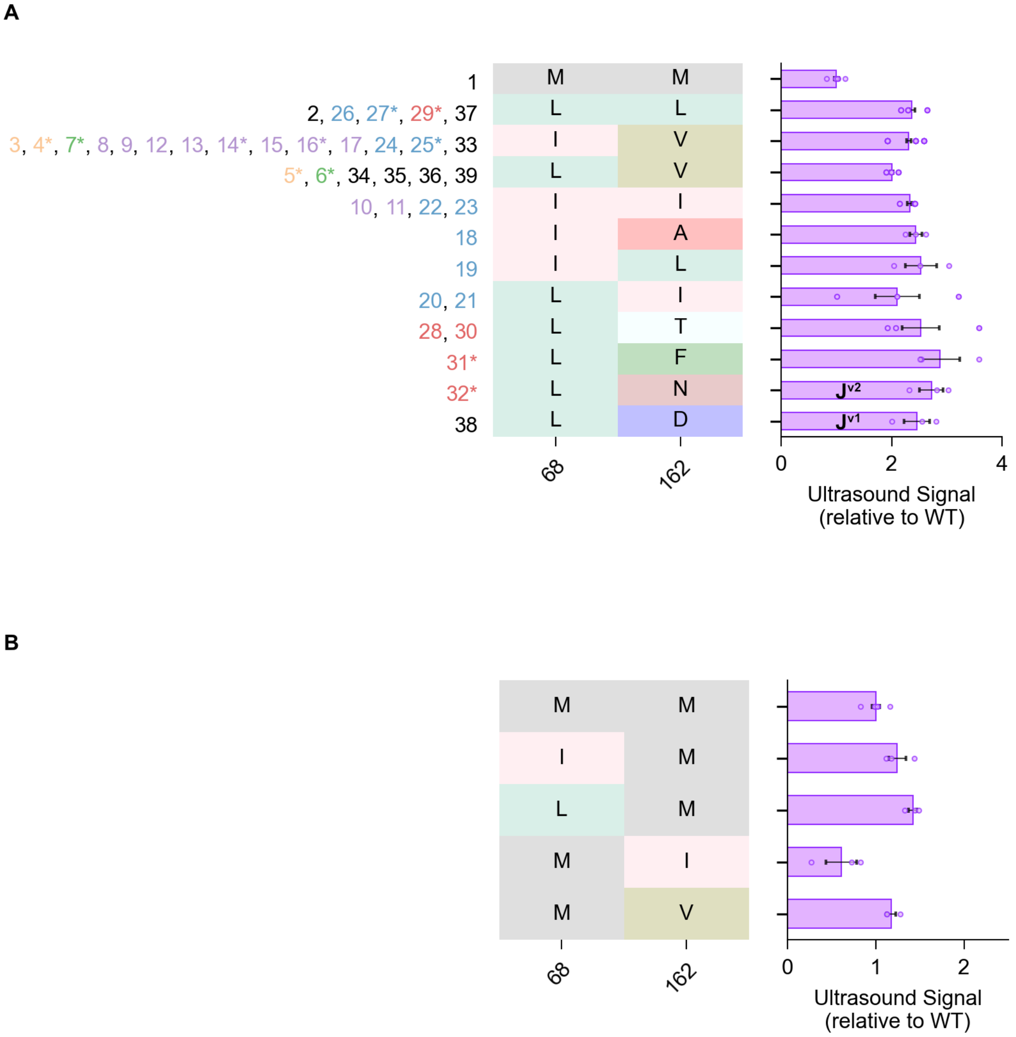



**Figure S15: GvpJ mutants.**
**A**) Full-mutant predictions. Labels represent model and parameterization as described in the following figure. **B)** Single-mutant predictions**.** Single mutants were selected based on the mutations frequently observed among the top four single-mutant predictions from models in the ensemble set. N = 3; error bars represent SEM.

| ID | Category | Model | Inference Method | Input Type | Input Description | Used for Ensemble |
|---|---|---|---|---|---|---|
| **1** | Wild Type | Wild Type | | | | |
| **2** | Rational | Rational Design | | | | |
| **3** | MLM | ESMC 600M | WT Marginal Score | Protein Sequence | No masking | False |
| **4** | MLM | ESMC 600M | Single Mask Marginal Score | Protein Sequence | Mask single iMet position | True |
| **5** | MLM | GLM2 650M | WT Marginal Score | Protein + Nucleotide Sequence | Protein sequence with intergenic nucleotide context from Anabaena flos-aquae | True |
| **6** | AR | ProGen2 progen2-base | Mean Log-likelihood | Protein Sequence | | True |
| **7** | AR | Tranception Large | No Retrieval | Protein Sequence | | True |
| **8** | MSA + AR | Tranception Large | With Retrieval (0.6) | Protein Sequence, MSA | MSA: colabfold_combined Full MSA | False |
| **9** | MSA + AR | Tranception Large | With Retrieval (0.6) | Protein Sequence, MSA | MSA: colabfold_combined_cov_25_1024 Small MSA, 1024 sequences | False |
| **10** | MSA + AR | Tranception Large | With Retrieval (0.6) | Protein Sequence, MSA | MSA: colabfold_mgnify Full MSA | False |
| **11** | MSA + AR | Tranception Large | With Retrieval (0.6) | Protein Sequence, MSA | MSA: colabfold_mgnify_cov_25_1024 Small MSA, 1024 sequences | False |
| **12** | MSA + AR | Tranception Large | With Retrieval (0.6) | Protein Sequence, MSA | MSA: colabfold_uniref Full MSA | False |
| **13** | MSA + AR | Tranception Large | With Retrieval (0.6) | Protein Sequence, MSA | MSA: colabfold_uniref_cov_25_1024 Small MSA, 1024 sequences | False |
| **14** | MSA + AR | Tranception Large | With Retrieval (0.6) | Protein Sequence, MSA | MSA: omg Full MSA | True |
| **15** | MSA + AR | Tranception Large | With Retrieval (0.6) | Protein Sequence, MSA | MSA: omg_cov_25_1024 Small MSA, 1024 sequences | False |
| **16** | MSA + AR | Tranception Large | With Retrieval (0.6) | Protein Sequence, MSA | MSA: uniref_nr Full MSA | True |
| **17** | MSA + AR | Tranception Large | With Retrieval (0.6) | Protein Sequence, MSA | MSA: uniref_nr_cov_75_1024 Small MSA, 1024 sequences | False |
| **18** | MSA | ESM-MSA1b t12_100M_UR50S | Full Mask Marginal Score | MSA | MSA with colabfold_combined_cov_25_1024 sequences | False |
| **19** | MSA | ESM-MSA1b t12_100M_UR50S | Single Mask Marginal Score | MSA | MSA with colabfold_combined_cov_25_1024 sequences | False |
| **20** | MSA | ESM-MSA1b t12_100M_UR50S | Full Mask Marginal Score | MSA | MSA with colabfold_mgnify_cov_25_1024 sequences | False |
| **21** | MSA | ESM-MSA1b t12_100M_UR50S | Single Mask Marginal Score | MSA | MSA with colabfold_mgnify_cov_25_1024 sequences | False |
| **22** | MSA | ESM-MSA1b t12_100M_UR50S | Full Mask Marginal Score | MSA | MSA with colabfold_uniref_cov_25_1024 sequences | False |
| **23** | MSA | ESM-MSA1b t12_100M_UR50S | Single Mask Marginal Score | MSA | MSA with colabfold_uniref_cov_25_1024 sequences | False |
| **24** | MSA | ESM-MSA1b t12_100M_UR50S | Full Mask Marginal Score | MSA | MSA with omg_cov_25_1024 sequences | False |
| **25** | MSA | ESM-MSA1b t12_100M_UR50S | Single Mask Marginal Score | MSA | MSA with omg_cov_25_1024 sequences | True |
| **26** | MSA | ESM-MSA1b t12_100M_UR50S | Full Mask Marginal Score | MSA | MSA with uniref_nr_cov_75_1024 sequences | False |
| **27** | MSA | ESM-MSA1b t12_100M_UR50S | Single Mask Marginal Score | MSA | MSA with uniref_nr_cov_75_1024 sequences | True |
| **28** | Structure | LigandMPNN v_32_020_25 | Single AA Score w/ Sequence Info | Protein Structure | Relaxed AF3 PDB: monomer fold | False |
| **29** | Structure | ProteinMPNN v_48_020 | Single AA Score w/ Sequence Info | Protein Structure | Relaxed AF3 PDB: monomer fold | True |
| **30** | Structure | ProteinMPNN v_48_020 | Logit Difference Score from ProteinMPNN-ddG | Protein Structure | Relaxed AF3 PDB: monomer fold | False |
| **31** | Structure | ProteinMPNN-ddG | ddG Correction on v_48_020 ProteinMPNN | Protein Structure | Relaxed AF3 PDB: monomer fold | True |
| **32** | Structure | Rosetta_cartesian_ddG | See Frenz et al. 2020 | Protein Structure | Relaxed AF3 PDB: monomer fold | True |
| **33** | Ensembled | LCB (Bandit) | Selects mutant at each position with max(mean of normalized model scores - 3*SD) | | | |
| **34** | Ensembled | LCB (CI) | Selects mutant at each position with max(mean of normalized model scores - 95% CI) | | | |
| **35** | Ensembled | Mean | Selects mutant at each position with max(mean of normalized model scores) | | | |
| **36** | Ensembled | Rank Order Global | Sums rank order score of mutants on a global basis (1-20*number of positions) from each model in ensemble. Takes top mutant at each position. | | | |
| **37** | Ensembled | Rank Order Position | Sums rank order score of mutants on a position basis (1-20) from each model in ensemble. Takes top mutant at each position. | | | |
| **38** | Ensembled | UCB (Bandit) | Selects mutant at each position with max(mean of normalized model scores + 3*SD) | | | |
| **39** | Ensembled | UCB (CI) | Selects mutant at each position with max(mean of normalized model scores + 95% CI) | | | |

**Figure S16: GvpJ model evaluations and parameters.**
The model evaluations in this figure are paired with the full mutant outcomes observed in the prior figure.

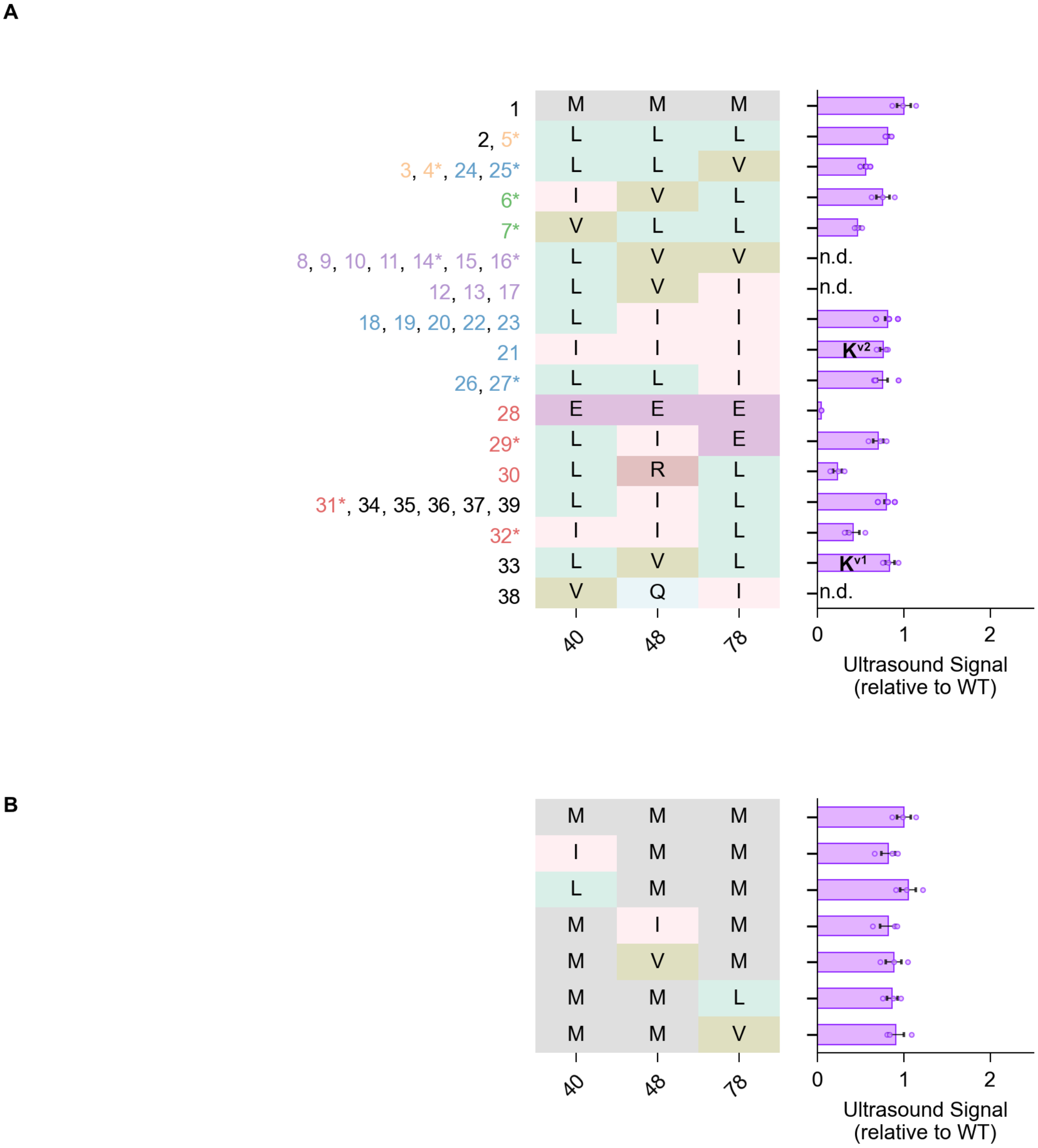


**Figure S17: GvpK mutants.**
**A**) Full-mutant predictions. Labels represent model and parameterization as described in the following figure. GvpK mutants had near wild-type activity. **B**) Single-mutant predictions**.** Single mutants were selected based on the mutations frequently observed among the top four single-mutant predictions from models in the ensemble set. N = 3; error bars represent SEM.

| ID | Category | Model | Inference Method | Input Type | Input Description | Used for Ensemble |
|---|---|---|---|---|---|---|
| **1** | Wild Type | Wild Type | | | | |
| **2** | Rational | Rational Design | | | | |
| **3** | MLM | ESMC 600M | WT Marginal Score | Protein Sequence | No masking | False |
| **4** | MLM | ESMC 600M | Single Mask Marginal Score | Protein Sequence | Mask single iMet position | True |
| **5** | MLM | GLM2 650M | WT Marginal Score | Protein + Nucleotide Sequence | Protein sequence with intergenic nucleotide context from Anabaena flos-aquae | True |
| **6** | AR | ProGen2 progen2-base | Mean Log-likelihood | Protein Sequence | | True |
| **7** | AR | Tranception Large | No Retrieval | Protein Sequence | | True |
| **8** | MSA + AR | Tranception Large | With Retrieval (0.6) | Protein Sequence, MSA | MSA: colabfold_combined Full MSA | False |
| **9** | MSA + AR | Tranception Large | With Retrieval (0.6) | Protein Sequence, MSA | MSA: colabfold_combined_cov_25_1024 Small MSA, 1024 sequences | False |
| **10** | MSA + AR | Tranception Large | With Retrieval (0.6) | Protein Sequence, MSA | MSA: colabfold_mgnify Full MSA | False |
| **11** | MSA + AR | Tranception Large | With Retrieval (0.6) | Protein Sequence, MSA | MSA: colabfold_mgnify_cov_50_1024 Small MSA, 1024 sequences | False |
| **12** | MSA + AR | Tranception Large | With Retrieval (0.6) | Protein Sequence, MSA | MSA: colabfold_uniref Full MSA | False |
| **13** | MSA + AR | Tranception Large | With Retrieval (0.6) | Protein Sequence, MSA | MSA: colabfold_uniref_cov_25_1024 Small MSA, 1024 sequences | False |
| **14** | MSA + AR | Tranception Large | With Retrieval (0.6) | Protein Sequence, MSA | MSA: omg Full MSA | True |
| **15** | MSA + AR | Tranception Large | With Retrieval (0.6) | Protein Sequence, MSA | MSA: omg_cov_50_1024 Small MSA, 1024 sequences | False |
| **16** | MSA + AR | Tranception Large | With Retrieval (0.6) | Protein Sequence, MSA | MSA: uniref_nr Full MSA | True |
| **17** | MSA + AR | Tranception Large | With Retrieval (0.6) | Protein Sequence, MSA | MSA: uniref_nr_cov_50_1024 Small MSA, 1024 sequences | False |
| **18** | MSA | ESM-MSA1b t12_100M_UR50S | Full Mask Marginal Score | MSA | MSA with colabfold_combined_cov_25_1024 sequences | False |
| **19** | MSA | ESM-MSA1b t12_100M_UR50S | Single Mask Marginal Score | MSA | MSA with colabfold_combined_cov_25_1024 sequences | False |
| **20** | MSA | ESM-MSA1b t12_100M_UR50S | Full Mask Marginal Score | MSA | MSA with colabfold_mgnify_cov_50_1024 sequences | False |
| **21** | MSA | ESM-MSA1b t12_100M_UR50S | Single Mask Marginal Score | MSA | MSA with colabfold_mgnify_cov_50_1024 sequences | False |
| **22** | MSA | ESM-MSA1b t12_100M_UR50S | Full Mask Marginal Score | MSA | MSA with colabfold_uniref_cov_25_1024 sequences | False |
| **23** | MSA | ESM-MSA1b t12_100M_UR50S | Single Mask Marginal Score | MSA | MSA with colabfold_uniref_cov_25_1024 sequences | False |
| **24** | MSA | ESM-MSA1b t12_100M_UR50S | Full Mask Marginal Score | MSA | MSA with omg_cov_50_1024 sequences | False |
| **25** | MSA | ESM-MSA1b t12_100M_UR50S | Single Mask Marginal Score | MSA | MSA with omg_cov_50_1024 sequences | True |
| **26** | MSA | ESM-MSA1b t12_100M_UR50S | Full Mask Marginal Score | MSA | MSA with uniref_nr_cov_50_1024 sequences | False |
| **27** | MSA | ESM-MSA1b t12_100M_UR50S | Single Mask Marginal Score | MSA | MSA with uniref_nr_cov_50_1024 sequences | True |
| **28** | Structure | LigandMPNN v_32_020_25 | Single AA Score w/ Sequence Info | Protein Structure | Relaxed AF3 PDB: monomer fold | False |
| **29** | Structure | ProteinMPNN v_48_020 | Single AA Score w/ Sequence Info | Protein Structure | Relaxed AF3 PDB: monomer fold | True |
| **30** | Structure | ProteinMPNN v_48_020 | Logit Difference Score from ProteinMPNN-ddG | Protein Structure | Relaxed AF3 PDB: monomer fold | False |
| **31** | Structure | ProteinMPNN-ddG | ddG Correction on v_48_020 ProteinMPNN | Protein Structure | Relaxed AF3 PDB: monomer fold | True |
| **32** | Structure | Rosetta_cartesian_ddG | See Frenz et al. 2020 | Protein Structure | Relaxed AF3 PDB: monomer fold | True |
| **33** | Ensembled | LCB (Bandit) | Selects mutant at each position with max(mean of normalized model scores - 3*SD) | | | |
| **34** | Ensembled | LCB (CI) | Selects mutant at each position with max(mean of normalized model scores - 95% CI) | | | |
| **35** | Ensembled | Mean | Selects mutant at each position with max(mean of normalized model scores) | | | |
| **36** | Ensembled | Rank Order Global | Sums rank order score of mutants on a global basis (1-20*number of positions) from each model in ensemble. Takes top mutant at each position. | | | |
| **37** | Ensembled | Rank Order Position | Sums rank order score of mutants on a position basis (1-20) from each model in ensemble. Takes top mutant at each position. | | | |
| **38** | Ensembled | UCB (Bandit) | Selects mutant at each position with max(mean of normalized model scores + 3*SD) | | | |
| **39** | Ensembled | UCB (CI) | Selects mutant at each position with max(mean of normalized model scores + 95% CI) | | | |

**Figure S18: GvpK model evaluations and parameters.**
The model evaluations in this figure are paired with the full mutant outcomes observed in the prior figure.

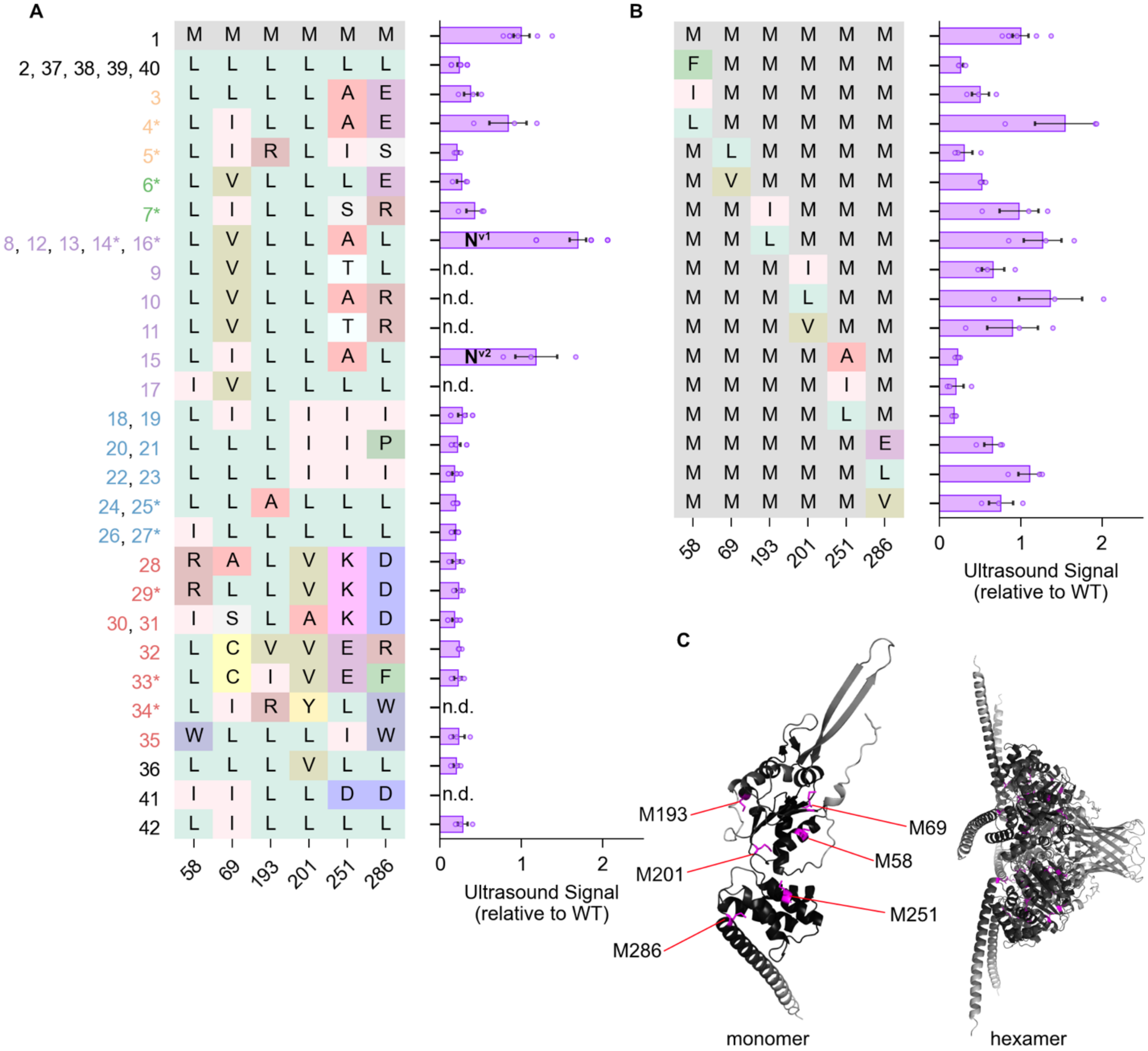


**Figure S19: GvpN mutants.**
**A**) Full-mutant predictions. GvpN yielded two mutants with near wild-type activity. **B**) Single-mutant predictions**.** Single mutants were selected based on the mutations frequently observed among the top four single-mutant predictions from models in the ensemble set. Single mutations at position 251 were highly deleterious. However, upon mutation of other positions, GvpN activity was rescued even with M251A. **C**) Monomer and hexamer AF3 structure predictions for GvpN. From the AF3 hexamer structure, position 251 is approximately 12 Angstroms from position 193 of a neighboring monomer, suggesting the proximity of these residues may lead to an interaction that may rescue activity. Future work is needed to confirm this hypothesis. N = 3; error bars represent SEM.

| ID | Category | Model | Inference Method | Input Type | Input Description | Used for Ensemble |
|---|---|---|---|---|---|---|
| **1** | Wild Type | Wild Type | | | | |
| **2** | Rational | Rational Design | | | | |
| **3** | MLM | ESMC 600M | WT Marginal Score | Protein Sequence | No masking | False |
| **4** | MLM | ESMC 600M | Single Mask Marginal Score | Protein Sequence | Mask single iMet position | True |
| **5** | MLM | GLM2 650M | WT Marginal Score | Protein + Nucleotide Sequence | Protein sequence with intergenic nucleotide context from Anabaena flos-aquae | True |
| **6** | AR | ProGen2 progen2-base | Mean Log-likelihood | Protein Sequence | | True |
| **7** | AR | Tranception Large | No Retrieval | Protein Sequence | | True |
| **8** | MSA + AR | Tranception Large | With Retrieval (0.6) | Protein Sequence, MSA | MSA: colabfold_combined Full MSA | False |
| **9** | MSA + AR | Tranception Large | With Retrieval (0.6) | Protein Sequence, MSA | MSA: colabfold_combined_cov_25_1024 Small MSA, 1024 sequences | False |
| **10** | MSA + AR | Tranception Large | With Retrieval (0.6) | Protein Sequence, MSA | MSA: colabfold_mgnify Full MSA | False |
| **11** | MSA + AR | Tranception Large | With Retrieval (0.6) | Protein Sequence, MSA | MSA: colabfold_mgnify_cov_25_1024 Small MSA, 1024 sequences | False |
| **12** | MSA + AR | Tranception Large | With Retrieval (0.6) | Protein Sequence, MSA | MSA: colabfold_uniref Full MSA | False |
| **13** | MSA + AR | Tranception Large | With Retrieval (0.6) | Protein Sequence, MSA | MSA: colabfold_uniref_cov_25_1024 Small MSA, 1024 sequences | False |
| **14** | MSA + AR | Tranception Large | With Retrieval (0.6) | Protein Sequence, MSA | MSA: omg Full MSA | True |
| **15** | MSA + AR | Tranception Large | With Retrieval (0.6) | Protein Sequence, MSA | MSA: omg_cov_50_1024 Small MSA, 1024 sequences | False |
| **16** | MSA + AR | Tranception Large | With Retrieval (0.6) | Protein Sequence, MSA | MSA: uniref_nr Full MSA | True |
| **17** | MSA + AR | Tranception Large | With Retrieval (0.6) | Protein Sequence, MSA | MSA: uniref_nr_cov_75_1024 Small MSA, 1024 sequences | False |
| **18** | MSA | ESM-MSA1b t12_100M_UR50S | Full Mask Marginal Score | MSA | MSA with colabfold_combined_cov_25_1024 sequences | False |
| **19** | MSA | ESM-MSA1b t12_100M_UR50S | Single Mask Marginal Score | MSA | MSA with colabfold_combined_cov_25_1024 sequences | False |
| **20** | MSA | ESM-MSA1b t12_100M_UR50S | Full Mask Marginal Score | MSA | MSA with colabfold_mgnify_cov_25_1024 sequences | False |
| **21** | MSA | ESM-MSA1b t12_100M_UR50S | Single Mask Marginal Score | MSA | MSA with colabfold_mgnify_cov_25_1024 sequences | False |
| **22** | MSA | ESM-MSA1b t12_100M_UR50S | Full Mask Marginal Score | MSA | MSA with colabfold_uniref_cov_25_1024 sequences | False |
| **23** | MSA | ESM-MSA1b t12_100M_UR50S | Single Mask Marginal Score | MSA | MSA with colabfold_uniref_cov_25_1024 sequences | False |
| **24** | MSA | ESM-MSA1b t12_100M_UR50S | Full Mask Marginal Score | MSA | MSA with omg_cov_50_1024 sequences | False |
| **25** | MSA | ESM-MSA1b t12_100M_UR50S | Single Mask Marginal Score | MSA | MSA with omg_cov_50_1024 sequences | True |
| **26** | MSA | ESM-MSA1b t12_100M_UR50S | Full Mask Marginal Score | MSA | MSA with uniref_nr_cov_75_1024 sequences | False |
| **27** | MSA | ESM-MSA1b t12_100M_UR50S | Single Mask Marginal Score | MSA | MSA with uniref_nr_cov_75_1024 sequences | True |
| **28** | Structure | LigandMPNN v_32_020_25 | Single AA Score w/ Sequence Info | Protein Structure | Relaxed AF3 PDB: monomer fold | False |
| **29** | Structure | ProteinMPNN v_48_020 | Single AA Score w/ Sequence Info | Protein Structure | Relaxed AF3 PDB: monomer fold | True |
| **30** | Structure | ProteinMPNN v_48_020 | Single AA Score w/ Sequence Info, homo_oligomer | Protein Structure | Relaxed AF3 PDB: hexamer fold | False |
| **31** | Structure | ProteinMPNN v_48_020 | Single AA Score w/ Sequence Info, symmetry_residues | Protein Structure | Relaxed AF3 PDB: hexamer fold | False |
| **32** | Structure | ProteinMPNN v_48_020 | Logit Difference Score from ProteinMPNN-ddG | Protein Structure | Relaxed AF3 PDB: monomer fold | False |
| **33** | Structure | ProteinMPNN-ddG | ddG Correction on v_48_020 ProteinMPNN | Protein Structure | Relaxed AF3 PDB: monomer fold | True |
| **34** | Structure | Rosetta_cartesian_ddG | See Frenz et al. 2020 | Protein Structure | Relaxed AF3 PDB: monomer fold | True |
| **35** | Structure | Rosetta_cartesian_ddG | See Frenz et al. 2020 | Protein Structure | Relaxed AF3 PDB: hexamer fold | False |
| **36** | Ensembled | LCB (Bandit) | Selects mutant at each position with max(mean of normalized model scores - 3*SD) | | | |
| **37** | Ensembled | LCB (CI) | Selects mutant at each position with max(mean of normalized model scores - 95% CI) | | | |
| **38** | Ensembled | Mean | Selects mutant at each position with max(mean of normalized model scores) | | | |
| **39** | Ensembled | Rank Order Global | Sums rank order score of mutants on a global basis (1-20*number of positions) from each model in ensemble. Takes top mutant at each position. | | | |
| **40** | Ensembled | Rank Order Position | Sums rank order score of mutants on a position basis (1-20) from each model in ensemble. Takes top mutant at each position. | | | |
| **41** | Ensembled | UCB (Bandit) | Selects mutant at each position with max(mean of normalized model scores + 3*SD) | | | |
| **42** | Ensembled | UCB (CI) | Selects mutant at each position with max(mean of normalized model scores + 95% CI) | | | |

**Figure S20: GvpN model evaluations and parameters.**
The model evaluations in this figure are paired with the full mutant outcomes observed in the prior figure. Both monomer and hexamer structures were used to conduct predictions.

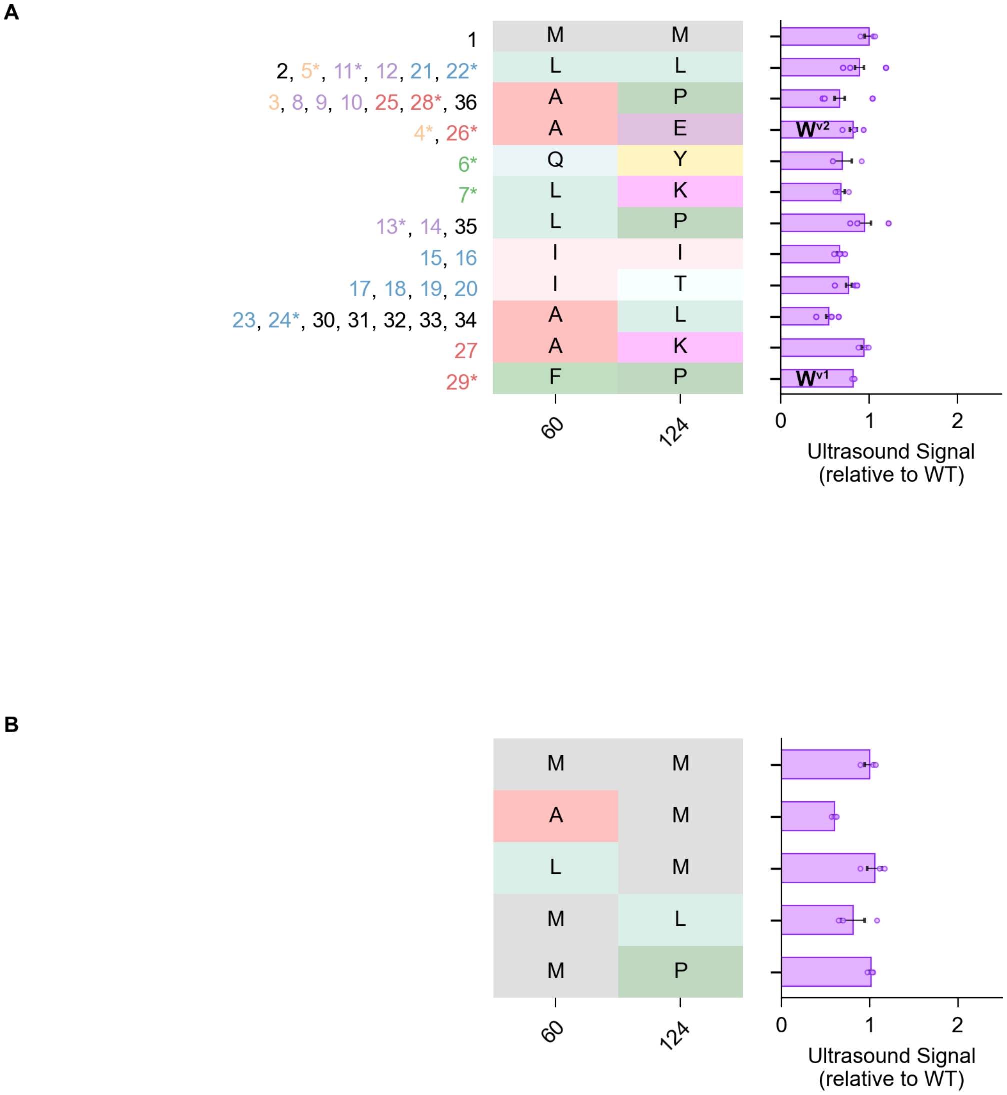


**Figure S21: GvpW mutants.**
**A**) Full-mutant predictions. Labels represent model and parameterization as described in the following figure. **B**) Single-mutant predictions**.** Single mutants were selected based on the mutations frequently observed among the top four single-mutant predictions from models in the ensemble set. N = 3; error bars represent SEM.

| ID | Category | Model | Inference Method | Input Type | Input Description | Used for Ensemble |
|---|---|---|---|---|---|---|
| **1** | Wild Type | Wild Type | | | | |
| **2** | Rational | Rational Design | | | | |
| **3** | MLM | ESMC 600M | WT Marginal Score | Protein Sequence | No masking | False |
| **4** | MLM | ESMC 600M | Single Mask Marginal Score | Protein Sequence | Mask single iMet position | True |
| **5** | MLM | GLM2 650M | WT Marginal Score | Protein + Nucleotide Sequence | Protein sequence with intergenic nucleotide context from Anabaena flos-aquae | True |
| **6** | AR | ProGen2 progen2-base | Mean Log-likelihood | Protein Sequence | | True |
| **7** | AR | Tranception Large | No Retrieval | Protein Sequence | | True |
| **8** | MSA + AR | Tranception Large | With Retrieval (0.6) | Protein Sequence, MSA | MSA: colabfold_combined Full MSA | False |
| **9** | MSA + AR | Tranception Large | With Retrieval (0.6) | Protein Sequence, MSA | MSA: colabfold_mgnify Full MSA | False |
| **10** | MSA + AR | Tranception Large | With Retrieval (0.6) | Protein Sequence, MSA | MSA: colabfold_uniref Full MSA | False |
| **11** | MSA + AR | Tranception Large | With Retrieval (0.6) | Protein Sequence, MSA | MSA: omg Full MSA | True |
| **12** | MSA + AR | Tranception Large | With Retrieval (0.6) | Protein Sequence, MSA | MSA: omg_cov_75_1024 Small MSA, 1024 sequences | False |
| **13** | MSA + AR | Tranception Large | With Retrieval (0.6) | Protein Sequence, MSA | MSA: uniref_nr Full MSA | True |
| **14** | MSA + AR | Tranception Large | With Retrieval (0.6) | Protein Sequence, MSA | MSA: uniref_nr_cov_75_1024 Small MSA, 1024 sequences | False |
| **15** | MSA | ESM-MSA1b t12_100M_UR50S | Full Mask Marginal Score | MSA | MSA with colabfold_combined sequences | False |
| **16** | MSA | ESM-MSA1b t12_100M_UR50S | Single Mask Marginal Score | MSA | MSA with colabfold_combined sequences | False |
| **17** | MSA | ESM-MSA1b t12_100M_UR50S | Full Mask Marginal Score | MSA | MSA with colabfold_mgnify sequences | False |
| **18** | MSA | ESM-MSA1b t12_100M_UR50S | Single Mask Marginal Score | MSA | MSA with colabfold_mgnify sequences | False |
| **19** | MSA | ESM-MSA1b t12_100M_UR50S | Full Mask Marginal Score | MSA | MSA with colabfold_uniref sequences | False |
| **20** | MSA | ESM-MSA1b t12_100M_UR50S | Single Mask Marginal Score | MSA | MSA with colabfold_uniref sequences | False |
| **21** | MSA | ESM-MSA1b t12_100M_UR50S | Full Mask Marginal Score | MSA | MSA with omg_cov_75_1024 sequences | False |
| **22** | MSA | ESM-MSA1b t12_100M_UR50S | Single Mask Marginal Score | MSA | MSA with omg_cov_75_1024 sequences | True |
| **23** | MSA | ESM-MSA1b t12_100M_UR50S | Full Mask Marginal Score | MSA | MSA with uniref_nr_cov_75_1024 sequences | False |
| **24** | MSA | ESM-MSA1b t12_100M_UR50S | Single Mask Marginal Score | MSA | MSA with uniref_nr_cov_75_1024 sequences | True |
| **25** | Structure | LigandMPNN v_32_020_25 | Single AA Score w/ Sequence Info | Protein Structure | Relaxed AF3 PDB: monomer fold | False |
| **26** | Structure | ProteinMPNN v_48_020 | Single AA Score w/ Sequence Info | Protein Structure | Relaxed AF3 PDB: monomer fold | True |
| **27** | Structure | ProteinMPNN v_48_020 | Logit Difference Score from ProteinMPNN-ddG | Protein Structure | Relaxed AF3 PDB: monomer fold | False |
| **28** | Structure | ProteinMPNN-ddG | ddG Correction on v_48_020 ProteinMPNN | Protein Structure | Relaxed AF3 PDB: monomer fold | True |
| **29** | Structure | Rosetta_cartesian_ddG | See Frenz et al. 2020 | Protein Structure | Relaxed AF3 PDB: monomer fold | True |
| **30** | Ensembled | LCB (Bandit) | Selects mutant at each position with max(mean of normalized model scores - 3*SD) | | | |
| **31** | Ensembled | LCB (CI) | Selects mutant at each position with max(mean of normalized model scores - 95% CI) | | | |
| **32** | Ensembled | Mean | Selects mutant at each position with max(mean of normalized model scores) | | | |
| **33** | Ensembled | Rank Order Global | Sums rank order score of mutants on a global basis (1-20*number of positions) from each model in ensemble. Takes top mutant at each position. | | | |
| **34** | Ensembled | Rank Order Position | Sums rank order score of mutants on a position basis (1-20) from each model in ensemble. Takes top mutant at each position. | | | |
| **35** | Ensembled | UCB (Bandit) | Selects mutant at each position with max(mean of normalized model scores + 3*SD) | | | |
| **36** | Ensembled | UCB (CI) | Selects mutant at each position with max(mean of normalized model scores + 95% CI) | | | |

**Figure S22: GvpW model evaluations and parameters.**
The model evaluations in this figure are paired with the full mutant outcomes observed in the prior figure.

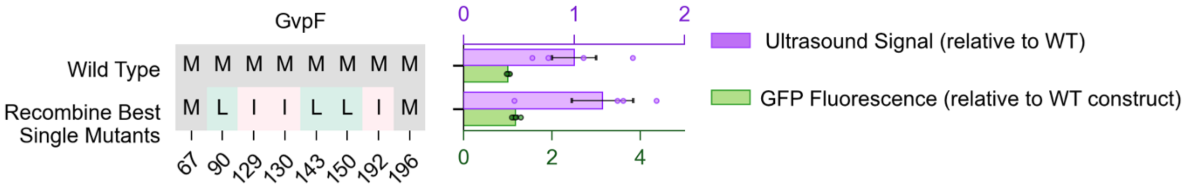


**Figure S23: Single mutant selection for GvpF and substitution of six methionines.**
Along with full mutant Gvps, we also included single mutants to allow for troubleshooting in the case our screen did not yield an active fully methionine-less mutant, as was the case for GvpF. Single mutants were selected for Gvps based on the frequency with which models preferred them. For each model, we considered the top four single mutants based on marginal scores for a given position. Two substitutions frequently in the top four predictions across models in the ensembled set were sampled and assayed. These are the mutants depicted in **Figure S11B.** None of the fully methionine-less GvpF variants had activity in our screen. Using the single mutants screened in **Figure S11B**, position 67 and 196 were determined to be deleterious, while single mutants for the remaining positions were active. Based on these results, we recombined the best performing single mutants for these positions and achieved a GvpF candidate with 6 of 8 methionines removed that had comparable acoustic activity to the wild type. Here, other wild-type Gvps were used alongside this mutant for screening purposes. This analysis demonstrates a strategy for identifying possibly immutable methionine positions and then generating a candidate sequence with the lowest number of internal methionines.

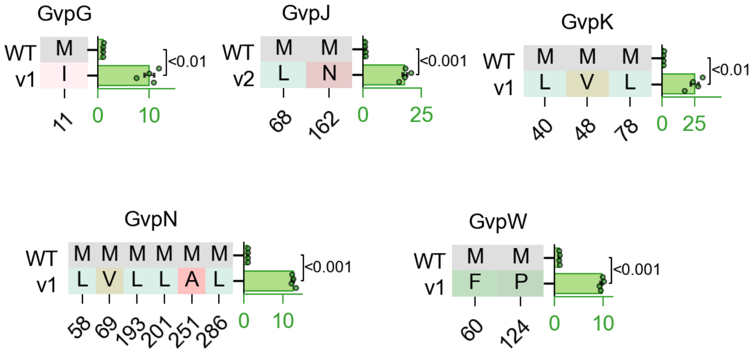


**Figure S24: Fluorescence of downstream reporter for validated mutants**
Fluorescence measurements are normalized to the WT signal. Welch's two-sided two-sample t-test was conducted (N=4).

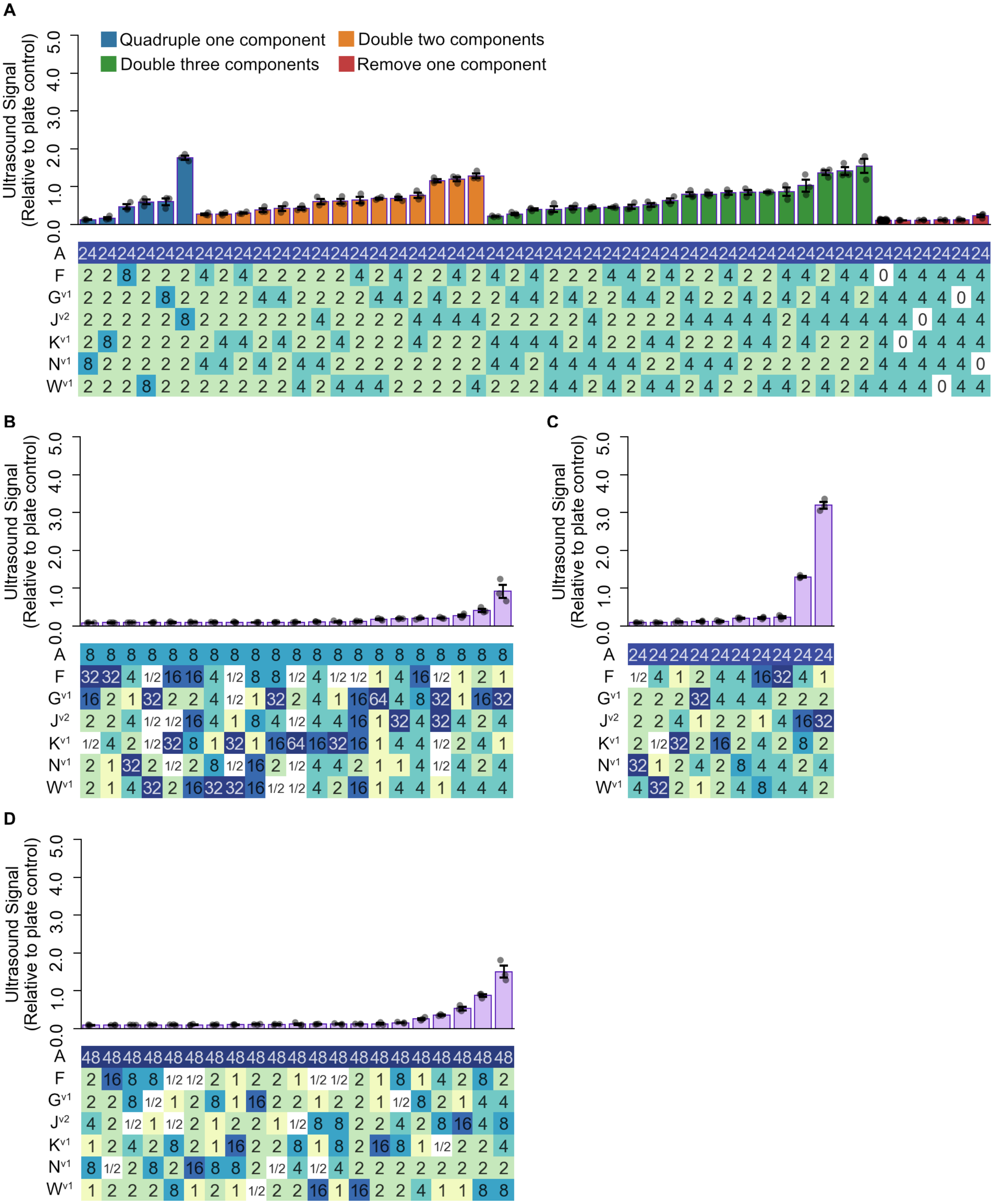


**Figure S25: Conditions in the initial Round 0 of screening.**
**A)** In addition to the conditions in the main text, the following initial conditions were tested to upregulate, downregulate, and delete various sets of Gvps. Random stoichiometric combinations were also tested for various regimes of GvpA, including **B**) GvpA = 8 peu, **C**) GvpA = 24 peu, and **D**) GvpA = 48 peu. Values are normalized to a plate control that is used consistently across all experiments (N=3, Error bars depict SEM).

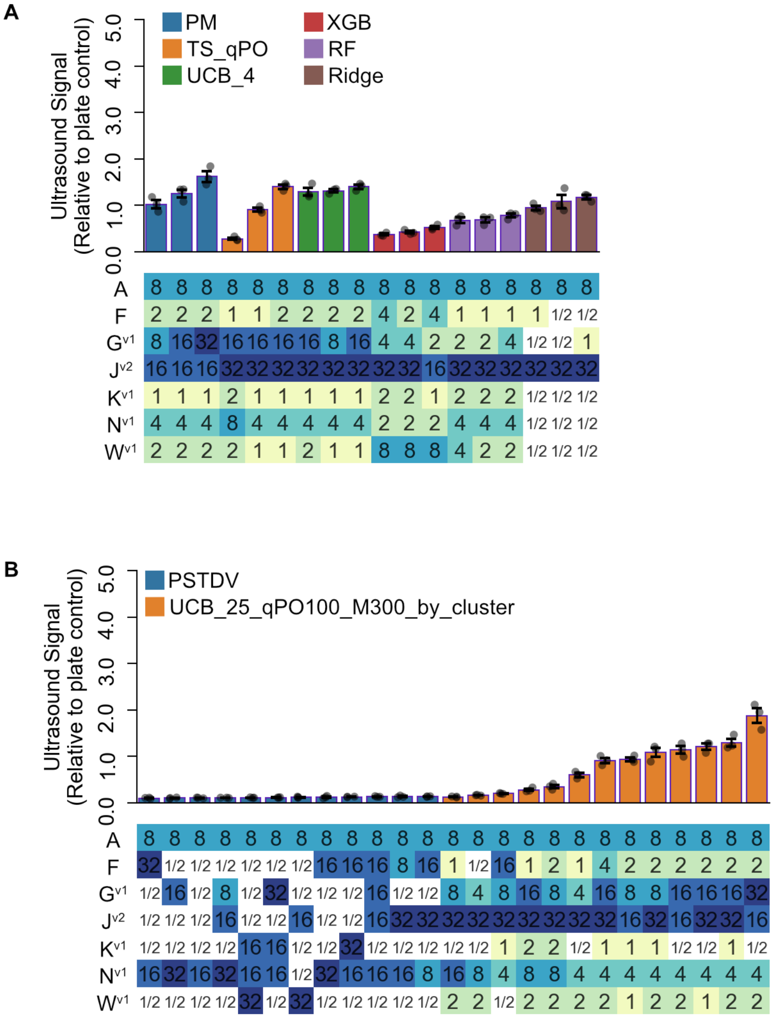


| | | | | | | | | | | | | | | | | | | |
|---|---|---|---|---|---|---|---|---|---|---|---|---|---|---|---|---|---|---|
| A | 8 | 8 | 8 | 8 | 8 | 8 | 8 | 8 | 8 | 8 | 8 | 8 | 8 | 8 | 8 | 8 | 8 | 8 |
| F | 2 | 2 | 2 | 1 | 1 | 2 | 2 | 2 | 2 | 4 | 2 | 4 | 1 | 1 | 1 | 1 | 1/2 | 1/2 |
| $G^{v1}$ | 8 | 16 | 32 | 16 | 16 | 16 | 16 | 8 | 16 | 4 | 4 | 2 | 2 | 2 | 4 | 1/2 | 1/2 | 1 |
| $J^{v2}$ | 16 | 16 | 16 | 32 | 32 | 32 | 32 | 32 | 32 | 32 | 32 | 16 | 32 | 32 | 32 | 32 | 32 | 32 |
| $K^{v1}$ | 1 | 1 | 1 | 2 | 1 | 1 | 1 | 1 | 1 | 2 | 2 | 1 | 2 | 2 | 2 | 1/2 | 1/2 | 1/2 |
| $N^{v1}$ | 4 | 4 | 4 | 8 | 4 | 4 | 4 | 4 | 4 | 2 | 2 | 2 | 4 | 4 | 4 | 1/2 | 1/2 | 1/2 |
| $W^{v1}$ | 2 | 2 | 2 | 2 | 1 | 1 | 2 | 1 | 1 | 8 | 8 | 8 | 4 | 2 | 2 | 1/2 | 1/2 | 1/2 |

| | | | | | | | | | | | | | | | | | | | | | | | | | |
|---|---|---|---|---|---|---|---|---|---|---|---|---|---|---|---|---|---|---|---|---|---|---|---|---|---|
| A | 8 | 8 | 8 | 8 | 8 | 8 | 8 | 8 | 8 | 8 | 8 | 8 | 8 | 8 | 8 | 8 | 8 | 8 | 8 | 8 | 8 | 8 | 8 | 8 | 8 |
| F | 32 | 1/2 | 1/2 | 1/2 | 1/2 | 1/2 | 1/2 | 16 | 16 | 16 | 8 | 16 | 1 | 1/2 | 16 | 1 | 2 | 1 | 4 | 2 | 2 | 2 | 2 | 2 | 2 |
| $G^{v1}$ | 1/2 | 16 | 1/2 | 8 | 1/2 | 32 | 1/2 | 1/2 | 1/2 | 16 | 1/2 | 1/2 | 8 | 4 | 8 | 16 | 8 | 4 | 16 | 8 | 8 | 16 | 16 | 16 | 32 |
| $J^{v2}$ | 1/2 | 1/2 | 1/2 | 16 | 1/2 | 1/2 | 16 | 1/2 | 1/2 | 16 | 32 | 32 | 32 | 32 | 32 | 32 | 32 | 32 | 32 | 16 | 32 | 16 | 32 | 32 | 16 |
| $K^{v1}$ | 1/2 | 1/2 | 1/2 | 1/2 | 16 | 16 | 1/2 | 1/2 | 32 | 1/2 | 1/2 | 1/2 | 1/2 | 1/2 | 1 | 2 | 2 | 1/2 | 1 | 1 | 1 | 1/2 | 1/2 | 1 | 1/2 |
| $N^{v1}$ | 16 | 32 | 16 | 32 | 16 | 16 | 1/2 | 32 | 16 | 16 | 16 | 8 | 16 | 8 | 4 | 8 | 8 | 4 | 4 | 4 | 4 | 4 | 4 | 4 | 4 |
| $W^{v1}$ | 1/2 | 1/2 | 1/2 | 1/2 | 32 | 1/2 | 32 | 1/2 | 1/2 | 1/2 | 1/2 | 1/2 | 2 | 2 | 1/2 | 2 | 2 | 2 | 2 | 1 | 2 | 2 | 1 | 2 | 2 |

**Figure S26: Bayesian optimization Round 1 conditions for GvpA = 8 peu.**
**A)** Exploitive and **B)** explorative acquisition functions were used to explore the combinatorial space of stoichiometries. Common conditions are plotted multiple times (once for each model that picked the condition) for ease of interpretation. N=3, error bars depict SEM. **Figure S32** describes how each of these acquisition functions were implemented.

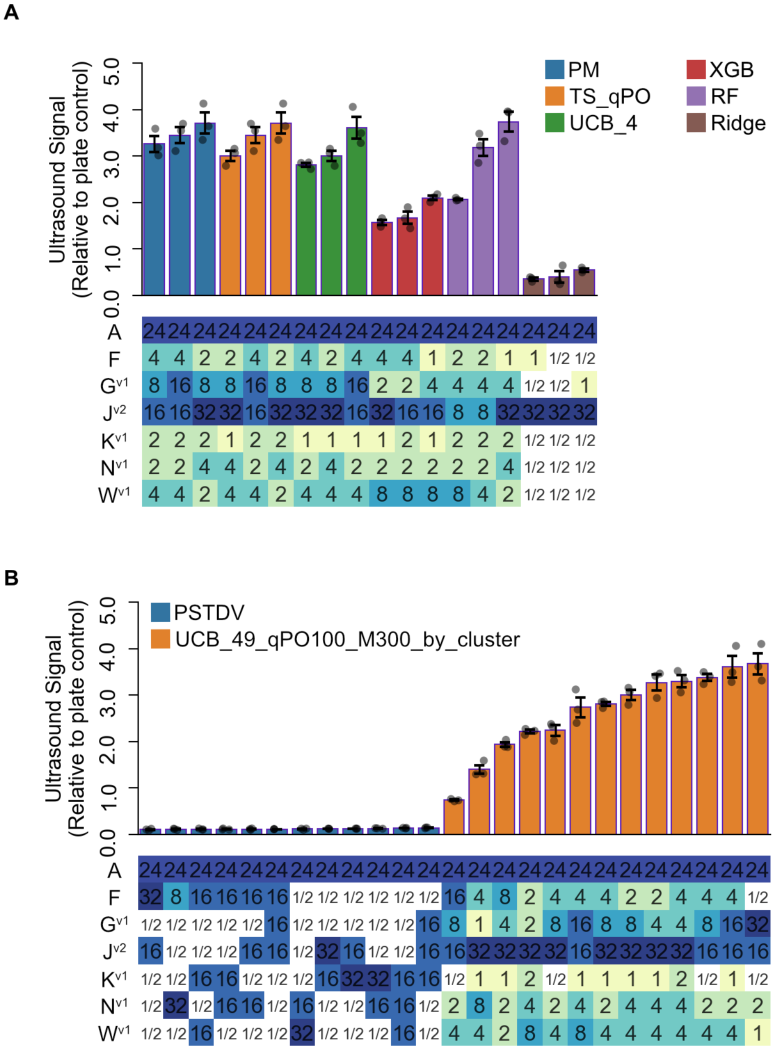



| | | | | | | | | | | | | | | | | | | |
|---|---|---|---|---|---|---|---|---|---|---|---|---|---|---|---|---|---|---|
| A | 24 | 24 | 24 | 24 | 24 | 24 | 24 | 24 | 24 | 24 | 24 | 24 | 24 | 24 | 24 | 24 | 24 | 24 |
| F | 4 | 4 | 2 | 2 | 4 | 2 | 4 | 2 | 4 | 4 | 4 | 1 | 2 | 2 | 1 | 1 | 1/2 | 1/2 |
| $G^{v1}$ | 8 | 16 | 8 | 8 | 16 | 8 | 8 | 8 | 16 | 2 | 2 | 4 | 4 | 4 | 4 | 1/2 | 1/2 | 1 |
| $J^{v2}$ | 16 | 16 | 32 | 32 | 16 | 32 | 32 | 32 | 16 | 32 | 16 | 16 | 8 | 8 | 32 | 32 | 32 | 32 |
| $K^{v1}$ | 2 | 2 | 2 | 1 | 2 | 2 | 1 | 1 | 1 | 1 | 2 | 1 | 2 | 2 | 2 | 1/2 | 1/2 | 1/2 |
| $N^{v1}$ | 2 | 2 | 4 | 4 | 2 | 4 | 2 | 4 | 2 | 2 | 2 | 2 | 2 | 2 | 4 | 1/2 | 1/2 | 1/2 |
| $W^{v1}$ | 4 | 4 | 2 | 4 | 4 | 2 | 4 | 4 | 4 | 8 | 8 | 8 | 8 | 4 | 2 | 1/2 | 1/2 | 1/2 |



| | | | | | | | | | | | | | | | | | | | | | | | | | |
|---|---|---|---|---|---|---|---|---|---|---|---|---|---|---|---|---|---|---|---|---|---|---|---|---|---|
| A | 24 | 24 | 24 | 24 | 24 | 24 | 24 | 24 | 24 | 24 | 24 | 24 | 24 | 24 | 24 | 24 | 24 | 24 | 24 | 24 | 24 | 24 | 24 | 24 | 24 |
| F | 32 | 8 | 16 | 16 | 16 | 16 | 1/2 | 1/2 | 1/2 | 1/2 | 1/2 | 1/2 | 16 | 4 | 8 | 2 | 4 | 4 | 4 | 2 | 2 | 4 | 4 | 4 | 1/2 |
| $G^{v1}$ | 1/2 | 1/2 | 1/2 | 1/2 | 1/2 | 16 | 1/2 | 1/2 | 1/2 | 1/2 | 1/2 | 16 | 8 | 1 | 4 | 2 | 8 | 16 | 8 | 8 | 4 | 4 | 8 | 16 | 32 |
| $J^{v2}$ | 16 | 1/2 | 1/2 | 1/2 | 16 | 16 | 1/2 | 32 | 16 | 1/2 | 1/2 | 16 | 16 | 32 | 32 | 32 | 32 | 16 | 32 | 32 | 32 | 32 | 16 | 16 | 16 |
| $K^{v1}$ | 1/2 | 1/2 | 16 | 16 | 1/2 | 1/2 | 1/2 | 16 | 32 | 32 | 16 | 16 | 1/2 | 1 | 1 | 2 | 1/2 | 1 | 1 | 1 | 1 | 2 | 1/2 | 1 | 1/2 |
| $N^{v1}$ | 1/2 | 32 | 1/2 | 16 | 16 | 1/2 | 16 | 1/2 | 1/2 | 16 | 16 | 1/2 | 2 | 8 | 2 | 4 | 2 | 4 | 2 | 4 | 4 | 4 | 2 | 2 | 2 |
| $W^{v1}$ | 1/2 | 1/2 | 16 | 1/2 | 1/2 | 1/2 | 32 | 1/2 | 1/2 | 1/2 | 16 | 1/2 | 4 | 4 | 2 | 8 | 4 | 8 | 4 | 4 | 4 | 4 | 4 | 4 | 1 |

**Figure S27: Bayesian optimization Round 1 conditions for GvpA = 24 peu.**
**A)** Exploitive and **B)** explorative acquisition functions were used to explore the combinatorial space of stoichiometries. Common conditions are plotted multiple times (once for each model that picked the condition) for ease of interpretation. N=3, error bars depict SEM. **Figure S32** describes how each of these acquisition functions were implemented.

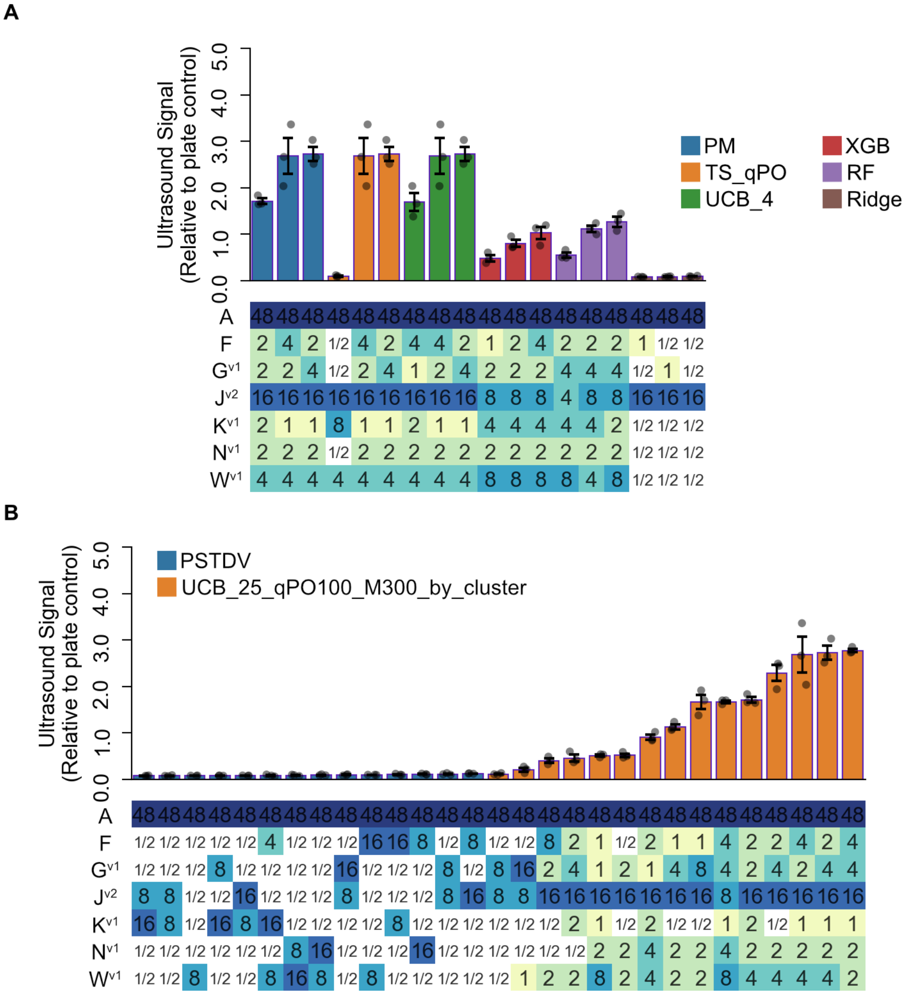


| | | | | | | | | | | | | | | | | | | |
|---|---|---|---|---|---|---|---|---|---|---|---|---|---|---|---|---|---|---|
| A | 48 | 48 | 48 | 48 | 48 | 48 | 48 | 48 | 48 | 48 | 48 | 48 | 48 | 48 | 48 | 48 | 48 | 48 |
| F | 2 | 4 | 2 | 1/2 | 4 | 2 | 4 | 4 | 2 | 1 | 2 | 4 | 2 | 2 | 2 | 1 | 1/2 | 1/2 |
| $G^{v1}$ | 2 | 2 | 4 | 1/2 | 2 | 4 | 1 | 2 | 4 | 2 | 2 | 2 | 4 | 4 | 4 | 1/2 | 1 | 1/2 |
| $J^{v2}$ | 16 | 16 | 16 | 16 | 16 | 16 | 16 | 16 | 16 | 8 | 8 | 8 | 4 | 8 | 8 | 16 | 16 | 16 |
| $K^{v1}$ | 2 | 1 | 1 | 8 | 1 | 1 | 2 | 1 | 1 | 4 | 4 | 4 | 4 | 4 | 2 | 1/2 | 1/2 | 1/2 |
| $N^{v1}$ | 2 | 2 | 2 | 1/2 | 2 | 2 | 2 | 2 | 2 | 2 | 2 | 2 | 2 | 2 | 2 | 1/2 | 1/2 | 1/2 |
| $W^{v1}$ | 4 | 4 | 4 | 4 | 4 | 4 | 4 | 4 | 4 | 8 | 8 | 8 | 8 | 4 | 8 | 1/2 | 1/2 | 1/2 |

| | | | | | | | | | | | | | | | | | | | | | | | | | | | | | |
|---|---|---|---|---|---|---|---|---|---|---|---|---|---|---|---|---|---|---|---|---|---|---|---|---|---|---|---|---|---|
| A | 48 | 48 | 48 | 48 | 48 | 48 | 48 | 48 | 48 | 48 | 48 | 48 | 48 | 48 | 48 | 48 | 48 | 48 | 48 | 48 | 48 | 48 | 48 | 48 | 48 | 48 | 48 | 48 | 48 |
| F | 1/2 | 1/2 | 1/2 | 1/2 | 1/2 | 4 | 1/2 | 1/2 | 1/2 | 16 | 16 | 8 | 1/2 | 8 | 1/2 | 1/2 | 8 | 2 | 1 | 1/2 | 2 | 1 | 1 | 4 | 2 | 2 | 4 | 2 | 4 |
| $G^{v1}$ | 1/2 | 1/2 | 1/2 | 8 | 1/2 | 1/2 | 1/2 | 1/2 | 16 | 1/2 | 1/2 | 1/2 | 8 | 1/2 | 8 | 16 | 2 | 4 | 1 | 2 | 1 | 4 | 8 | 4 | 2 | 4 | 2 | 4 | 4 |
| $J^{v2}$ | 8 | 8 | 1/2 | 1/2 | 16 | 1/2 | 1/2 | 1/2 | 8 | 1/2 | 1/2 | 1/2 | 8 | 16 | 8 | 8 | 16 | 16 | 16 | 16 | 16 | 16 | 16 | 8 | 16 | 16 | 16 | 16 | 16 |
| $K^{v1}$ | 16 | 8 | 1/2 | 16 | 8 | 16 | 1/2 | 1/2 | 1/2 | 1/2 | 8 | 1/2 | 1/2 | 1/2 | 1/2 | 1/2 | 1/2 | 2 | 1 | 1/2 | 2 | 1/2 | 1/2 | 1 | 2 | 1/2 | 1 | 1 | 1 |
| $N^{v1}$ | 1/2 | 1/2 | 1/2 | 1/2 | 1/2 | 1/2 | 8 | 16 | 1/2 | 1/2 | 1/2 | 16 | 1/2 | 1/2 | 1/2 | 1/2 | 1/2 | 1/2 | 2 | 2 | 4 | 2 | 2 | 4 | 2 | 2 | 2 | 2 | 2 |
| $W^{v1}$ | 1/2 | 1/2 | 8 | 1/2 | 1/2 | 8 | 16 | 8 | 1/2 | 8 | 1/2 | 1/2 | 1/2 | 1/2 | 1/2 | 1 | 2 | 2 | 8 | 2 | 4 | 2 | 2 | 8 | 4 | 4 | 4 | 4 | 2 |

**Figure S28: Bayesian optimization Round 1 conditions for GvpA = 48 peu.**
**A)** Exploitive and **B)** explorative acquisition functions were used to explore the combinatorial space of stoichiometries. Common conditions are plotted multiple times (once for each model that picked the condition) for ease of interpretation. N=3, error bars depict SEM. **Figure S32** describes how each of these acquisition functions were implemented.

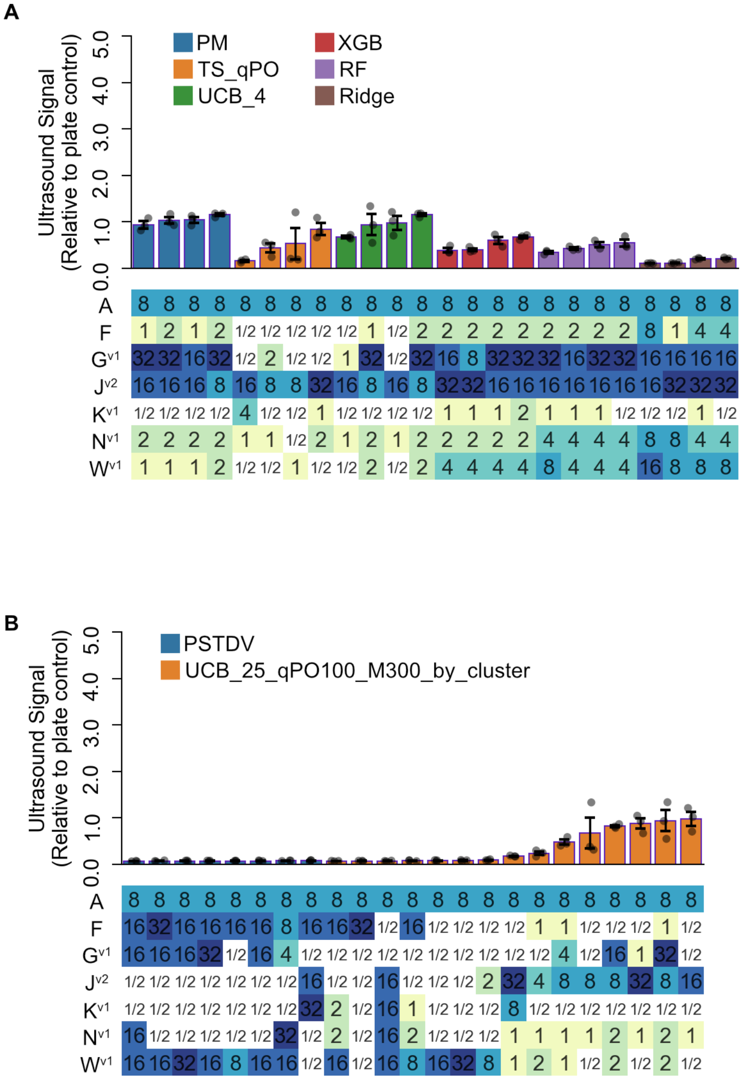



| | | | | | | | | | | | | | | | | | | | | | | | | |
|---|---|---|---|---|---|---|---|---|---|---|---|---|---|---|---|---|---|---|---|---|---|---|---|---|
| A | 8 | 8 | 8 | 8 | 8 | 8 | 8 | 8 | 8 | 8 | 8 | 8 | 8 | 8 | 8 | 8 | 8 | 8 | 8 | 8 | 8 | 8 | 8 | 8 |
| F | 1 | 2 | 1 | 2 | 1/2 | 1/2 | 1/2 | 1/2 | 1/2 | 1 | 1/2 | 2 | 2 | 2 | 2 | 2 | 2 | 2 | 2 | 2 | 8 | 1 | 4 | 4 |
| $G^{v1}$ | 32 | 32 | 16 | 32 | 1/2 | 2 | 1/2 | 1/2 | 1 | 32 | 1/2 | 32 | 16 | 8 | 32 | 32 | 32 | 16 | 32 | 32 | 16 | 16 | 16 | 16 |
| $J^{v2}$ | 16 | 16 | 16 | 8 | 16 | 8 | 8 | 32 | 16 | 8 | 16 | 8 | 32 | 32 | 16 | 16 | 16 | 16 | 16 | 16 | 16 | 32 | 32 | 32 |
| $K^{v1}$ | 1/2 | 1/2 | 1/2 | 1/2 | 4 | 1/2 | 1/2 | 1 | 1/2 | 1/2 | 1/2 | 1/2 | 1 | 1 | 1 | 2 | 1 | 1 | 1 | 1/2 | 1/2 | 1/2 | 1 | 1/2 |
| $N^{v1}$ | 2 | 2 | 2 | 2 | 1 | 1 | 1/2 | 2 | 1 | 2 | 1 | 2 | 2 | 2 | 2 | 2 | 4 | 4 | 4 | 4 | 8 | 8 | 4 | 4 |
| $W^{v1}$ | 1 | 1 | 1 | 2 | 1/2 | 1/2 | 1 | 1/2 | 1/2 | 2 | 1/2 | 2 | 4 | 4 | 4 | 4 | 8 | 4 | 4 | 4 | 16 | 8 | 8 | 8 |



| | | | | | | | | | | | | | | | | | | | | | | | |
|---|---|---|---|---|---|---|---|---|---|---|---|---|---|---|---|---|---|---|---|---|---|---|---|
| A | 8 | 8 | 8 | 8 | 8 | 8 | 8 | 8 | 8 | 8 | 8 | 8 | 8 | 8 | 8 | 8 | 8 | 8 | 8 | 8 | 8 | 8 | 8 |
| F | 16 | 32 | 16 | 16 | 16 | 16 | 8 | 16 | 16 | 32 | 1/2 | 16 | 1/2 | 1/2 | 1/2 | 1/2 | 1 | 1 | 1/2 | 1/2 | 1/2 | 1 | 1/2 |
| $G^{v1}$ | 16 | 16 | 16 | 32 | 1/2 | 16 | 4 | 1/2 | 1/2 | 1/2 | 1/2 | 1/2 | 1/2 | 1/2 | 1/2 | 1/2 | 1/2 | 4 | 1/2 | 16 | 1 | 32 | 1/2 |
| $J^{v2}$ | 1/2 | 1/2 | 1/2 | 1/2 | 1/2 | 1/2 | 1/2 | 16 | 1/2 | 1/2 | 16 | 1/2 | 1/2 | 1/2 | 2 | 32 | 4 | 8 | 8 | 8 | 32 | 8 | 16 |
| $K^{v1}$ | 1/2 | 1/2 | 1/2 | 1/2 | 1/2 | 1/2 | 1/2 | 32 | 2 | 1/2 | 16 | 1 | 1/2 | 1/2 | 1/2 | 8 | 1/2 | 1/2 | 1/2 | 1/2 | 1/2 | 1/2 | 1/2 |
| $N^{v1}$ | 16 | 1/2 | 1/2 | 1/2 | 1/2 | 1/2 | 32 | 1/2 | 2 | 1/2 | 16 | 2 | 1/2 | 1/2 | 1/2 | 1 | 1 | 1 | 1 | 2 | 1 | 2 | 1 |
| $W^{v1}$ | 16 | 16 | 32 | 16 | 8 | 16 | 16 | 1/2 | 16 | 1/2 | 16 | 8 | 16 | 32 | 8 | 1 | 2 | 1 | 1/2 | 2 | 1/2 | 2 | 1/2 |

**Figure S29: Bayesian optimization Round 2 conditions for GvpA = 8 peu.**
**A)** Exploitive and **B)** explorative acquisition functions were used to explore the combinatorial space of stoichiometries. Common conditions are plotted multiple times (once for each model that picked the condition) for ease of interpretation. N=3, error bars depict SEM. **Figure S32** describes how each of these acquisition functions were implemented.

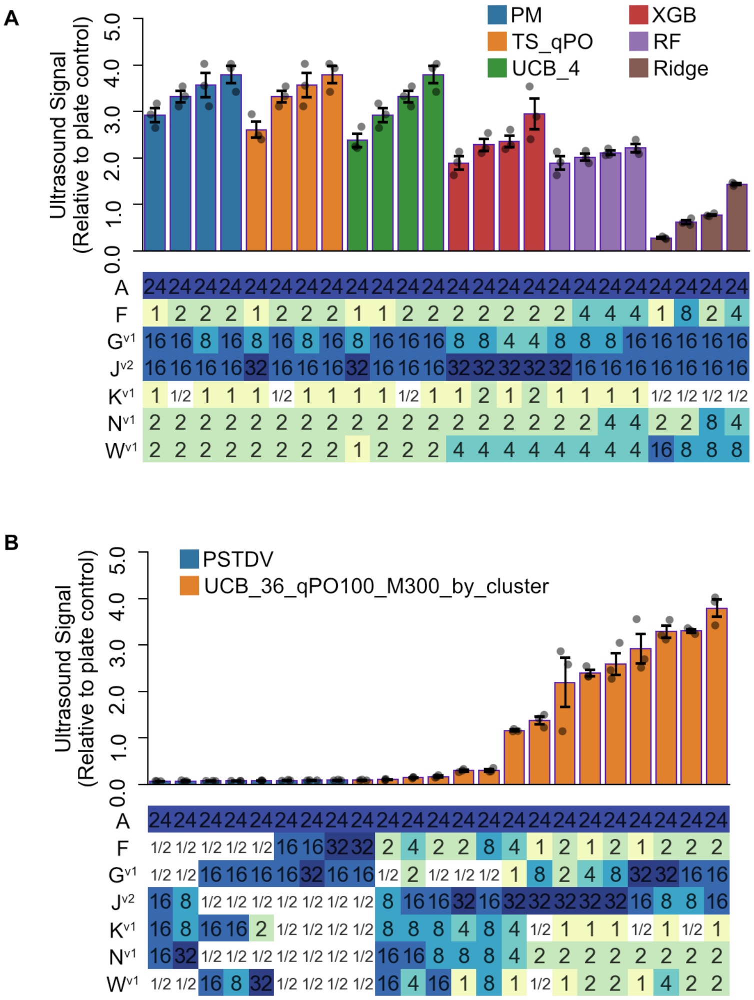



| | | | | | | | | | | | | | | | | | | | | | | | | |
|---|---|---|---|---|---|---|---|---|---|---|---|---|---|---|---|---|---|---|---|---|---|---|---|---|
| A | 24 | 24 | 24 | 24 | 24 | 24 | 24 | 24 | 24 | 24 | 24 | 24 | 24 | 24 | 24 | 24 | 24 | 24 | 24 | 24 | 24 | 24 | 24 | 24 |
| F | 1 | 2 | 2 | 2 | 1 | 2 | 2 | 2 | 1 | 1 | 2 | 2 | 2 | 2 | 2 | 2 | 2 | 4 | 4 | 4 | 1 | 8 | 2 | 4 |
| $G^{v1}$ | 16 | 16 | 8 | 16 | 8 | 16 | 8 | 16 | 8 | 16 | 16 | 16 | 8 | 8 | 4 | 4 | 8 | 8 | 8 | 16 | 16 | 16 | 16 | 16 |
| $J^{v2}$ | 16 | 16 | 16 | 16 | 32 | 16 | 16 | 16 | 32 | 16 | 16 | 16 | 32 | 32 | 32 | 32 | 32 | 16 | 16 | 16 | 16 | 16 | 16 | 16 |
| $K^{v1}$ | 1 | 1/2 | 1 | 1 | 1 | 1/2 | 1 | 1 | 1 | 1 | 1/2 | 1 | 1 | 2 | 1 | 2 | 1 | 1 | 1 | 1 | 1/2 | 1/2 | 1/2 | 1/2 |
| $N^{v1}$ | 2 | 2 | 2 | 2 | 2 | 2 | 2 | 2 | 2 | 2 | 2 | 2 | 2 | 2 | 2 | 2 | 2 | 2 | 4 | 4 | 2 | 2 | 8 | 4 |
| $W^{v1}$ | 2 | 2 | 2 | 2 | 2 | 2 | 2 | 2 | 1 | 2 | 2 | 2 | 4 | 4 | 4 | 4 | 4 | 4 | 4 | 4 | 16 | 8 | 8 | 8 |



| | | | | | | | | | | | | | | | | | | | | | | | |
|---|---|---|---|---|---|---|---|---|---|---|---|---|---|---|---|---|---|---|---|---|---|---|---|
| A | 24 | 24 | 24 | 24 | 24 | 24 | 24 | 24 | 24 | 24 | 24 | 24 | 24 | 24 | 24 | 24 | 24 | 24 | 24 | 24 | 24 | 24 | 24 |
| F | 1/2 | 1/2 | 1/2 | 1/2 | 1/2 | 16 | 16 | 32 | 32 | 2 | 4 | 2 | 2 | 8 | 4 | 1 | 2 | 1 | 2 | 1 | 2 | 2 | 2 |
| $G^{v1}$ | 1/2 | 1/2 | 16 | 16 | 16 | 16 | 32 | 16 | 16 | 1/2 | 2 | 1/2 | 1/2 | 1/2 | 1 | 8 | 2 | 4 | 8 | 32 | 32 | 16 | 16 |
| $J^{v2}$ | 16 | 8 | 1/2 | 1/2 | 1/2 | 1/2 | 1/2 | 1/2 | 1/2 | 8 | 16 | 16 | 32 | 16 | 32 | 32 | 32 | 32 | 32 | 16 | 8 | 8 | 16 |
| $K^{v1}$ | 16 | 8 | 16 | 16 | 2 | 1/2 | 1/2 | 1/2 | 1/2 | 8 | 8 | 8 | 4 | 8 | 4 | 1/2 | 1 | 1 | 1 | 1/2 | 1 | 1/2 | 1 |
| $N^{v1}$ | 16 | 32 | 1/2 | 1/2 | 1/2 | 1/2 | 1/2 | 1/2 | 1/2 | 16 | 16 | 8 | 8 | 8 | 4 | 2 | 2 | 2 | 2 | 2 | 2 | 2 | 2 |
| $W^{v1}$ | 1/2 | 1/2 | 16 | 8 | 32 | 1/2 | 1/2 | 1/2 | 1/2 | 16 | 4 | 16 | 1 | 8 | 1 | 1/2 | 1 | 2 | 2 | 1 | 4 | 2 | 2 |

**Figure S30: Bayesian optimization Round 2 conditions for GvpA = 24 peu.**
**A)** Exploitive and **B)** explorative acquisition functions were used to explore the combinatorial space of stoichiometries. Common conditions are plotted multiple times (once for each model that picked the condition) for ease of interpretation. N=3, error bars depict SEM. **Figure S32** describes how each of these acquisition functions were implemented.

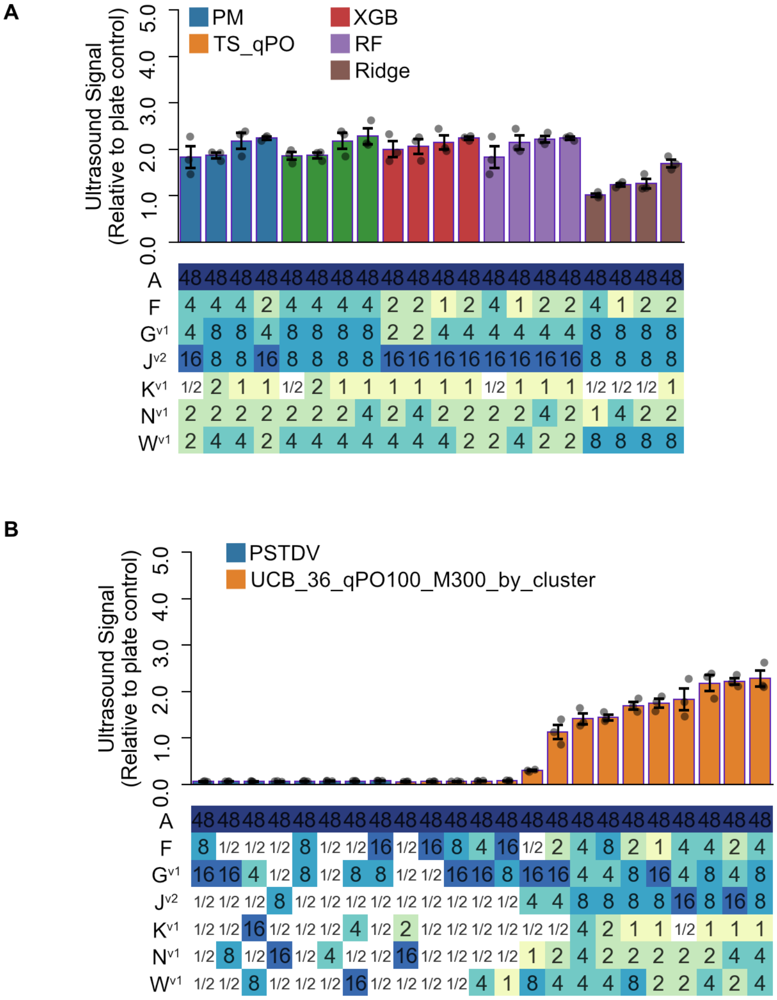


**Figure S31: Bayesian optimization Round 2 conditions for GvpA = 48 peu.**
**A)** Exploitive and **B)** explorative acquisition functions were used to explore the combinatorial space of stoichiometries. Common conditions are plotted multiple times (once for each model that picked the condition) for ease of interpretation. N=3, error bars depict SEM. **Figure S32** describes how each of these acquisition functions were implemented.

| Round | GvpA | Reason | Method | n | Description |
|---|---|---|---|---|---|
| BO Round 1 | 8 | exploit | PM | 3 | Top predicted conditions from remaining untested combinations as evaluated by the GP Posterior Mean |
| | | exploit | UCB_4 | 3 | Top predicted conditions from remaining untested combinations as evaluated by UCB acquisition function with B=4 |
| | | exploit | Ridge | 3 | Top predicted conditions from remaining untested combinations as evaluated by trained Ridge regression model |
| | | exploit | XGB | 3 | Top predicted conditions from remaining untested combinations as evaluated by trained XGBoost model |
| | | exploit | RF | 3 | Top predicted conditions from remaining untested combinations as evaluated by trained XGBRFRegressor model. |
| | | exploit | TS_qPO | 3 | Top predicted conditions from remaining untested combinations as evaluated by qPO frequency calculated for 10000 TS samples. |
| | | explore | PSTDV | 14 | 95th percentile of untested conditions based on PSTDV were k-means clustered into 14 clusters. For each cluster, the condition with the highest PSTDV was taken |
| | | explore | UCB_25_qPO100_M300_by_cluster | 15 | The 99th percentile of untested conditions based on UCB_25 statistic were k-means clustered into 14 clusters. For each cluster, the top 100 conditions as ranked by the UCB acquisition function with B=25 were selected. qPO was conducted on each of the conditions with 300 samplings. The condition with the highest qPO frequency in each cluster was selected. The single top UCB_25 condition before clustering was also taken. |
| | 24 | exploit | PM | 3 | Top predicted conditions from remaining untested combinations as evaluated by the GP Posterior Mean |
| | | exploit | UCB_4 | 3 | Top predicted conditions from remaining untested combinations as evaluated by UCB acquisition function with B=4 |
| | | exploit | Ridge | 3 | Top predicted conditions from remaining untested combinations as evaluated by trained Ridge regression model |
| | | exploit | XGB | 3 | Top predicted conditions from remaining untested combinations as evaluated by trained XGBoost model |
| | | exploit | RF | 3 | Top predicted conditions from remaining untested combinations as evaluated by trained XGBRFRegressor model. |
| | | exploit | TS_qPO | 3 | Top predicted conditions from remaining untested combinations as evaluated by qPO frequency calculated for 10000 TS samples. |
| | | explore | PSTDV | 12 | 95th percentile of untested conditions based on PSTDV were k-means clustered into 12 clusters. For each cluster, the condition with the highest PSTDV was taken |
| | | explore | UCB_49_qPO100_M300_by_cluster | 13 | The 99th percentile of untested conditions based on UCB_49 statistic were k-means clustered into 12 clusters. For each cluster, the top 100 conditions as ranked by the UCB acquisition function with B=49 were selected. qPO was conducted on each of the conditions with 300 samplings. The condition with the highest qPO frequency in each cluster was selected. The single top UCB_49 condition before clustering was also taken. |
| | 48 | exploit | PM | 3 | Top predicted conditions from remaining untested combinations as evaluated by the GP Posterior Mean |
| | | exploit | UCB_4 | 3 | Top predicted conditions from remaining untested combinations as evaluated by UCB acquisition function with B=4 |
| | | exploit | Ridge | 3 | Top predicted conditions from remaining untested combinations as evaluated by trained Ridge regression model |
| | | exploit | XGB | 3 | Top predicted conditions from remaining untested combinations as evaluated by trained XGBoost model |
| | | exploit | RF | 3 | Top predicted conditions from remaining untested combinations as evaluated by trained XGBRFRegressor model. |
| | | exploit | TS_qPO | 3 | Top predicted conditions from remaining untested combinations as evaluated by qPO frequency calculated for 10000 TS samples. |
| | | explore | PSTDV | 14 | 95th percentile of untested conditions based on PSTDV were k-means clustered into 14 clusters. For each cluster, the condition with the highest PSTDV was taken |
| | | explore | UCB_25_qPO100_M300_by_cluster | 15 | The 99th percentile of untested conditions based on UCB_25 statistic were k-means clustered into 14 clusters. For each cluster, the top 100 conditions as ranked by the UCB acquisition function with B=25 were selected. qPO was conducted on each of the conditions with 300 samplings. The condition with the highest qPO frequency in each cluster was selected. The single top UCB_25 condition before clustering was also taken. |
| BO Round 2 | 8 | exploit | PM | 4 | Top predicted conditions from remaining untested combinations as evaluated by the GP Posterior Mean |
| | | exploit | UCB_4 | 4 | Top predicted conditions from remaining untested combinations as evaluated by UCB acquisition function with B=4 |
| | | exploit | Ridge | 4 | Top predicted conditions from remaining untested combinations as evaluated by trained Ridge regression model |
| | | exploit | XGB | 4 | Top predicted conditions from remaining untested combinations as evaluated by trained XGBoost model |
| | | exploit | RF | 4 | Top predicted conditions from remaining untested combinations as evaluated by trained XGBRFRegressor model. |
| | | exploit | TS_qPO | 4 | Top predicted conditions from remaining untested combinations as evaluated by qPO frequency calculated for 10000 TS samples. |
| | | explore | PSTDV | 8 | 95th percentile of untested conditions based on PSTDV were k-means clustered into 8 clusters. For each cluster, the condition with the highest PSTDV was taken |
| | | explore | UCB_25_qPO100_M300_by_cluster | 15 | The 99th percentile of untested conditions based on UCB_25 statistic were k-means clustered into 14 clusters. For each cluster, the top 100 conditions as ranked by the UCB acquisition function with B=25 were selected. qPO was conducted on each of the conditions with 300 samplings. The condition with the highest qPO frequency in each cluster was selected. The single top UCB_25 condition before clustering was also taken. |
| | 24 | exploit | PM | 4 | Top predicted conditions from remaining untested combinations as evaluated by the GP Posterior Mean |
| | | exploit | UCB_4 | 4 | Top predicted conditions from remaining untested combinations as evaluated by UCB acquisition function with B=4 |
| | | exploit | Ridge | 4 | Top predicted conditions from remaining untested combinations as evaluated by trained Ridge regression model |
| | | exploit | XGB | 4 | Top predicted conditions from remaining untested combinations as evaluated by trained XGBoost model |
| | | exploit | RF | 4 | Top predicted conditions from remaining untested combinations as evaluated by trained XGBRFRegressor model. |
| | | exploit | TS_qPO | 4 | Top predicted conditions from remaining untested combinations as evaluated by qPO frequency calculated for 10000 TS samples. |
| | | explore | PSTDV | 8 | 95th percentile of untested conditions based on PSTDV were k-means clustered into 8 clusters. For each cluster, the condition with the highest PSTDV was taken |
| | | explore | UCB_36_qPO100_M300_by_cluster | 15 | The 99th percentile of untested conditions based on UCB_36 statistic were k-means clustered into 14 clusters. For each cluster, the top 100 conditions as ranked by the UCB acquisition function with B=36 were selected. qPO was conducted on each of the conditions with 300 samplings. The condition with the highest qPO frequency in each cluster was selected. The single top UCB_36 condition before clustering was also taken. |
| | 48 | exploit | PM | 4 | Top predicted conditions from remaining untested combinations as evaluated by the GP Posterior Mean |
| | | exploit | UCB_4 | 4 | Top predicted conditions from remaining untested combinations as evaluated by UCB acquisition function with B=4 |
| | | exploit | Ridge | 4 | Top predicted conditions from remaining untested combinations as evaluated by trained Ridge regression model |
| | | exploit | XGB | 4 | Top predicted conditions from remaining untested combinations as evaluated by trained XGBoost model |
| | | exploit | RF | 4 | Top predicted conditions from remaining untested combinations as evaluated by trained XGBRFRegressor model. |
| | | explore | PSTDV | 8 | 95th percentile of untested conditions based on PSTDV were k-means clustered into 8 clusters. For each cluster, the condition with the highest PSTDV was taken |
| | | explore | UCB_36_qPO100_M300_by_cluster | 15 | The 99th percentile of untested conditions based on UCB_36 statistic were k-means clustered into 14 clusters. For each cluster, the top 100 conditions as ranked by the UCB acquisition function with B=36 were selected. qPO was conducted on each of the conditions with 300 samplings. The condition with the highest qPO frequency in each cluster was selected. The single top UCB_36 condition before clustering was also taken. |

**Figure S32:** Description of acquisition functions used for Bayesian optimization.

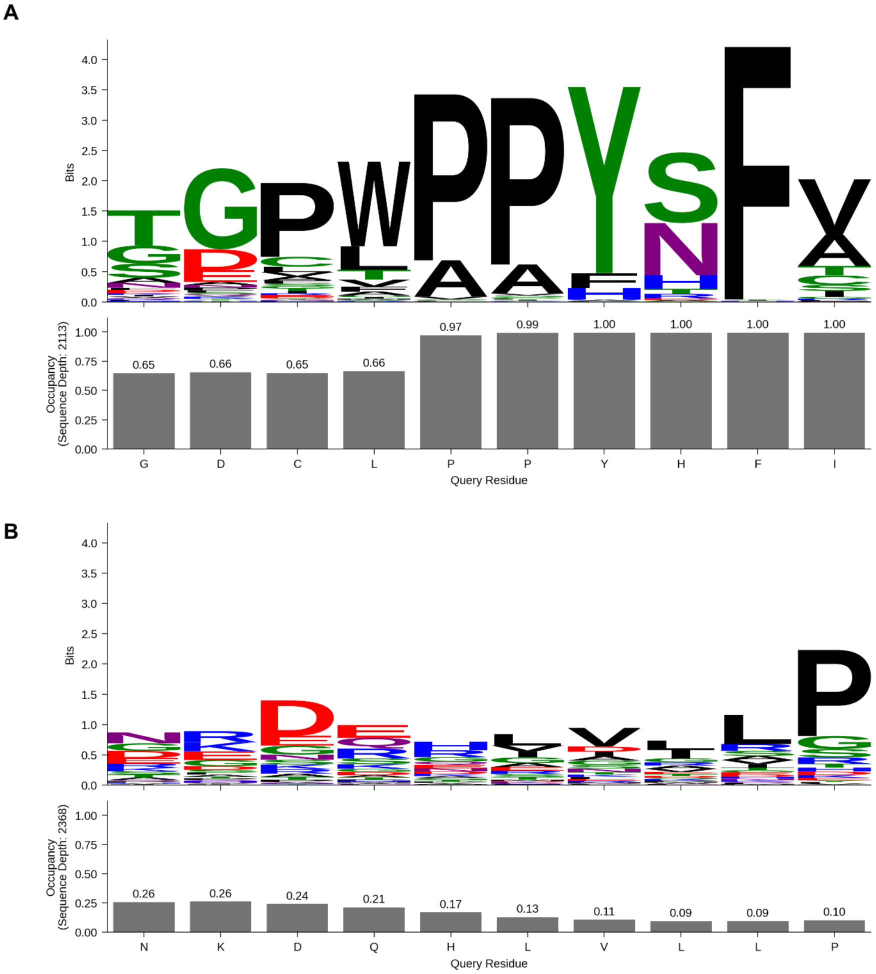


**Figure S33: Web logos and occupancy charts for final 10 amino acids in GvpW and GvpG.**
**A**) GvpW’s final 10 amino acids demonstrate a high level of conservation and are often occupied across homologs. **B**) GvpG has far less occupancy requirements for its final 10 amino acids. This allowed us to infer that peptide scarring on the C-terminus of GvpW may alter its performance.

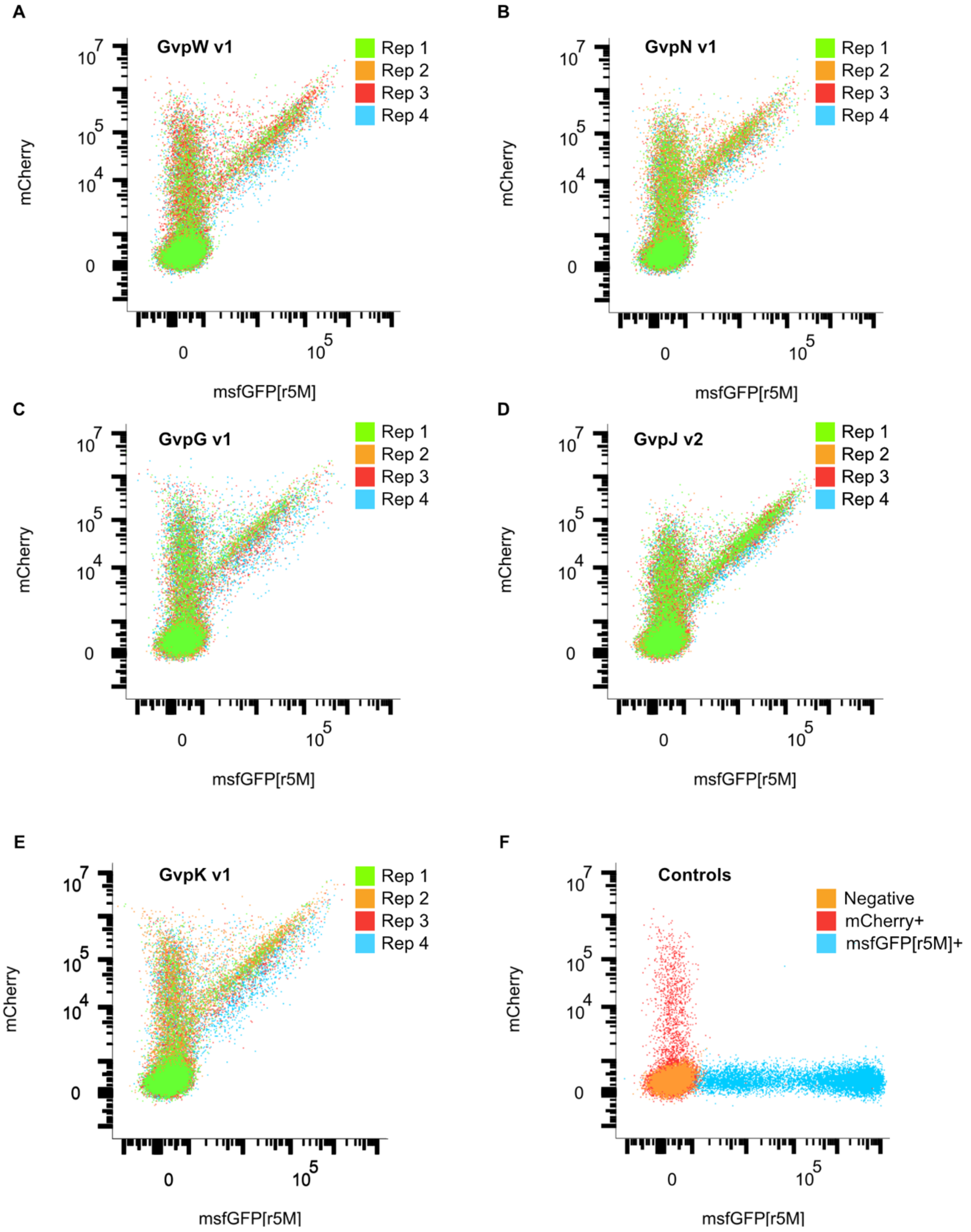


**Figure S34: Flow cytometry gating strategy for Gvp mutants.**

**A-E**) Replicates for methionine-less Gvp mutants showed increased expression of GFP. The mCherry+ gate was selected by observation of puc19 controls. Data depicted is for four replicates and is compensated for fluorescent spillover. Two positive populations are visible, one positive for both channels and a second positive solely for mCherry. The difference in these populations may be due to cellular burden. The methionine-less GFP may be more sensitive to inactivation by reactive oxygen species caused by burden responses. Furthermore, mCherry is driven under an IRES element, which may be preferred over cap-dependent ORFs in cells experiencing higher levels of stress.[1] **F**) Flow cytometry single-color controls were used for compensation. Puc19 transfection controls were used to set gates. Minimal cell carryover between wells was observed.


1. Komar, A. A. & Hatzoglou, M. Cellular IRES-mediated translation: The war of ITAFs in pathophysiological states. *Cell Cycle* **10**, 229–240 (2011).

### Extended Methods S1

Homologs, referred to also as hits, were deduplicated across search methods. Hits for A,F,G,J,K,W,N were cross referenced to determine if they were from the same line item of the OMG database, representative of a genomic scaffold. Scaffolds from the OMG database that contained hits for either i) A and G, or ii) A and F, or iii) A and W were carried forward.

Due to homology among component Gvps, some hits were identified by homolog searches conducted for multiple Gvp seeds. These multimapping hits were rescored using HMM profiles prepared for each Gvp based on a small set of annotated and well-studied gas vesicle protein sequences from cyanobacteria and archaea. We refer to these bitscores for future filtering.

Once scaffolds were downselected, individual hits were classified as a particular Gvp as follows. Scaffolds considered for further curation were required to have a GvpG homolog. GvpG homologs were found to have minimal examples of multimapping and are required for GV assembly. If multiple GvpG hits were identified for a single contig, the one with the highest bitscore obtained by scoring on the GvpG HMM profile was assigned as GvpG. Once GvpG was defined, we stipulated all additional hits to be classified had to be within 30 Kilobases or 50 coding sequence (CDS) positions from the GvpG and the hits had to belong to a scaffold with at least 5 other Gvps required for assembly.

For each scaffold, homologs were then classified iteratively. A homolog was first assigned to GvpG, then GvpN, GvpW, GvpF, GvpK, GvpJ, and GvpA. The order in which we approached classification reflects increasing multimapping frequency as identified through the analysis. If multiple hits could be assigned to a particular Gvp, the hit with a higher bitscore for the Gvp was chosen if this bitscore was at least 20% greater than the bitscore for the second highest scoring homolog. In cases where bitscores were too similar and this condition was not satisfied, the top quartile of hits by bitscore were considered and the hit with the most similar amino acid length to the wild type Gvp seed was selected. Once a hit was classified, it was removed from contention. In this manner, multimapping hits were classified as belonging to a single Gvp.

Following this exercise, we further stipulated that classified hits had to generally have an amino acid length under 2000, had to contain at least 5% sequence identity to the seed it was assigned to, and have a bitscore of at least 10 when scored on an HMM profile created for the seed it was assigned to. Scaffolds carried forward were required to have classifications for at least 6 of the 7 gvps required for assembly (A, F, G, J, K, N, W).

Homologs for each Gvp were then clustered using mmseqs2 at 99% minimum sequence identity and cov_mode=0 to cluster near duplicate sequences. Cluster centroids were then carried forward. Centroids from singleton clusters were not considered, except for GvpN where all centroids were carried forward.

Homologs for each Gvp were then aligned to the seed sequence using mafft with the following flags --6merpair --keeplength --addfragments. hhfilter was then applied on these MSAs with qid of 10 while varying cov values to reduce gaps. Final MSAs were used to construct HMM profiles upon which the original seed sequence was scored. Neff, shannon entropy, and occupancy scores were calculated for each of these MSAs. Neff scores were calculated using Neffy. Shannon entropy scores and occupancy scores were calculated for each column position using prody and then averaged across columns.

A final MSA was selected for each Gvp from these MSAs. For each Gvp, sequential filters were used to select the top MSA. Briefly, the top 1% of MSAs by Neff value were first selected. The top

1% of those by average occupancy score were then selected. The top 1% of those by shannon entropy score were then selected. Finally, the MSA generated with the highest cov value through hhfilter was selected to break any ties. These MSAs are provided in the MuteMe Github repository.

#### Extended Methods S2

For each Gvp and each search method, the bottom 2% of homologs based on bitscore were removed. This cutoff was chosen through visual inspection of bitscore distributions. Repeated hits due to use of multiple search methods were then deduplicated. Remaining hits were required to have an amino acid length ranging between 30% and 250% of that of the corresponding seed sequence. In addition, any hits with annotations including the keywords "partial" or "fragment" were removed. Multimapping hits were then rescored as described for the OMG MSAs. Multimapping hits were assigned to the Gvp seed for which it had the highest bitscore and thus deduplicated. The homologs were then decorated with taxonomic information where available.

Using size filters, mmseqs2, and mafft, combinatorial sets of MSAs were created for each Gvp through filtering homologs based on annotation quality (i.e. homologs described as gas vesicles, homologs belonging to bacteria and archaea domains, or no filter), variation of tolerance between amino acid length and seed length, and minimum sequence identity used for clustering. On the created MSAs, an additional round of -cov parameters were tested to remove gaps. All MSAs were scored using metrics as described for the OMG MSAs. MSAs were used to create hmmprofiles to rescore seeds, requiring a bitscore of at least 100 to be considered. In addition, an average shannon entropy of at least 1.5 was required, an average occupany of at least 0.5 was required, taxonomic information for bacteria or archaea were at least required, and a Neff of at least 10x the amino acid length of the seed was required. Final MSAs were chosen based on visual inspection in Geneious Prime. These MSAs are provided in the MuteMe Github repository.
